# Devo: A spatiotemporal world model of cell state across development and disease

**DOI:** 10.64898/2026.12.13.773672

**Authors:** Siyu He, Yan Cui, Alia Alameri, Haotian Ye, Owen Queen, Pan Lu, Yasa Baig, Xiaoguang Zhu, Wenfei Sun, Zhi Huang, Eric Sun, Kam W. Leong, Xiaojie Qiu, Jingtian Zhou, Stephen R. Quake, James Zou

## Abstract

Cellular states change over time through the interplay of intracellular regulation, cell-cell interactions, and environmental cues. Predicting these changes requires models capable of simulating cellular trajectories over extended time horizons while accounting for changes in both cellular state and external conditions. Here we introduce Devo, a generative conditional flow-matching model that learns conditional transitions between cell states from cross-sectional single-cell measurements and composes them into long-horizon predictions. Trained on 1.76 million cells spanning zebrafish, mouse, and human embryogenesis, Devo outperforms linear extrapolation and existing single-cell models in predicting developmental changes in gene expression. Devo further retains most of its single-step predictive accuracy across up to 18 successive developmental transitions, whereas competing methods progressively lose accuracy as the transitions accumulate. Across diverse biological systems, we demonstrate that Devo predicts tissue defects following genetic knockout, captures nonlinear responses to previously untested morphogen combinations, and recovers delayed cortical differentiation in mice from autism-associated perturbations measured in human organoids. Incorporating spatial context further enables prediction of regional differences in brain aging in mice and transcriptional changes accompanying lung cancer progression. Together, these results establish a unified framework that extends single-cell modeling from predicting the molecular consequences of perturbations to forecasting the biological trajectories they produce.

## Introduction

Cellular identity evolves over time through the interplay of intracellular regulation, extracellular signaling, and tissue organization^1^. Elucidating the principles governing these dynamics is fundamental to understanding development, physiology, and aging, as well as to designing interventions in disease^2^. However, the diversity of influences on cellular state, together with their timing, magnitude, and interactions, gives rise to a space of biological conditions too vast to explore experimentally. Computational models offer a means of exploring this space by predicting the cellular effects of untested interventions and their combinations. Since these perturbations can alter the trajectory of a cell and thereby the state in which the cell meets later signals, models must simulate cellular trajectories in addition to predicting individual perturbation responses.

World models offer a framework for such prediction^3,4^. A world model learns a representation of the state of a system and how that state evolves under specified actions, enabling the simulation of its dynamics through successive predictions^5,6^. In the context of virtual cells and embryos^2,5,6^, the objective is to learn representations of cellular state that are not merely descriptive but predictive of their subsequent evolution. Existing single-cell models each address part of this aim. Single-cell foundation models learn cellular representations from large-scale transcriptomic atlases^7–12^, while perturbation models predict transcriptional responses to genetic or chemical interventions^13–22^. Complementary approaches have explored the generation of cellular states from descriptions of cellular identity^23–25^, the incorporation of spatial context into cellular representations and perturbation predictions^26–29^, and the reconstruction of cellular trajectories from time-resolved measurements^30–34^. Although recent efforts have begun to integrate temporal dynamics with perturbation prediction^17,18,35–37^, to our knowledge, no single framework integrates cellular state, time, perturbation, and tissue context to enable the iterative simulation of cellular trajectories.

Learning such dynamics presents two fundamental challenges. First, the destructive nature of transcriptomic measurements precludes direct observation of individual cellular trajectories, requiring transitions between cellular states to be inferred from snapshots of distinct populations^38^. Second, accurate prediction of individual transitions does not guarantee accurate simulation over extended periods. Errors in each prediction alter the cellular states upon which subsequent predictions are conditioned, potentially leading to trajectories that diverge substantially from those observed in biological systems. Learning cellular dynamics therefore requires not only inferring transitions between observed states but also ensuring that these transitions remain predictive under repeated composition.

Recent advances in single-cell profiling provide an unprecedented opportunity to address these challenges. Large-scale perturbation atlases such as genome-scale Perturb-seq^39^ and Tahoe-100M^40^ characterize cellular response to thousands of genetic and chemical interventions, while developmental atlases capture the emergence and diversification of cellular states across densely sampled stages of vertebrate embryogenesis^41–46^, which has been proposed as a promising basis for predicting cellular responses to interventions^5,36,47^. Organoid and disease datasets^48–53^ and spatially resolved atlases of tissue aging and tumor progression^54,55^ further allow learned transitions to be tested under perturbation, in diseases, and within tissue context.

Here we introduce Devo, a spatiotemporal world model that factorizes long-horizon predictions of cellular dynamics into composable conditional state transitions. Combining optimal transport with conditional flow matching, Devo learns these transitions from cross-sectional transcriptomic measurements, conditioning each prediction on the current cellular state, elapsed time, perturbation, and, where available, spatial neighborhood. A trajectory of any length is then produced by applying the same learned transition repeatedly, with each step conditioned on the state predicted at the previous step. On vertebrate embryogenesis, this composition retains most of the single-step accuracy across up to 18 successive transitions, recapitulates non-monotonic gene expression programs and lineage transitions, and can be directed toward developmental lineages withheld from training. Applying the same framework to five additional biological systems, Devo predicts the tissue defects that zebrafish gene knockouts produce at developmental stages held out from training, the response of iPSC-derived induced neurons to morphogen combinations that were never applied together, and the delayed cortical differentiation that an autism condition, learned in human cerebral organoids, produces in the mouse cortex. With the tissue neighborhood as an additional condition, Devo further predicts region-dependent aging of the mouse brain and the progression of lung precursor lesions in held-out patients.

## Results

### Devo defines a cellular world model of cell-state transitions

Devo predicts how the expression profile of a cell changes over a time interval under a specified condition. Given the transcriptome of a source cell *x*_*i*_, its biological context 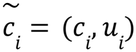, and a target context 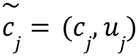, Devo samples from the conditional distribution of target states 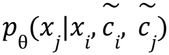 (**Figure 1A; Methods**). The condition *c* encodes species, developmental stage, growth-factor or cell type label, genetic perturbation, and disease state. The continuous condition *u* is a developmental coordinate, where conserved morphological milestones, such as the onset of gastrulation and the formation of limb buds, receive the same value in every species. Thus, mouse embryonic days, zebrafish hours post-fertilization, and human Carnegie stages lie on one axis, and organoid culture days are placed on the same scale (**Methods**).

**Figure 1.**
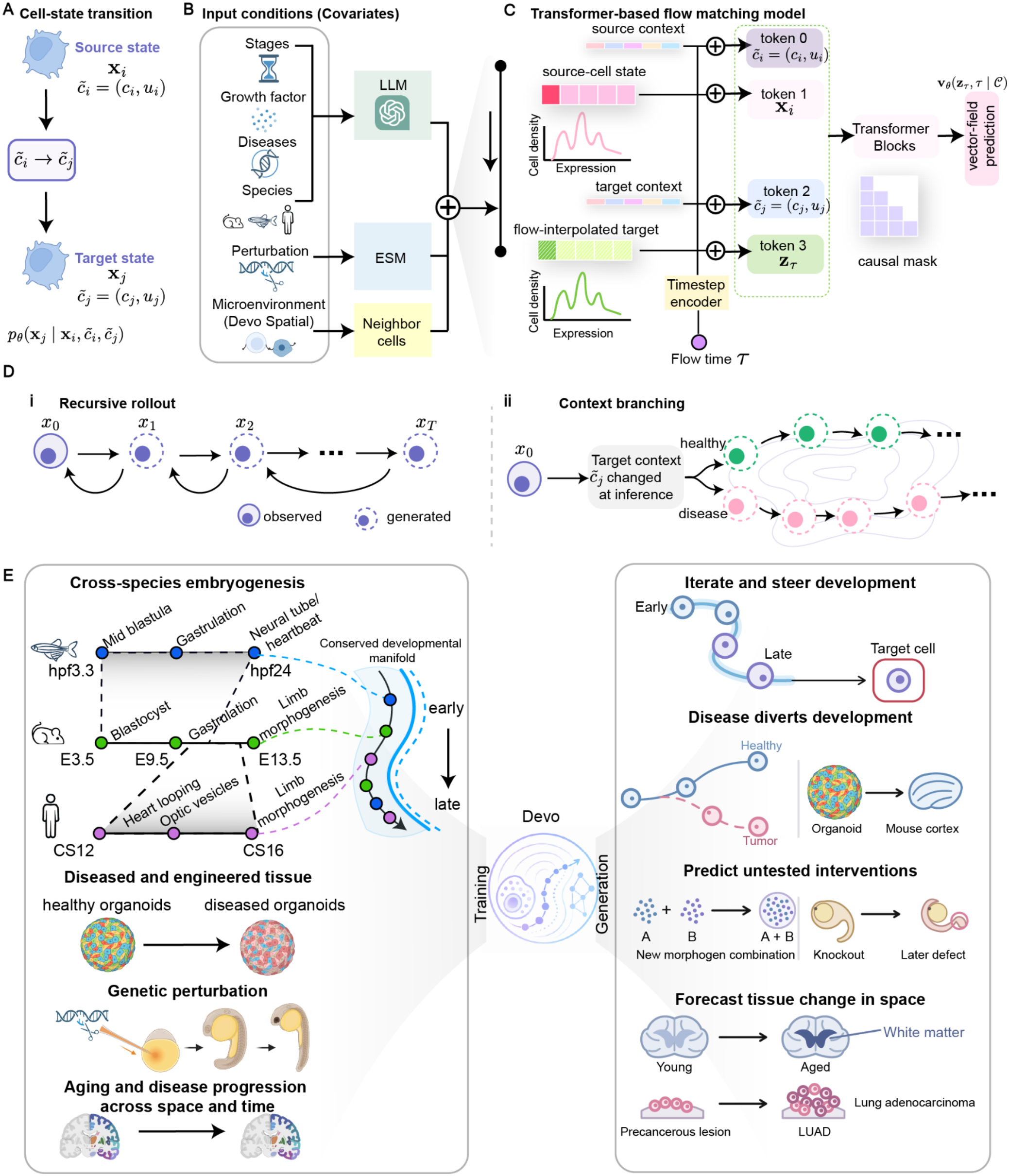
Devo, a spatiotemporal world model of cell state. **(A)** Cell-state transition modeled by Devo: the distribution of target states *x*_*j*_ given the source state *x*_*i*_, the source context 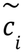, and the target context 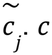, categorical conditions; *u*, continuous developmental coordinate. **(B)** Encoding of conditions. Text labels are embedded by a language model (LLM), a perturbed gene by a protein language model (ESM), and the microenvironment (Devo spatial) by the mean expression of neighboring cells. The embeddings are summed into one vector per context. **(C)** Architecture. Four tokens enter a causally masked Transformer: the source context, the source state, the target context, and the noised target state *z*_*τ*_. The network predicts the velocity field of the flow; *τ*, flow time. **(D)** Modes of prediction. (i) Rollout: each generated state is the source of the next step. (ii) Branching: the same source cells are predicted under different target contexts. **(E)** Training data (left) and the predictions evaluated in this study (right). The stages of zebrafish, mouse, and human embryos are placed on one developmental coordinate by conserved milestones. LUAD, lung adenocarcinoma. Panels were created using BioRender (https://www.biorender.com).

The conditions that determine the future of a cell differ in kind. An embryo atlas records species and stage, an organoid screen records which morphogens were added and at what concentration, a knockout atlas records which gene was disrupted, and a tumor section records histological stage and tissue location. Devo encodes each type of condition through a dedicated pathway and sums the resulting embeddings into one conditioning vector for the source context and one for the target context (**Figure 1B**; **Methods**). Text labels are embedded by a pretrained language model (text-embedding-3-large, OpenAI), so that labels with related meanings receive related embeddings. A morphogen cocktail is encoded by the factors that it contains and the dose of each, a disrupted gene by an embedding of its product from the protein language model ESM-2, and developmental stage additionally enters as the continuous time *u*. Where spatial coordinates are available, we provide a spatial variant, Devo spatial, in which each cell’s tissue neighborhood is summarized as the mean expression of its nearest spatial neighbors.

Devo implements this model as a causally masked Transformer trained by conditional flow matching (**Figure 1C**; **Methods**). An encoder maps gene expression to a low-dimensional latent space in which the flow acts, and a decoder maps generated states back to gene expression; both are trained jointly with the flow model. Each forward pass receives four tokens: the source context, the source state, the target context, and a partially noised version of the target state. The conditions are carried by their own tokens rather than added to the target token, which is intended to prevent the network from generating a cell of the requested stage from the conditions alone without reference to the source cell. The source and target cells of each training pair are not the same cell, so they were matched before training by optimal transport (OT)^56^ between consecutive stages, or adjusted according to the dataset (**Methods**). The network learns to transform Gaussian noise into the distribution of target states, so its output is a population of cells rather than a single average profile, and the source cell enters as a condition rather than as the starting point of generation.

The same architecture supports three kinds of prediction (**Figure 1D**). In one-step prediction, the target stage is predicted from measured cells at an earlier stage. In iterative prediction, each predicted population is used as the source of the next prediction, so that a trajectory can be extended stage by stage autoregressively from a single measured population. Because each step inherits the error of the previous one, iterative prediction, which we call rollout, tests whether errors compound when the model is applied to its own output. In conditional prediction, the target condition is changed, for example to a specified cell fate, to a morphogen cocktail or a gene knockout, or from a healthy to a disease state, while the source cells are kept. In the terms of a world model, the condition plays the role of the action. Comparing the predictions of the same cells under two conditions gives the change that the model attributes to the condition, which we use to study a disease condition in the mouse cortex.

Together, these modes of prediction allow Devo to address biological questions at time points and under conditions that were not measured (**Figure 1E**). Rollout simulates development from a single measured population, which we use to predict held-out stages of mouse and zebrafish embryogenesis and the development of human organoids over months of culture. Changing the condition while the source cells are held fixed predicts how an intervention or a disease alters those cells. In this way, we direct embryonic cells toward specified lineages, predict the response of induced human neurons to untested morphogen combinations, and transfer an autism condition learned in human cerebral organoids to the developing mouse cortex. Combining the two modes predicts how a perturbation changes the course of development, which we apply to the tissue defects that zebrafish gene knockouts cause at later stages. Finally, with the tissue neighborhood as an additional condition, Devo predicts how cells change within their tissue, as we show for regional differences in mouse brain aging and for the progression of lung precursor lesions to adenocarcinoma. For each system, we trained a separate Devo model on that system’s data and tested it on data withheld from training.

### Devo iterates and steers cell-state transitions across embryogenesis

Embryogenesis proceeds through temporally ordered molecular programs that combine conserved principles with species-specific trajectories^44,57–59^. Developmental change in single-cell snapshots comprises changes in cell state within a cell type and transitions between cell types^60,61^. Intermediate stages allow both to be examined along a generated trajectory rather than only at its endpoint, and known lineage relationships constrain which transitions are plausible. We first tested whether Devo predicts the next developmental stage from measured cells. We then tested rollout, the property that distinguishes a world model from a one-step predictor, by applying Devo iteratively to its own output. Finally, we specified a cell type only as the target condition and asked whether Devo could steer cells toward it.

We trained Devo on mouse, zebrafish, and human embryos spanning blastocyst or blastula stages to early organogenesis (**Figures 2A and S1**). Training examples for this model are developmental paths rather than isolated cells. The cells of consecutive stages were linked by unbalanced OT, and these links were sampled as chains that run across all stages of a species (**Methods**). Source and target stages were drawn at random positions along each chain, so that one model learns both transitions between adjacent stages and longer jumps. During training, the stage label and the continuous time were each withheld at random, so that the model can be conditioned on either. To test temporal generalization, six mouse and five zebrafish stages were withheld from training, and to test the generation of cell types absent from training, the forebrain/midbrain, hindbrain, and first-heart-field lineages were removed from all training data.

**Figure 2.**
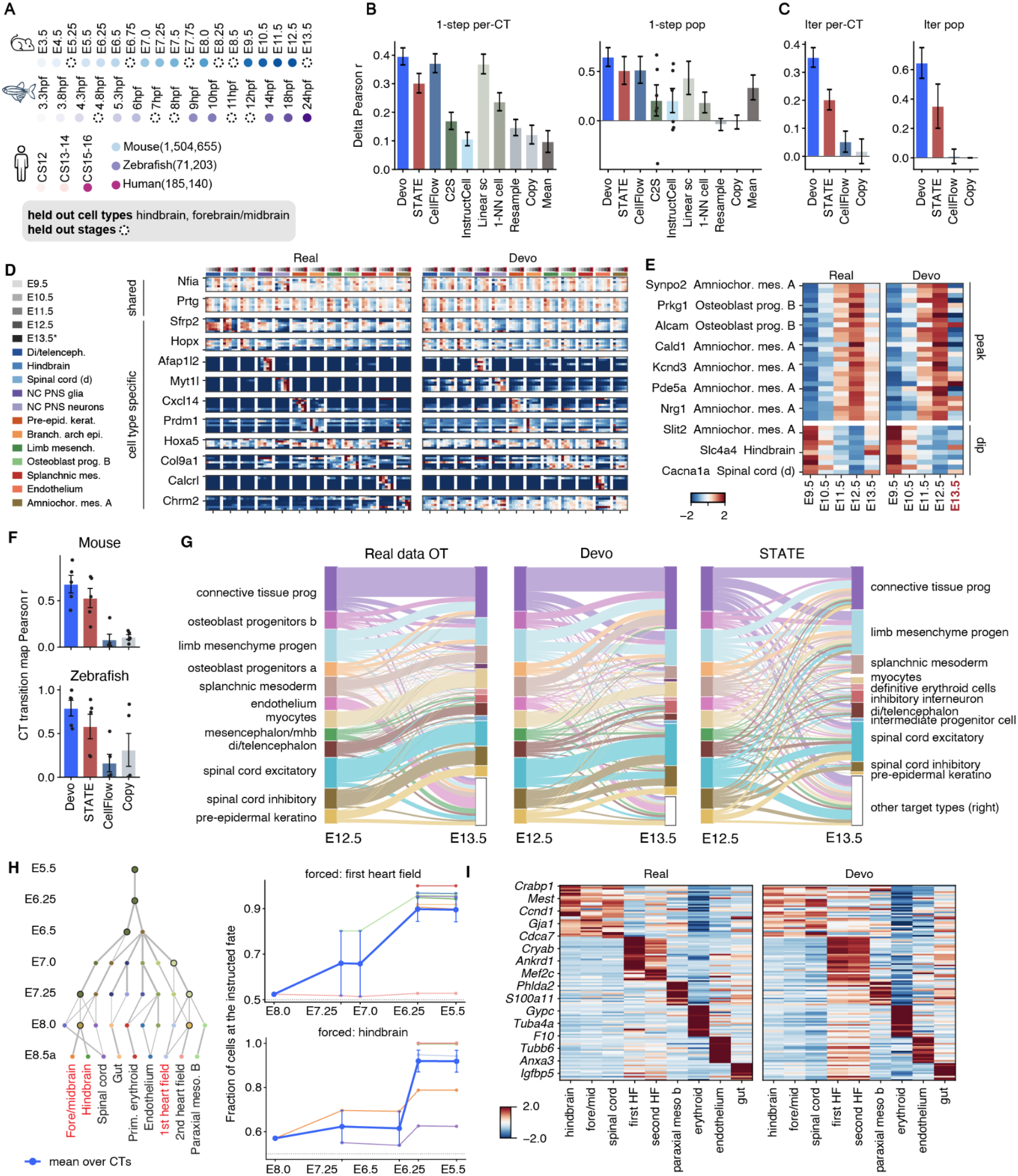
Devo predicts and composes cell-state transitions across embryogenesis. **(A)** Train-test split of the pretraining atlases. Cell numbers for each species are in parentheses. **(B**,**C)** Pearson correlation across differentially expressed genes (DEGs) between the predicted and real expression change relative to the preceding stage, for 1-step (B) or iterative (C) prediction, computed per cell type (left) or for the whole population (right). Held-out stages of mouse and zebrafish are pooled; C2S and InstructCell were evaluated in mouse only. Each method family is shown as its strongest variant, and methods with no iterative form are absent from (C). Bars show the mean and error bars the s.e.m. over held-out stages (population; n = 11, or 6 for mouse only) or over the cell types that each method generated at each held-out stage (per cell type; n differs between methods). Dots are individual values where n ≤ 10. **(D)** Temporal expression of genes shared across cell types or specific to one (rows), in real (left) and Devo-generated (right) cells of 12 cell types at five stages (columns). Devo was started from real E9.5 cells and applied iteratively to E13.5 (asterisk, held-out stage). Each specific gene was centered on its mean in its target cell type, and each shared gene on its mean within each cell type. All genes were scaled by the standard deviation of their temporal change across cell types, separately for real and generated cells. **(E)** Temporal expression of 38 gene-cell type pairs that peak (n = 28) or dip (n = 10) at E12.5, in real and Devo-predicted cells. Devo predicted the held-out E13.5 stage (red) in 1 step from real E12.5 cells; all other columns are real in both blocks. Values are z-scored for each row across stages, separately for the two blocks. **(F)** Agreement between the cell-type transition map of each method and the optimal-transport (OT) coupling of real cells under iterative prediction, as the row-wise Pearson correlation, in mouse (top) and zebrafish (bottom). Bars show the mean, and error bars are the s.e.m. over stage pairs (dots; n = 5). **(G)** Cell-type transitions from E12.5 to E13.5 under iterative prediction, for the OT coupling (left), Devo (center), and STATE (right). Source blocks are the 12 most abundant source cell types of the OT coupling, with heights proportional to their OT proportions, and are identical in the three columns. Ribbon width is the source proportion multiplied by the fraction of cells of that source type that a method assigns to each target type, and the height of a target block is the sum of its incoming ribbons. The white block pools all other target types. Colors are shared across columns. **(H)** Generation of a withheld identity from a specified target context. Left, TOME mouse lineage tree from E5.5 to E8.5a, restricted to the ancestors of nine terminal fates; edge width is the path weight, withheld cell types are red and source nodes are ringed. Right, the fraction of generated cells that lie closer in marker space to their specified fate than to an alternative fate, for the first heart field (top) or hindbrain (bottom) against each alternative reachable from the same source (dotted line, chance; real cells reach 0.96). Thin lines are individual alternative fates, colored as in the tree; the bold line is their mean ± s.e.m. (n = 1, 2, 2, 8 and 8 alternatives, left to right). The five points on each axis start from source cells of different stages and cell types (Methods). **(I)** Marker-gene expression (rows; the 20 top markers of each fate) in real E8.5a cells and in cells generated from E5.5 epiblast for nine specified fates (columns). Values are z-scored across fates, separately for real and generated cells.

We first evaluated one-step prediction at the held-out stages, measuring the correlation between the predicted and the observed change in expression from the preceding stage. We compared Devo with the perturbation models STATE and CellFlow at the same training settings. We also included Cell2Sentence and InstructCell, two text-to-cell generators that receive the target cell type as input. Analytical baselines comprised linear extrapolation of developmental trajectories, nearest-neighbor retrieval, resampling, population means, and copy-source, which returns the source cells unchanged (**Methods**). Across mouse and zebrafish, Devo achieved the highest mean agreement both within cell types and at the population level (**Figures 2B and S2**). Its advantage over CellFlow and linear extrapolation was small, consistent with reports that simple predictors remain competitive for single transitions^20–22^. The text-to-cell generators performed below linear extrapolation, even though they were given the cell type of the target.

The methods diverged when each was applied repeatedly to its own predictions. Starting from observed cells at the first stage, we used each generated population as the source of the next transition, so that after the first step every model operated only on its own output, and we scored the change from each model’s own preceding output to its prediction against the measured change between the corresponding real stages. Devo retained most of its one-step accuracy at both levels, whereas STATE lost about a third of its accuracy and CellFlow lost nearly all of it (**Figures 2C and S2**). For Devo, accuracy at each of the six held-out stages remained close to that of one-step prediction from real cells, including the stage that is 18 steps from the start of the rollout (**Figure S3A**). The failure of CellFlow was not caused by inaccurate individual transitions. Its one-step predictions at E13.5 covered the manifold of real cells, whereas its rolled-out cells left this manifold and collapsed onto a few cell types; rolled-out Devo and STATE cells remained on it (**Figure S3B**). The loss therefore arises from error that accumulates across steps.

We next asked whether the generated trajectories reproduce the molecular programs of development. Rolled out from real E9.5 cells to E13.5, Devo recapitulated programs shared across cell types, such as the rise of *Nfia* and the decline of *Prtg*, as well as programs restricted to individual lineages (**Figure 2D**). Genes that peak or dip at E12.5 provide a stricter test, because the change to E13.5 reverses the preceding trend and cannot be predicted by continuing it. When predicting the held-out E13.5 stage from real E12.5 cells, Devo reproduced this reversal (**Figure 2E**). Across all such genes, Devo predicted the direction of the reversal for most genes, whereas linear extrapolation predicted the opposite direction for most genes (**Figure S4B**).

Beyond expression changes within cell types, development requires cells to move between cell types. We therefore compared the cell-type transitions generated by each method with optimal-transport couplings between real cells at consecutive stages. Over a single step, most cells remain in their source type, so copy-source outperforms every model on this comparison (**Figures S4C and S4D**). Under rollout, this trivial solution is no longer available, and Devo agreed with the reference more closely than STATE, CellFlow, or copy-source in both mouse and zebrafish (**Figure 2F**). This also held when the comparison was restricted to cells that change type, excluding those that remain in their source type. From E12.5 to E13.5, Devo reproduced the major lineage flows of the reference, whereas STATE distributed cells across cell types that the reference does not connect (**Figure 2G**). Devo followed the reference at earlier stage pairs as well, whereas CellFlow and copy-source generated few cells of the types expected at those stages (**Figure S5**).

We then asked which genes of a source cell the model uses when it routes cells between fates. For four progenitor populations that split into two fates, we attributed the predicted fate of each cell to the expression of its own genes with Integrated Gradients, without giving the model the target fate (**Methods**). In primitive streak cells at E7.25, which give rise to rostral neuroectoderm or nascent mesoderm (**Figure S6A**), the largest attributions fell on known regulators of this decision^62–65^. Higher *Sox2* and *Pou3f1* moved the prediction toward neuroectoderm, whereas higher *Snai1*^*65*^, the WNT targets *Sp5* and *Nkd1*^*64*^, and the BMP4 targets *Id1* and *Msx1*^*66*^ moved it toward mesoderm. *Id1* differs only weakly between the cells of the two fates (**Figure S6B; Methods**), yet it has the fourth largest attribution of all genes, so the model draws on the signaling state of a cell and not only on fate markers^67^. Raising or lowering each of these genes by one standard deviation in the input shifted the predicted fate in the attributed direction, about ten times the shift produced by random genes (**Figure S6C**). Across the four populations, 23 of the 28 known regulators that are present in the gene panel were attributed in the direction reported in the literature (**Figure S6D**). In the primitive streak, genes of the epithelial-to-mesenchymal transition and of WNT and BMP signaling were attributed toward mesoderm (**Methods**). Changing the ten most attributed genes together moved the prediction by 2 to 11% of the difference between the fates. Devo therefore reaches a fate through many genes of modest effect, including the targets of the signals that pattern the embryo.

Finally, we asked whether Devo can be directed toward a specified fate. We held the source cells fixed and supplied the target fate as the condition, so that the fate was the only variable. We targeted hindbrain and first heart field, two of the withheld cell types, starting from progenitors at successively earlier stages back to E5.5 epiblast (**Figure 2H**). For each alternative fate reachable from a given source, we scored the fraction of generated cells that were closer to the specified fate than to that alternative, for which chance is 0.5. Generated cells were separated from distant lineages, such as primitive erythroid cells and endothelium, but not from sister fates. From every source, the first heart field was not distinguished from the second heart field, and hindbrain was not distinguished from the spinal cord or forebrain/midbrain. Across all nine fates tested, the generated populations reproduced the marker-gene pattern of the corresponding real populations (**Figure 2I**), which neither nearest-neighbor retrieval nor the text-to-cell generators achieved (**Figure S4E**). Devo thus directs cells to the correct lineage branch for cell types that it was never trained to generate, but does not yet resolve sister fates within a branch.

To test the design choices described above, we performed ablations: we retrained the embryo model with one component of the architecture or of the training procedure removed or replaced at a time, and scored each variant on all tasks (**Figures S7 and S8**). Optimal-transport pairing of training cells was the most important component: training on randomly paired cells reduced accuracy in most tasks, abolished rollout accuracy in mouse, and abolished steering. Replacing flow matching with a diffusion objective and removing the continuous developmental coordinate also caused large losses, the latter most strongly in one-step prediction and for non-monotonic genes. Withholding the stage label and the developmental coordinate at random during training improved one-step prediction in mouse and rollout in zebrafish. Learning the flow in a latent space further improved rollout and cell-type transitions in zebrafish and steering, at a small cost in mouse. Replacing the language-model embedding of cell-type labels with one-hot codes preserved steering toward the six fates that were present in training, but reduced steering toward the three withheld cell types to near chance, whereas the language-model embedding retained part of its accuracy for these cell types (**Figure S8E**). The one-hot code of a label that is absent from training is never updated, so steering toward unseen cell types requires an embedding that places such labels near related ones.

Together, these analyses show that a single transition rule of Devo predicts the next developmental stage, remains accurate when it is applied repeatedly to its own output, preserves cell-type structure, non-monotonic expression programs, and lineage routing, and can be directed toward the lineage branch of cell types absent from training.

### Development and its diversion by disease in human organoids

Human organoids recapitulate aspects of development and disease that are otherwise inaccessible in humans, and unlike embryos or patient tissue, they can be perturbed and sampled over time^48–50,68^. Organoid cultures could run for weeks to months, so long time courses are costly to sample. In brain organoids, for example, cell composition changes over months of culture, as progenitors give rise first to neurons and later to glia^48–50,68^. In diseased tissue, this trajectory is altered. A tumor retains cells in states that healthy tissue leaves behind^69^, and a neurodevelopmental mutation changes the balance between progenitors and the neurons that they produce. We first tested whether Devo predicts the development of healthy organoids. We then asked whether transitions learned from healthy tissue remain accurate when the starting cells are diseased. Finally, we asked whether a disease effect learned as a condition in one system transfers to a system where that disease was never observed.

To evaluate prediction in organoids, we used two published integrated atlases of human organoids^68,70^, from which we took time-resolved data of brain, intestinal, lung and pancreatic organoids from 24 studies. We evaluated each method by cross-validation over studies, so that every evaluated study was predicted by models that had not seen it (**Figure S9A**; **Methods**). Devo, STATE and CellFlow were each trained from random initialization on the remaining studies. For one-step prediction from the preceding measured day, Devo and STATE performed comparably, and both outperformed CellFlow, copy-source, and a linear predictor fitted on neighboring culture days (**Figure 3A**). For iterative prediction from the first measured day of each study, the three models performed similarly (**Figure 3A**). Results were consistent between brain and non-brain organoid studies (**Figure S9B**). Without any organoid training, the embryo-trained Devo and STATE models already captured part of the one-step change, whereas the embryo-trained CellFlow model did not, and none of the three was accurate under iteration (**Figure S9C**). The embryo-trained model thus carries some information that applies to organoids. Starting the organoid models from it, however, did not improve them over random initialization (**Methods**).

**Figure 3.**
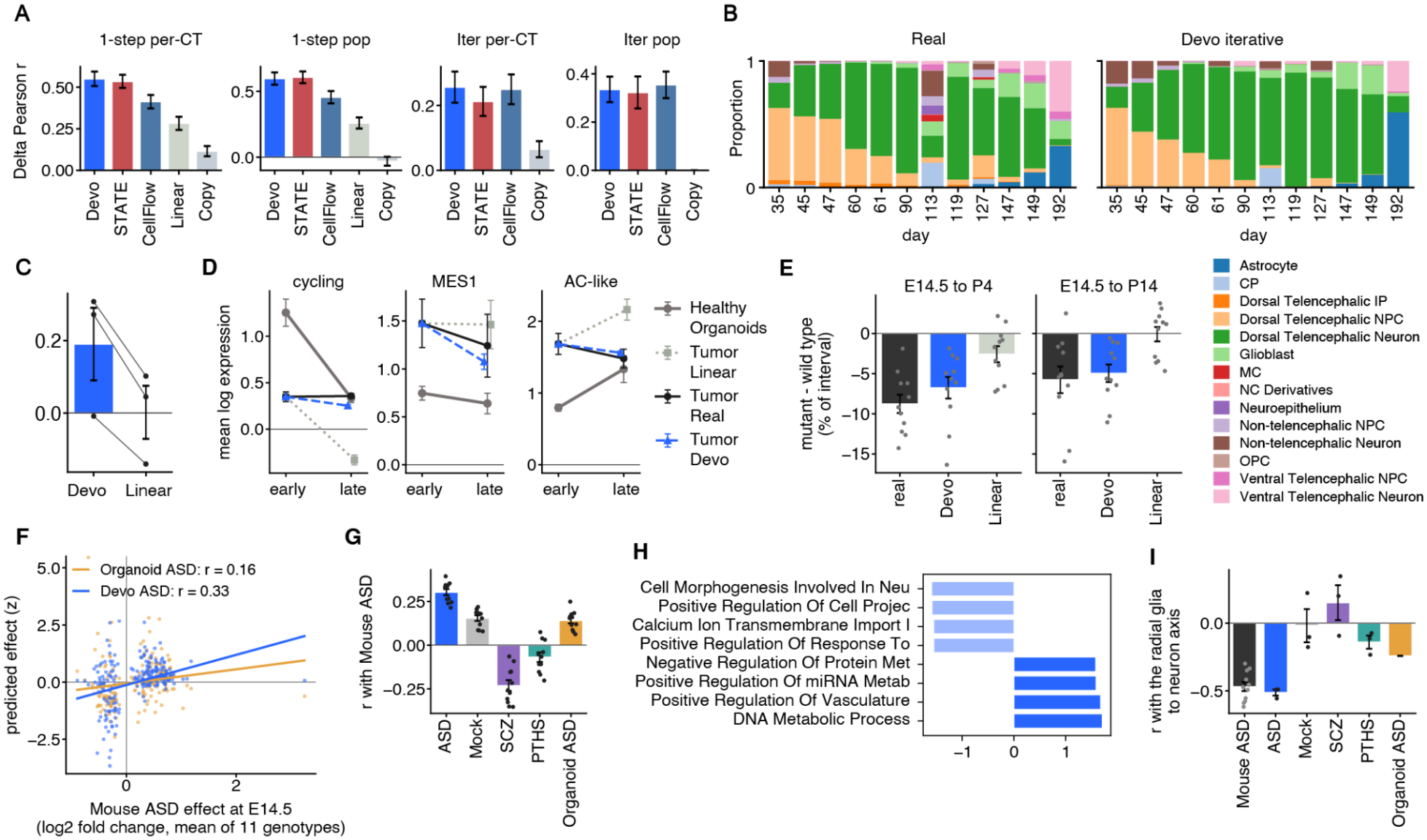
Devo predicts how engineered human tissue develops and how disease diverts it. **(A)** Pearson correlation across DEGs between the predicted and real expression change in organoid studies held out by cross-validation, for 1-step or iterative prediction, computed per cell type or for the whole population. Only methods that can take their own output as input are shown for iterative prediction. Bars show the mean and error bars the s.e.m. over studies (n = 20). **(B)** Cell-type composition across culture days in the held-out brain organoid study of Uzquiano et al., in real cells (left) and in cells generated by Devo under iterative prediction (right). **(C)** Pearson correlation between the predicted and real expression change from week 2 to week 24 in glioblastoma organoids, over genes that changed consistently across patients (n = 61). Bars show the mean and error bars the s.e.m. over patients (dots; n = 3); lines join values of the same patient. **(D)** Mean expression of three tumor-state programs early and late in culture, in healthy brain organoids (n = 10 and 7 samples) and in tumor organoids (n = 3 patients). Points show the mean and error bars the s.e.m. **(E)** Developmental shift of excitatory neurons in mouse ASD mutants relative to wild type at P4 (left) and P14 (right), as a percentage of the wild-type developmental interval; negative values are younger than wild type. Bars show the mean and error bars the s.e.m. over genotypes (dots; n = 11). **(F)** Predicted against measured ASD effect at E14.5 across genes (n = 208). Predicted effects are z-scored across genes; lines are least-squares fits. **(G)** Pearson correlation, across the genes in (F), between the measured ASD effect of each mouse genotype and each predicted effect. Bars show the mean and error bars the s.e.m. over genotypes (dots; n = 11). **(H)** Gene Ontology terms with the lowest and highest normalized enrichment scores for genes ranked by the predicted ASD effect at E14.5. **(I)** Pearson correlation of each effect with the radial glia-to-neuron axis; negative values indicate a shift toward progenitors. Dots are mouse genotypes for the measured mouse effect (n = 11) and training seeds for the tokens (n = 3). Bars show the mean and error bars the s.e.m.

Devo also reproduced the sequence of compositional changes during culture. In a held-out brain organoid study^71^, dorsal telencephalic progenitors declined steadily from the first measured day, dorsal telencephalic neurons expanded to a maximum between approximately days 60 and 120 and then declined, glioblasts emerged from approximately day 90, and astrocytes and ventral telencephalic neurons increased over the final two months. Initialized on the first measured day and applied to its own output thereafter, Devo reproduced the decline of progenitors, the rise and subsequent fall of neurons, the emergence of glioblasts and the late increase in astrocytes (**Figure 3B**). Across all held-out studies, the three models reproduced composition to a similar extent.

We next asked whether transitions learned from healthy development remain accurate when the starting cells are diseased. Glioblastoma organoids test this in a setting in which the healthy trajectory is the wrong prediction. We used organoids derived from three patients, sampled early and late in culture and not used for training. A Devo model fine-tuned only on healthy brain organoids received the early tumor cells together with the healthy condition, so that any disease-specific behavior in its prediction could arise only from the tumor cells themselves. For genes that changed consistently across patients, Devo recovered the measured change in each patient, whereas a linear trend fitted to healthy organoid development did not (**Figure 3C**).

Tumor-associated programs illustrate this divergence. Over a comparable culture interval, healthy organoids strongly downregulate cell-cycle genes as progenitors exit the cell cycle, whereas the tumors maintain their expression. Extrapolating the healthy trend thus predicts a decline that does not occur, whereas Devo predicts little change (**Figure 3D**). Similarly, the mesenchymal-like and astrocyte-like meta-modules from Neftel et al.^72^ decreased in the tumors. The healthy trend predicted no change in the mesenchymal-like program and an increase in the astrocyte-like program, whereas Devo predicted a decrease in both. Although the model had learned only healthy development, its predictions from tumor cells followed the tumor trajectory rather than the healthy one, indicating that the state of the starting cells, rather than the supplied condition, determined the predicted trajectory.

The glioblastoma organoids lack a matched healthy control within the same study, and none of the disease organoid studies in our atlas that include matched controls provide a time course with annotated culture days. We therefore turned to the developing mouse cortex, in which mice carrying mutations in 11 autism spectrum disorder (ASD)-associated genes and their wild-type littermates have been profiled at E14.5, P4 and P14^73^. These data provide both matched controls and a time course. They allow two tests: whether a model of healthy development propagates a disease phenotype from mutant cells, as in glioblastoma, and whether a disease condition learned in human organoids transfers to the mouse cortex in vivo.

Along the wild-type developmental axis, mutant excitatory neurons lagged behind wild-type neurons at both P4 and P14 (**Figure 3E**). We trained Devo on wild-type development only and used it to predict the P4 and P14 states of each animal from its E14.5 cells, without any information about genotype. The predictions from mutant cells reproduced most of the measured lag, whereas a linear baseline underestimated it. As in glioblastoma, a model of healthy development thus propagated a disease phenotype from the state of the starting cells, which suggests that the developmental delay is already encoded in mutant cells at E14.5.

We then asked whether the effect of ASD can be learned as an explicit condition in one system and transferred to another. We trained an ASD condition token on human cerebral organoids carrying knockouts of ASD-associated genes, paired with control cells from the same sequencing lanes^49^, in a model that was also trained on wild-type mouse cortical development. No mouse mutant cell was used in training. To separate the effect of the token from differences between starting cells, we predicted the same wild-type E14.5 cells twice, once with the ASD token and once with the healthy condition, using identical sampling noise, and took the difference between the two predictions as the predicted ASD effect. Across genes, this predicted effect correlated with the measured difference between mutant and wild-type mice, and more strongly than did the effect measured in the human organoids from which the token was learned (**Figure 3F**).

Two controls test the specificity of this agreement. A mock token, trained on pairs of control cells from the same organoid study, reached about half of the agreement of the ASD token. This part of the agreement therefore probably reflects features common to any token learned from that study rather than ASD itself. Tokens trained on organoid models of schizophrenia and Pitt–Hopkins syndrome did not agree with the mouse ASD effect, and the schizophrenia token was anticorrelated with it (**Figure 3G**). A disease condition learned in human organoids thus transferred to the mouse cortex, where it agreed more closely with the effect of ASD mutations than did the human measurement itself.

To interpret the predicted effect, we ranked genes by the change induced by the ASD token. In gene-set enrichment analysis, the processes most reduced by the token were neuronal morphogenesis, the organization of cell projections, and calcium import, and those most increased were DNA and protein metabolism (**Figure 3H**). Reduced neuronal programs, together with the developmental lag of the mutants (**Figure 3E**), suggested that the ASD effect delays the differentiation of cortical cells. To test this, we defined a differentiation axis in the real data as the expression difference between wild-type cortical-plate neurons and wild-type radial glia at E14.5. We then asked whether each effect points toward the neuronal or the progenitor end of this axis. Both the measured effect of the mouse mutations and the effect predicted by the ASD token pointed toward the progenitor end, consistent with delayed differentiation. The mock and schizophrenia tokens showed no such shift, and the Pitt–Hopkins token showed a weaker one (**Figure 3I**). At P4 and P14, after cortical neurogenesis is largely complete, the measured mouse effect no longer pointed in this direction (**Figure S9D**). A shift toward the progenitor state during cortical neurogenesis is consistent with the proposed roles of altered progenitor proliferation and delayed neuronal maturation in ASD^74^. Here, this shift emerged from a token learned in human organoids, without exposure to any mutant animal.

Together, these results show that Devo predicts the development of organoids and remains accurate when the starting cells are diseased. They also show that a disease effect learned as a condition in human organoids can be transferred to the developing mouse cortex, where it agrees with the effect of ASD mutations in mice and points to delayed cortical differentiation.

### Devo predicts the response to untested morphogen combinations

Cell fate can be redirected by the local environment. In development and in engineered tissue, this is done with morphogens, whose identity and concentration together specify regional fate: SHH ventrally, BMP4 dorsally, WNT inhibition anteriorly, and WNT activation, FGF8, and retinoic acid (RA) posteriorly. Because the signaling pathways interact, the response to a combination of morphogens cannot simply be read from the responses to each factor alone, and six morphogens at several concentrations each generate far more combinations than any screen can test. We therefore asked whether Devo predicts the response of cells to morphogen combinations that were not measured.

We trained Devo on a combinatorial morphogen screen in iPSC-derived induced neurons, in which NGN2 or ASCL1 induction generates excitatory or inhibitory neurons and BMP4, SHH, CHIR, XAV, FGF8 and RA were applied alone and in combination across a range of concentrations (**Figures 4A and S10A**). Each treated cell was paired with control cells of the same plate, and each cocktail, defined by the factors it contains and the concentration of each, entered Devo as a condition (Methods). We first trained on controls, all single factors, and 33 combinations, and held out 99 cocktails (**Figure S10A**). On the held-out cocktails whose factors had been combined in training at other doses, Devo predicted the transcriptional response more accurately than STATE, than an additive model that sums the responses to the single factors, and than a copy of the response measured for the same factors at the nearest doses in training (**Figure 4B**). Devo also predicted the response of each cocktail in the other induction background, NGN2 or ASCL1, as accurately as STATE and more accurately than the additive model (**Figure S10B**).

**Figure 4.**
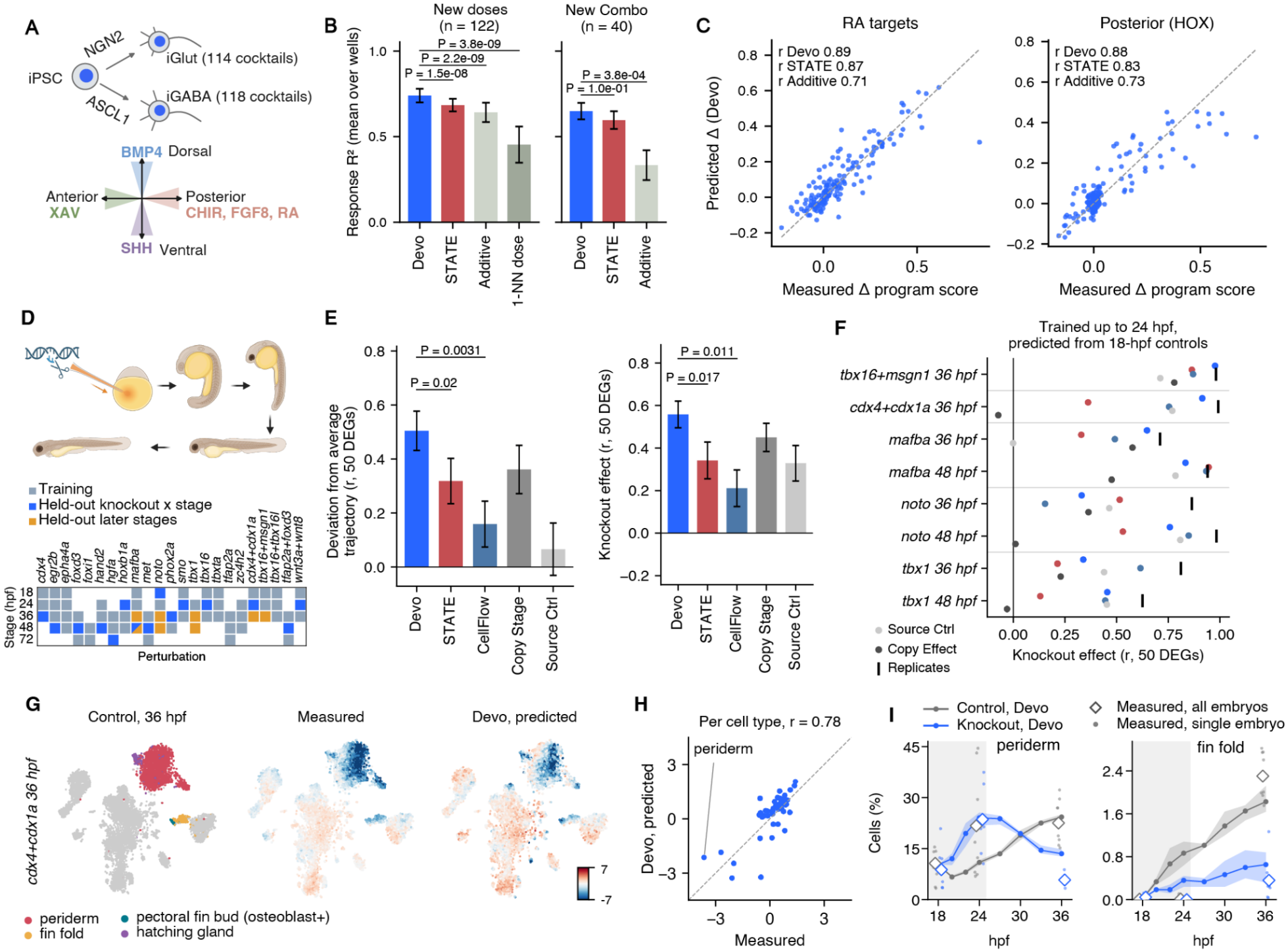
Devo predicts the response to morphogen combinations and to gene knockouts during development. **(A)** Design of the morphogen screen in iPSC-derived induced neurons, with the regional identity that each morphogen promotes. **(B)** Response R^2^ of held-out cocktails, for new doses of factor sets that were present in training (left) and for new combinations of factors (right). Bars show the mean and error bars the s.e.m. over wells (n = 111 for 1-NN dose). P values are from two-sided paired Wilcoxon signed-rank tests against Devo. **(C)** Predicted against measured change in the score of two gene programs, relative to control cells of the same plate. Each dot is one held-out well (n = 162). Pearson r values are means over three training seeds. **(D)** Design of the zebrafish knockout atlas (top) and the knockout–stage combinations that were profiled (bottom, n = 71). The split square is held out in both designs. **(E)** Pearson correlation between predicted and measured effects over 50 DEGs for held-out knockout–stage combinations, predicted from control cells at 18 hpf. Left, deviation from the average trajectory of the other knockouts; right, knockout effect relative to stage-matched controls. Bars show the mean and error bars the s.e.m. over combinations (n = 14). P values are from two-sided Wilcoxon signed-rank tests against Devo. **(F)** Knockout effect, as in (E, right), at stages later than those at which the knockout was present in training. Each dot is one method, colored as in (E); black ticks show the correlation between replicate embryos. **(G)** t-SNE of control cells at 36 hpf, colored by the four cell types most depleted in the *cdx4*+*cdx1a* knockout (left) and by the depletion score from measured (center) or Devo-predicted (right) knockout cells. Negative scores indicate depletion. **(H)** Mean depletion score of each cell type in (G), predicted against measured (n = 50 cell types). **(I)** Fraction of periderm (left) and fin fold (right) cells from 18 to 36 hpf in control and *cdx4*+*cdx1a* knockout embryos, predicted by Devo from 18-hpf control cells. Lines show the mean over three training seeds and bands the range (n = 8 embryos per condition and stage). Shading marks the stages at which the knockout was present in training.

To test combinations of factors that had never been applied together, we performed five-fold cross-validation over the sets of factors, keeping all single factors in training (**Figure S10C; Methods**). Devo again predicted the response more accurately than STATE. Its advantage over the additive model depended on the factors involved. For combinations containing FGF8, the sum of the single-factor responses predicted the combined response poorly, and Devo was far more accurate; for combinations without FGF8, which were close to additive, Devo and the additive model performed similarly (**Figure S10C**). Devo therefore learned how morphogens interact, rather than only summing their separate effects.

We then asked whether the predicted responses reproduce known morphogen biology. In the measured data, RA strongly induced its direct targets, such as CRABP1, CRABP2 and RARB, together with posterior HOX genes, and XAV, which inhibits WNT signaling, raised anterior forebrain genes such as FOXG1 and SIX3 (**Figure S10D**). Across held-out cocktails, Devo predicted how strongly each cocktail changed these programs as closely as STATE, and more closely than the additive model for all three programs (**Figures 4C and S10E**).

Together, these results show that Devo predicts the transcriptional response to morphogen combinations, including combinations of factors never applied together, and captures how the factors interact. Its predictions were limited to concentrations present in training: when one dose level of a factor was removed from every training cocktail, Devo was less accurate than the response measured at the neighboring dose level (**Figure S10F**). Such a model could be used to decide which of the many untested combinations to measure when deriving a desired regional identity.

### Devo predicts how genetic knockouts alter zebrafish development

The consequence of losing a developmental regulator depends on the stage at which it is examined. Each gene acts in particular tissues as they form, and early defects propagate into the tissues derived from the affected cells^75,76^. Predicting such an effect requires a model that combines an intervention with the development that follows it, which the preceding sections tested only separately. We therefore asked whether Devo predicts how the effect of a knockout changes across developmental stages.

We used the zebrafish perturbation atlas ZSCAPE^77^, in which 23 genes were disrupted singly or in pairs by CRISPR-Cas9 in one-cell embryos, and whole embryos were profiled by single-cell RNA sequencing at five stages from 18 to 72 hours post-fertilization (hpf) (**Figure 4D**). The targets include regulators of axial and paraxial mesoderm (*tbxta, tbx16, msgn1, noto*)^78^, the posterior body axis (*cdx4, cdx1a, wnt3a, wnt8*), the hindbrain (*egr2b, mafba, hoxb1a, epha4a*), the neural crest (*foxd3, tfap2a*)^79^, and Hedgehog signaling (*smo*)^80^. Devo, STATE and CellFlow were trained from random initialization on the same conditions, with each knockout encoded by a protein language-model embedding of the targeted gene product (**Methods**).

We first held out 15 knockout × stage combinations, keeping every knockout at other stages, and predicted each of them in a single step from control embryos at 18 hpf (**Figures 4D and S11A**). The model must then generate normal development to the target stage together with the departure from it that the knockout causes. Most of the change from the 18 hpf cells is normal development, which control and knockout embryos share, and part of the remaining change is common to many knockouts. We therefore scored two quantities: the knockout effect, which is the change in expression relative to control embryos of the same stage, and the deviation of each knockout from the average trajectory of the other knockouts, which is zero for a prediction that reproduces only the shared response (Methods). Devo predicted both more accurately than STATE and CellFlow (**Figure 4E**). Its generated populations were also closer to the measured cells than those of STATE and CellFlow (**Figure S11B**), and rollout through the intermediate stages was as accurate as the single-step prediction (**Figure S11C**). When the same combinations were predicted from control embryos of the target stage, so that no developmental interval had to be generated, Devo and STATE were similarly accurate, and both exceeded CellFlow (**Figure S11D**). The advantage of Devo therefore lies in the knockout-specific course of development over an interval, which STATE captured only in part.

We next asked whether the later effects of a knockout can be predicted from its early stages. For the five knockouts profiled at three or more stages (*noto, mafba, tbx1, cdx4*+*cdx1a* and *tbx16*+*msgn1*), we trained on the stages up to 24 hpf and held out the eight combinations at 36 and 48 hpf (**Figures 4D and S11A**). The knockouts differed in whether the effect at 24 hpf persisted, and the models differed most where it did not. For *tbx16*+*msgn1*, whose loss blocks the formation of paraxial mesoderm from early stages^78,81^, the effect at 24 hpf, carried forward onto control embryos at 36 hpf, already resembled the measured effect, and Devo, STATE and CellFlow were all accurate (**Figure 4F**). For *cdx4*+*cdx1a*, which pattern the posterior body axis^82^, the effect at 36 hpf was unrelated to the effect at 24 hpf. Devo still approached agreement between replicate embryos, whereas CellFlow and STATE were less accurate (**Figure 4F**). The same pattern held for *noto* and *tbx1* at 48 hpf, so that the margin of Devo over STATE was largest in the three combinations in which the early effect did not persist. Accuracy also followed the size of the effect: Devo was least accurate for *tbx1* and for *mafba* and *noto* at 36 hpf, whose effects were small and less reproducible between replicate embryos (**Figure 4F**). CellFlow matched Devo on the knockout effect overall, but its generated populations were far from the measured cells (**Figure S11E**). Starting from knockout cells measured at 24 hpf instead of control cells at 18 hpf did not change the accuracy of Devo (**Figure S11F**), so the measured early state of the knockout cells added nothing to what Devo had learned about the knockout in training.

We then asked whether the predictions reproduce the tissue defects of the knockouts. Without tbx16 and msgn1, paraxial mesoderm progenitors fail to form trunk somites^83^, and fast and slow muscle were the most depleted cell types at 36 hpf. Devo, which had seen this knockout only up to 24 hpf, predicted their depletion (**Figures S12A to S12C**) together with reduced expression of the sarcomeric genes neb, actc1 and acta1 (**Figure S12D**). Embryos lacking cdx4 and cdx1a have a truncated tail^82,84^. At 36 hpf they contained fewer fin fold and periderm cells, as did the other knockouts that truncate the tail (*cdx4, tbxta* and *wnt3a*+*wnt8*), and the depletion that Devo predicted followed the measured depletion across the cells of the embryo (**Figures 4G and 4H**). Predictions at intermediate times showed when these defects arise (**Figures 4I and S12E**). Muscle was depleted in *tbx16*+*msgn1* from 18 hpf onward, whereas the loss of fin fold and periderm in *cdx4*+*cdx1a* appeared only after 24 hpf, and Devo predicted both time courses from the stages up to 24 hpf. Across the eight held-out combinations, Devo predicted the changes in cell-type abundance modestly better than STATE and CellFlow (**Figure S12F**).

Finally, we tested the generalization of the knockout condition itself and of the stage coordinate. When five knockouts were held out at every stage, no model predicted their effects better than the average effect of the training knockouts (**Figure S11G**). The outcome differed among the five genes. Devo was accurate for *cdx4*, whose double knockout with *cdx1a* remained in training, and partly accurate for *egr2b* and *tbxta*, but it predicted effects opposite to the measured ones for *smo* and *zc4h2* (**Figure S11G**). When every condition at 48 hpf was held out and predicted from the same knockout at 36 hpf, Devo exceeded CellFlow but not a copy of the source cells (**Figure S11H**). Fine-tuning an embryo data pretrained Devo model slightly improved the prediction of the unseen knockouts, but not that of the held-out combinations or of later stages (**Figure S11I**).

Together, these results show that Devo predicts how development proceeds after the loss of a gene when the knockout has been observed at other stages, and more accurately than STATE and CellFlow when it starts from early control embryos. The later effect of a knockout was not always a continuation of its earlier effect, and Devo was most useful where it was not. Such a model could extend a knockout profiled early to the stages and tissues at which it was not measured, whereas the effect of a gene never perturbed in training remained beyond the models tested here.

### Devo predicts region-dependent aging of the mouse brain

In the preceding sections, each cell was described by its own transcriptome and by conditions assigned to the whole sample. In a tissue, however, how a cell changes also depends on its microenvironment, the cells and signals that surround it^85,86^. Spatial transcriptomics profiled at successive stages captures this context, and modeling it would extend Devo from a world model of isolated cells to one of tissue dynamics. We therefore gave Devo the microenvironment of each cell as an additional condition, summarized as the mean expression of its nearest neighbors in the section (**Figure 1B; Methods**). We refer to this model as Devo spatial, and to the same model trained without the microenvironment as Devo no spatial. Comparing the two isolates the contribution of the microenvironment.

Brain aging differs between cell types and between regions^54^, and a hallmark of aging, the activation of astrocytes and microglia, is most pronounced in white matter^87,88^. Because each section of an aging atlas comes from a different animal, the course of one brain between the sampled ages is never observed. A model that rolls a section forward could follow the same tissue, with its own regional organization, through ages at which that animal was not profiled. We used a MERFISH atlas of 1,453,144 cells from 20 mice aged 3.4 to 34.5 months, with one coronal section per mouse and one mouse per age^54^, and randomly held out five mice, and thus five ages, from training (**Figure 5A; Tables S1 and S2**).

**Figure 5.**
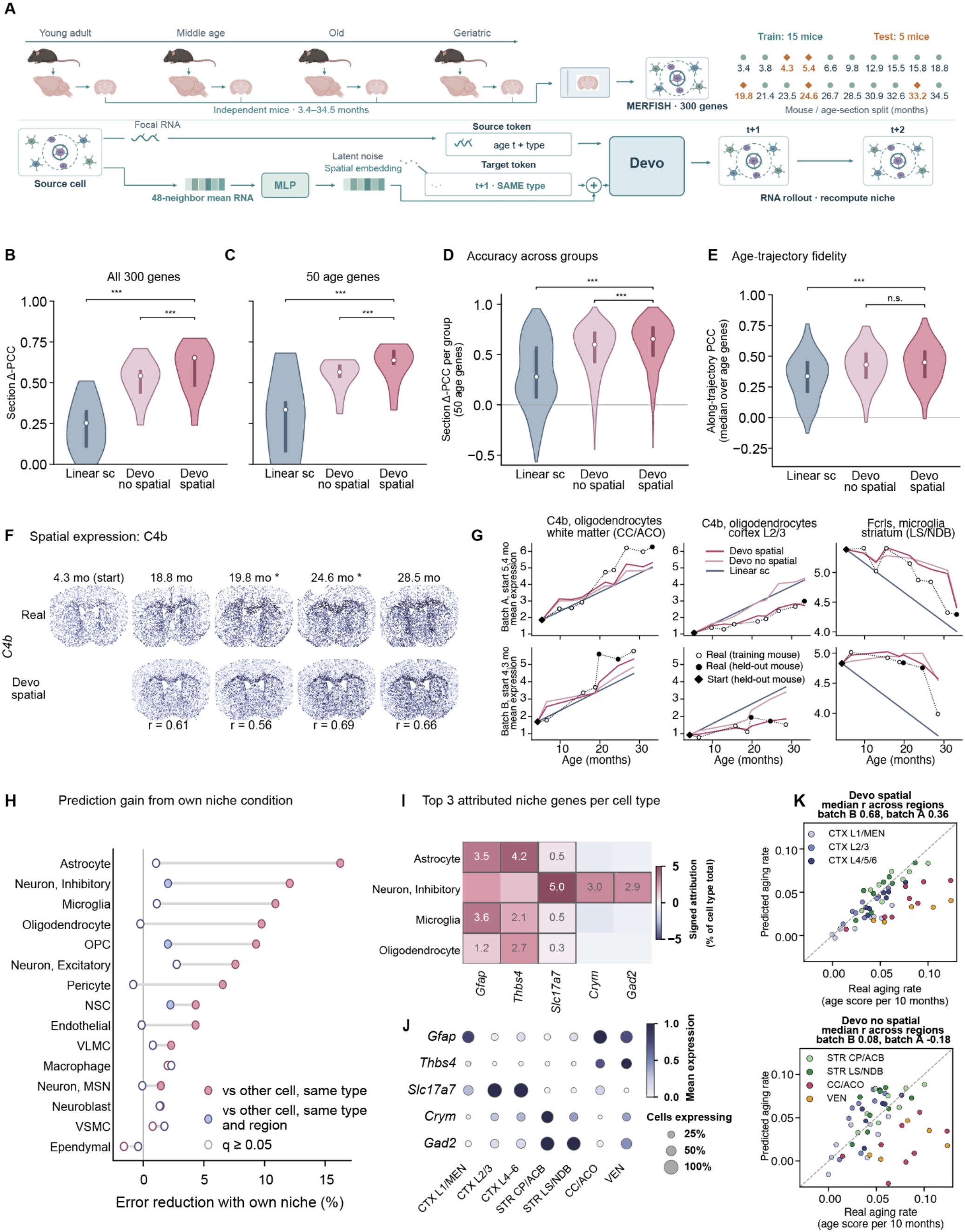
Devo spatial predicts region-dependent aging of the mouse brain. **(A)** Sampling of the MERFISH atlas of mouse brain aging, and the input and rollout of Devo spatial. **(B and C)** Section Δ-PCC, the Pearson correlation between the predicted and the real change in expression from the start section to the final section of a rollout, over all 300 genes (B) or the 50 age genes (C). n = 13 rollouts. P values are from two-sided Wilcoxon signed-rank tests against Devo spatial. B: Linear sc P = 4.9e-04, Devo no spatial P = 4.9e-04. C: Linear sc P = 4.9e-04, Devo no spatial P = 2.4e-04. **(D)** Section Δ-PCC as in (C) for each cell type × region group (n = 797 values from 70 groups in 13 rollouts). Tests as in (B): Linear sc P = 2.3e-79, Devo no spatial P = 7.0e-52. **(E)** Pearson correlation between predicted and real expression over the ages of the two long rollouts. Each value is the median over the 50 age genes for one cell type × region group (n = 126). Tests as in (B): Linear sc P = 1.8e-11, Devo no spatial P = 5.2e-02. **(F)** Expression of *C4b* in real sections (top) and in sections predicted by Devo spatial from the 4.3-month section (bottom). Asterisks mark held-out ages. r is the Pearson correlation between predicted and real expression on a 200-μm grid. **(G)** Mean expression of *C4b* in oligodendrocytes of white matter (CC/ACO) and cortical layer 2/3, and of *Fcrls* in microglia of the lateral septum (LS/NDB), along the long rollouts of batch A (from the 5.4-month section) and batch B (from the 4.3-month section). Open and filled circles mark real sections of training and held-out mice; the diamond marks the start section of the held-out mouse. **(H)** Reduction in the error of the predicted age score when a cell is predicted with its own microenvironment, compared with the microenvironment of another cell (n = 8,318 cells). q-values are from one-sided Wilcoxon signed-rank tests over cells with Benjamini–Hochberg correction. **(I)** Attribution of the predicted age score to genes of the microenvironment. Numbers mark the three genes with the largest attribution in each cell type. **(J)** Expression of the genes in (I) in each brain region. **(K)** Predicted against the real rate of aging for Devo spatial (top) and Devo no spatial (bottom). Each dot is one brain region for astrocytes, microglia, oligodendrocytes, or inhibitory neurons in one long rollout (n = 52). r is the Pearson correlation across regions within a cell type, shown as the median over all cell types with at least four regions (n = 9 in batch B and 10 in batch A).

Most cells of the adult brain keep their identity with age, and aging appears largely as changes in expression within each cell type^54,87^. Training pairs therefore linked each cell to a cell of the same type in the section of the next sampled age in the same batch. Because consecutive sections come from different animals, they were first aligned, and each cell was then paired by optimal transport with a cell of the same type at the corresponding position (**Figure S13; Methods**). Devo spatial received the cell type of each cell, but not its brain region, so any difference between regions had to be learned only from the cell itself and its microenvironment. To predict aging, we applied Devo spatial to its own output from a start section through the following ages of its batch, as in embryogenesis. Each cell kept its position in the start section, and its microenvironment was recomputed from the generated cells at every step (**Methods**). The rollout therefore has to preserve the spatial structure of the tissue, because the expression generated at one step forms the microenvironment of the next. We scored 13 rollouts that start from, pass through, or end at a held-out mouse, comparing each prediction with the real section at its final age, including two long rollouts that follow held-out young mice to old age.

We first scored the change in expression from the start section to the final section, which summarizes how the tissue ages. Devo spatial predicted this change more accurately than Devo no spatial and linear extrapolation (Linear sc), both over all 300 genes and over the 50 genes most consistently correlated with age in training mice (**Figures 5B and 5C**), indicating that the tissue context of a cell carries information about how it ages beyond its own expression. We also scored the change within each cell type × region group. Devo spatial was again more accurate than both baselines in most groups (**Figure 5D**), although the region of a cell was available to it only through the microenvironment. Along the two long rollouts, Devo spatial followed the age trajectories of single genes more closely than linear extrapolation and about as closely as Devo no spatial (**Figures 5E, S14A and S14B**). At the held-out ages alone, its error was lower than that of linear extrapolation in one of the two batches (**Figure S14C**).

Single genes showed where the models differ. The complement gene C4b, which rises with age most strongly in white matter, kept its regional pattern in the sections predicted by Devo spatial while its overall level rose, including at held-out ages (**Figure 5F**). Across the 16 mapped age genes, the maps of Devo spatial were closer to the real maps than those of Devo no spatial and comparable to those of linear extrapolation (**Figure S14D**). Along the two long rollouts, we then followed single genes in single cell types and regions (**Figure 5G**). In the real sections, *C4b* in oligodendrocytes rose with age in both white matter and cortical layer 2/3, but faster in white matter. Devo spatial followed the slow rise in the cortex and predicted a steeper rise in white matter, although it underestimated the level reached there. Devo no spatial and linear extrapolation predicted similar rises in the two regions and therefore overestimated C4b in the cortex. Other genes did not change at a constant rate. Fcrls, a marker of homeostatic microglia^89^, stayed roughly constant in microglia of the lateral septum until about 20 months of age and then declined. Both Devo models reproduced this plateau and the late decline, whereas linear extrapolation, which changes each gene at a constant rate, predicted a decline from the start.

To ask how the microenvironment improves these predictions, we gave each cell the microenvironment of another cell and measured how the error of its predicted aging changed (**Methods**). A cell’s own microenvironment improved the prediction most for astrocytes, inhibitory neurons, microglia, oligodendrocytes, and oligodendrocyte precursor cells, the cell types that occur in many regions, and little for cell types confined to one region, such as medium spiny neurons and ependymal cells (**Figure 5H**). A microenvironment taken from another cell of the same type in the same region recovered most of this gain (**Figures 5H and S15A**), and the gain tended to be largest for the cell types that Devo no spatial predicted least well (**Figure S15B**). The microenvironment therefore helps mainly by telling the model where a cell is.

We next asked which genes of the microenvironment the model uses. Attributing the predicted aging of each cell to the genes of its microenvironment (**Methods**) highlighted markers of the surrounding cells: *Gfap* and *Thbs4*, which are high in astrocytes of white matter and around the ventricles, *Slc17a7* of cortical excitatory neurons, and *Crym* and *Gad2* of striatal and septal neurons (**Figures 5I and 5J**). Each of these genes is expressed in a few brain regions. Across all 300 genes, the model relied more on genes whose level in the microenvironment differed more between regions (**Figure S15C**). The level of a gene in the microenvironment can differ between regions for two reasons: more neighbors belong to the cell type that expresses it, or the neighbors of that type express it more strongly. The level of *Slc17a7* mainly reflected how many excitatory neurons surround a cell, whereas the level of *Gfap* mainly reflected how strongly the neighboring cells expressed it (**Figure S15D**). The neighbors identified the region of a cell more reliably than the cell’s own expression did, and adding the cell’s own expression to its neighbors gave no further information (**Figure S15E**). Devo spatial thus reads the regional identity of a cell from its neighbors, without being told the region.

Brain regions differ in how fast their cells age. In the real atlas, the age-associated program of astrocytes, microglia, and oligodendrocytes rose about twice as fast in white matter as in the cortical surface, and inhibitory neurons also aged at different rates in different regions (**Figure S15F**), consistent with white matter as an early site of glial aging^87,88^. Devo spatial reproduced this ordering.

Within each cell type, the rates of aging that it predicted for different regions correlated with the real rates (median correlation over cell types 0.68 and 0.36 in the two long rollouts), whereas those of Devo no spatial did not (0.08 and −0.18), and linear extrapolation assigns the same rate to every region by construction (**Figure 5K**). Devo spatial still underestimated how much faster white matter ages. Together, these results indicate that the model uses the neighbors of each cell to place it in its region and to apply the faster or slower aging of that region.

### Devo predicts the progression of lung precursor lesions

Tumor progression changes not only the states of cells but also their types. Lung adenocarcinoma (LUAD) develops from atypical adenomatous hyperplasia (AAH) through adenocarcinoma in situ (AIS) and minimally invasive adenocarcinoma (MIA) to invasive disease, as alveolar type 2 (AT2) cells and their intermediates give rise to tumor cells^55,90,91^. Precursor lesions of the same stage also evolve differently from patient to patient, and a resected lesion cannot be followed further, so predicting how the precursor lesions of an individual patient would progress is of clinical interest. We used Visium CytAssist sections from 24 patients in whom one or more precursor lesions and an invasive LUAD had been resected in a single operation (**Figure 6A**). The lesions of one patient are distinct tissues at different stages rather than one tissue sampled over time, and we treated the sequence from precursor to LUAD within each patient as a trajectory in stages. Training pairs linked each spot of a precursor lesion to a spot of the same patient’s next-stage lesion by optimal transport, matching spots by both expression and position and without requiring the two spots to share a cell type (**Figures S16A-S16D; Methods**). For two of the three held-out patients, one with an AAH and one with an AIS lesion, we then predicted from each spot of the precursor lesion its expression at the LUAD stage, without telling the model which cell type the spot would become, and compared the predictions with the LUAD lesion of the same patient (**Methods**).

**Figure 6.**
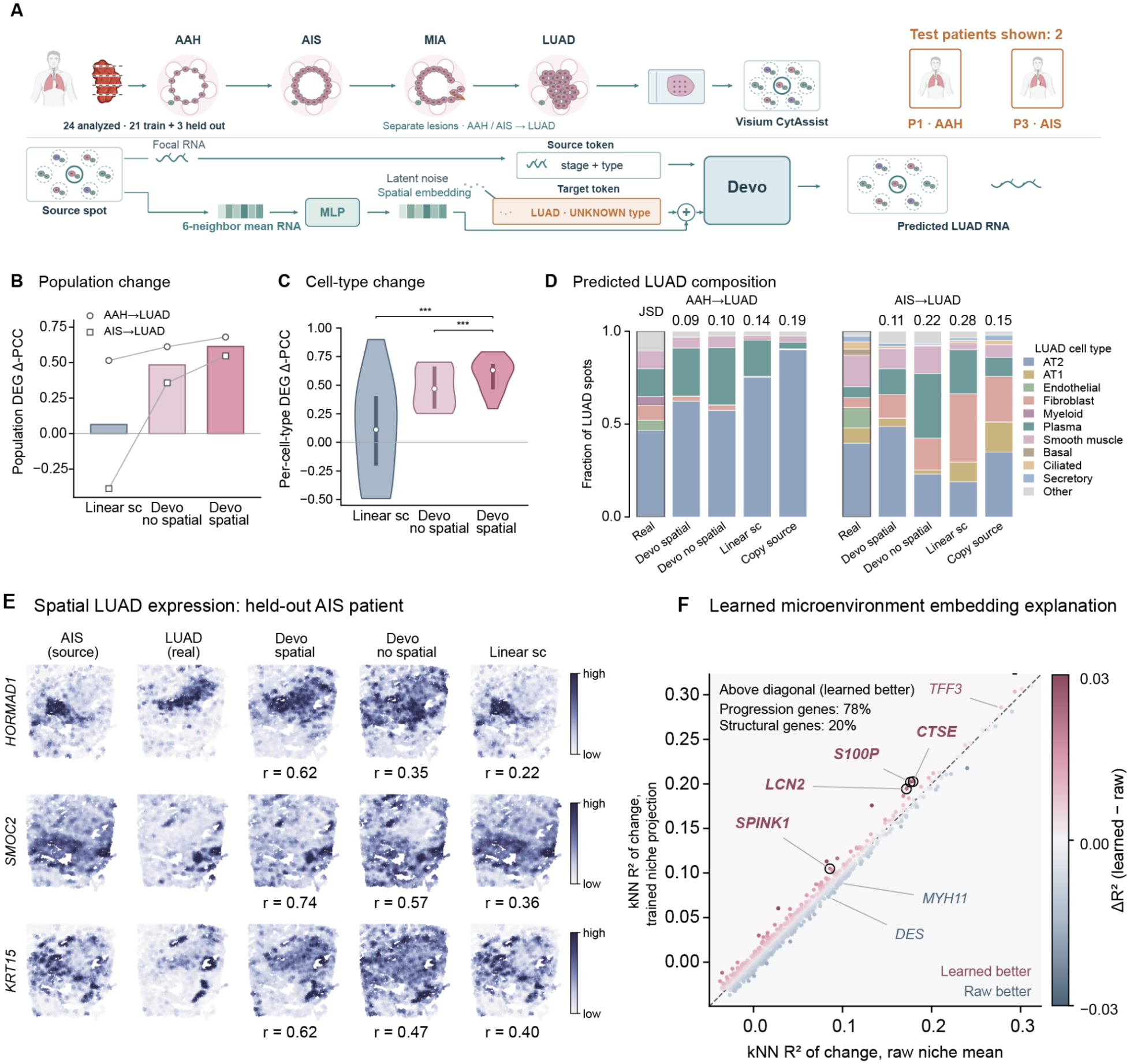
Devo spatial predicts the progression of lung precursor lesions. **(A)** Sampling of the spatial atlas of lung adenocarcinoma (LUAD) progression, and the input of Devo spatial. AAH, atypical adenomatous hyperplasia; AIS, adenocarcinoma in situ; MIA, minimally invasive adenocarcinoma. **(B)** Pearson correlation between the predicted and the real mean change in expression from precursor to LUAD, over the DEGs of each transition. Bars show the mean of the two held-out patients. **(C)** As in (B), within each source cell type of each patient (n = 12 groups of patients × source cell types). White dots show the median and bars the interquartile range. P values are from two-sided Wilcoxon signed-rank tests against Devo spatial: Linear sc P = 9.8e-04, Devo no spatial P = 4.9e-04. **(D)** Cell-type composition of real and predicted LUAD spots (n = 8,000 spots per patient). Numbers show the Jensen-Shannon divergence (JSD) from the real composition. **(E)** Expression of three genes in the held-out AIS patient, drawn at the positions of the AIS spots: measured in AIS, measured in the paired LUAD spots, and predicted at the LUAD stage. r is the Pearson correlation with the real LUAD map. **(F)** R^2^ of a k-nearest-neighbor regression of the change in expression from precursor to LUAD, with neighbors defined by the mean expression of the neighboring spots (x-axis) or by its learned embedding in Devo spatial (y-axis). Each dot is one gene (n = 1,499). Percentages give the share of genes above the diagonal among 23 progression genes and 15 structural genes.

Devo spatial predicted the change in expression from precursor to LUAD most accurately in both patients (**Figure 6B**). This change mixes two processes: cells of each type change state, and the proportions of cell types shift as tumor cells expand. Within each source cell type, Devo spatial again outperformed both baselines, and it was more accurate than Devo no spatial for every cell type in both patients (**Figure 6C**). The surroundings of a spot therefore carry information about how the spot changes during progression. To compare the shift in proportions, we labeled each predicted spot with a cell-type classifier trained on LUAD spots of training patients. The LUAD composition predicted by Devo spatial was closer to the real composition than those of Devo no spatial and linear extrapolation (Linear sc), and than that of the unchanged precursor, in both patients (**Figure 6D**). For AT2 spots, from which tumor cells arise, only Devo spatial moved the predicted states closer to the real LUAD states than the precursor states were in both patients (**Figure S17A**).

Progression also differs between parts of a lesion. We therefore asked whether the predictions reproduce where in the precursor lesion each gene will be high or low at the LUAD stage. In the held-out AIS patient, Devo spatial reproduced the patterns of *HORMAD1*, a cancer-testis gene, *SMOC2*, and *KRT15* more closely than Devo no spatial and linear extrapolation (**Figure 6E**). Across all differentially expressed genes, Devo spatial reproduced these patterns better than Devo no spatial and linear extrapolation in the AIS patient, whereas it performed similarly to both in the AAH patient (**Figures S17B and S17C**). Because the two lesions of a patient are separate tissues, this comparison depends on how precursor and LUAD spots are paired, which weighs expression against spatial location. When the test spots of the AIS patient were paired again with different weights on spatial location, without retraining, Devo spatial remained closer to the real pattern than Devo no spatial for 55% to 59% of the 428 genes at every weight. It was also closer than the precursor map for 53% to 63% of the genes at the three weights, but not when aligning cells using expression only (45%; **Figure S17D**).

Finally, we asked what Devo spatial learns from the surroundings of a spot. Devo spatial converts the mean expression of the six neighboring spots into an internal representation before using it (**Figure 6A**). In the held-out patients, we asked whether spots whose surroundings are similar in this representation also change similarly from precursor to LUAD, and compared this with the same question asked of the raw neighbor expression (**Methods**). For most genes, the two gave similar results, but for genes associated with tumor progression, such as *LCN2, S100P, CTSE* and *SPINK1*, the learned representation grouped spots by their change more accurately than the raw neighbor expression did (**Figure 6F**). The same network with random weights showed no such difference (**Figure S17E**), so the difference arises from training. Devo spatial thus learns a description of the surrounding tissue that is organized by the progression of the lesion.

## Discussion

We introduced Devo, a spatiotemporal world model of cell state. Devo predicts the next state of a cell from its current transcriptome, the elapsed interval, a specified condition, and, where available, its tissue neighborhood, and it can be applied to its own output to extend a trajectory. It is a conditional flow-matching model on a causally masked Transformer, with language-model embeddings of categorical conditions, a protein language-model embedding of disrupted genes, and a neighborhood embedding for spatial data, so that one architecture accepts conditions of different kinds. This architecture was trained on embryogenesis in three species, organoids, a morphogen screen, a gene-knockout atlas, and spatial sections of aging and tumor tissue.

Three results distinguish Devo from single-cell models that predict a response in one step. First, Devo can remain accurate under rollout where the other models do not. In the embryo, where rollout runs through up to 18 stages within the training atlas, Devo kept its one-step accuracy, stayed on the manifold of real cells and preserved cell-type structure, non-monotonic programs and lineage routing, whereas STATE lost about a third of its accuracy and CellFlow nearly all. This did not hold in every system. In organoid studies withheld from training, all three models lost about half of their accuracy under rollout, and in the zebrafish atlas, where only one to four steps separate the stages, rollout and a single step were equally accurate. The accuracy of rollout therefore depends on how far the state changes and on whether the trajectory lies within the training data.

Second, Devo predicts a perturbation together with the development that follows it. In zebrafish, the later effect of a knockout was not always a continuation of its earlier effect, and Devo was most useful where it was not. Queried at times between the sampled stages, Devo also predicted when a tissue defect arises. The conditioning is interventional: with the source cells and the sampling noise held fixed, changing only the condition steered cells toward a specified lineage and gave the predicted effect of a disease condition, which could be carried from human organoids to the mouse cortex.

Third, tissue context improves prediction and can be interpreted. In the aging brain, Devo Spatial read the regional identity of a cell from its neighbors, without being given the region, and reproduced the ordering of regional aging rates within cell types. In lung lesions, it learned a representation of the surrounding tissue that is organized by the progression of the lesion.

The predictions could also be traced back to their inputs. Attribution pointed to genes with a known role: targets of WNT and BMP signaling for the choice between neuroectoderm and mesoderm in the primitive streak, and markers of the surrounding cell types for the regional identity of a cell in the brain.

Beyond the benchmarks, Devo Spatial reproduced disease biology from models trained only on healthy tissue. From tumor cells, a model trained only on healthy development followed the tumor trajectory rather than the healthy one, so the state of the starting cells, not the supplied condition, set the prediction. In the developing cortex, the same kind of model propagated the developmental lag of autism-associated mutants from their cells at an early stage, and a disease token learned in human organoids, carried to the mouse cortex, agreed with the effect of the mouse mutations and pointed to delayed cortical differentiation. These cases suggest how such a model could be used: to extend a knockout profiled early to the stages and tissues at which it was not measured, to choose which untested morphogen combinations to measure, and to follow one tissue through ages or stages at which that individual was not sampled.

## Limitations of the study

We trained a separate model for each system. Initialization from the embryo-trained model did not improve the organoid models and gave at most small gains in the zebrafish knockout atlas, so a benefit of training on development first remains to be shown. More training data, and data from more systems, may be needed before one model generalizes across systems and before pretraining helps. On a single transition, the advantage of Devo over simple linear or copy-source baselines was small, consistent with reports that simple predictors remain competitive for single perturbations. The conditions under which larger models outperform such baselines have been examined recently^92^.

Generalization had clear limits. When steered toward a withheld cell type, Devo reached the correct lineage branch but did not resolve sister fates within it. The effect of a gene that was never disrupted in training was not predicted better than the average effect of the training knockouts. In the morphogen screen, the dose of each factor enters the model as a number, yet at a dose level absent from training, Devo was less accurate than a copy of the response measured at the neighboring dose. Human embryos were represented only by Carnegie stages CS12 to CS16, so prediction at other human stages was not tested; atlases of later human development, including those of single tissues, could be used for this in future work. We did not evaluate small-molecule perturbations. A compound can enter Devo through the same condition pathway, for example as an embedding of its chemical structure, and testing this on drug-response atlases such as Tahoe-100M is a direction for future work.

Each model reads and predicts a gene panel fixed before training. For the embryo model this is genes with one-to-one orthologs in all three species, and for the aging brain it is the 300 genes of the MERFISH panel. Genes outside the panel cannot be predicted and extending it will require further development. The panel lacks many master regulators of the fates studied here, such as *T, Mesp1*, and *Tbx6*, so the attributions identify their targets and signaling genes rather than the regulators themselves, and one of the 28 known regulators, *Isl1* in splanchnic mesoderm, was attributed in the direction opposite to the literature. All predictions are transcriptomic. In the spatial settings, they were tested on a few held-out individuals, and the lung comparison depends on the pairing of spots between separate lesions. Prospective experiments and larger longitudinal cohorts would be needed to establish the predictions as mechanisms and to support clinical use.

## RESOURCE AVAILABILITY

### Lead contact

Further information and requests for resources should be directed to and will be fulfilled by the lead contact, James Zou.

### Materials availability

This study did not generate any new, unique reagents.

### Data and code availability

- The public datasets used in this work were obtained as follows:
  - The mouse and zebrafish embryo atlases were obtained from https://tome.gs.washington.edu/. The human embryo atlas of Xu et al. was obtained from GEO under accession GSE157329.
  - Organoid data, healthy and disease, were taken from the Human Neural Organoid Cell Atlas, including its disease atlas, and from the Human Endoderm-derived Organoid Cell Atlas. Both are available through the Human Cell Atlas Data Portal (https://data.humancellatlas.org).
  - Single-nucleus data from 11 ASD mouse models were obtained from GEO under accession GSE328363.
  - The combinatorial morphogen screen of Lin et al. 2025 was obtained from GEO under accession GSE249572.
  - ZSCAPE was obtained from GEO under accession GSE202639.
  - The MERFISH aging mouse brain atlas was obtained from Zenodo (https://zenodo.org/records/13883177).
  - Visium CytAssist data for lung precursor lesions were obtained from GEO under accession GSE307534.
  - Glioblastoma meta-module gene sets were taken from Table S2 of Neftel et al.
- All original code has been deposited and will be publicly available for noncommercial use as of the date of publication.
  - Devo package: https://github.com/siyuh/Devo
  - Analysis: https://github.com/zhoujt1994/devo_paper.git

## ACKNOWLEDGMENTS

We thank Brian Plosky, Clara Maria Bacmeister, Dave Burke, Hani Goodarzi, Abhinav Adduri, Harrison G. Zhang, Madhav Mantri for helpful discussions and assistance with manuscript preparation. S.H. is supported by 1K99HG015128. Y.C. and J.Zhou are supported by funding from the Arc Institute.

## AUTHOR CONTRIBUTIONS

S.H., S.Q., and J.Zou conceived the study. S.H., Y.C., and J.Zhou developed Devo and performed the computational experiments and analyses. A.A. designed and performed the iPSC-derived neuron experiments and immunostaining. H.Y. advised on the model design. O.Q. and P.L. advised on the LLM embedding methodology. X.Z. advised on the world model framework. Y.B., E.S., W.S., and Z.H. advised on spatiotemporal analysis and disease modeling. X.Q., K.W.L., S.Q., and J.Zou provided critical scientific input and guidance throughout the project. J.Zhou, S.H., Y.C., and Y.B. wrote the manuscript with input from all authors. J.Zhou, J.Zou, and S.Q. supervised the project. All authors reviewed and approved the final manuscript.

## Methods

### Devo architecture

Devo is a conditional generative model that learns context-dependent transitions between cellular transcriptomic states. Given a source-cell state ***x***_*i*_, its associated biological context 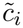, and a specified target context 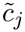, Devo models the conditional distribution

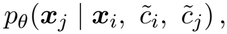

where ***x***_*i*_, ***x***_*j*_ ∈ ℝ^*G*^ denote the source and target gene-expression profiles over *G* genes. For a cellular state at developmental frame *s*, we define the biological context as 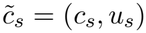. Here *c*_*s*_ comprises the categorical or semantic biological conditions, including species, developmental-stage identity, a growth-factor or cell-type label, a genetic or chemical perturbation and disease state. The scalar *u*_*s*_ denotes the continuous developmental coordinate, which runs from 0 to about 1 over embryogenesis and exceeds 1 for later stages (*Condition encoding*). We write Δ*u* := *u*_*j*_ − *u*_*i*_ for the signed developmental interval that separates the two frames. We abbreviate the full condition as 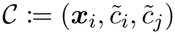, that is, every variable in this distribution other than the quantity being generated. At inference, the target context 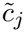 is chosen by the user and is not read from data, so it acts as a control variable on the source state.

This distribution has no closed form. It is defined implicitly by a velocity field that transports Gaussian noise onto the target-frame conditional distribution. The source cell is a condition and not the starting point of the generative path: transport runs from Gaussian noise to the target and does not carry ***x***_*i*_ into ***x***_*j*_. This formulation defines a conditional transition operator between cellular states. The operator can be applied to an observed state for one-step prediction, or to its own output to simulate longer trajectories, which we call rollout (iterative prediction). Alternative biological conditions can be supplied at inference to simulate state transitions under different developmental, disease or intervention contexts.

Devo parameterizes the transition operator using a causally masked Transformer trained with conditional flow matching (CFM). Within each forward pass, the source-cell transcriptome, the flow-interpolated target transcriptome, and the biological contexts associated with the source and target states enter as four separate tokens. At inference, a target transcriptome is generated deterministically from Gaussian noise by integrating the learned conditional velocity field. Throughout, *τ* ∈ [0, 1] denotes flow time and *u* denotes developmental time. The coordinate *u* is part of the biological context supplied to the model, whereas *τ* parameterizes the transport from noise to data and is not a biological condition.

### Data representation

The gene space is fixed across species. It is the intersection of one-to-one mouse-to-human and zebrafish-to-human orthologs that are detected at every developmental stage of every species, after removal of mitochondrial and ribosomal-protein genes, which gives *G* = 1925 genes. Writing *n*_*g*_ for the raw UMI count of gene *g* ∈ {1,…, *G*} in a given cell, the *g*-th coordinate of that cell’s state vector is the library-size-normalized, log-transformed expression

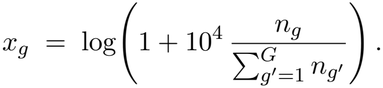

The gene-space model operates directly in this space, with no per-gene standardization. The model reported as Devo first encodes this vector into a latent space (*Latent space*).

Training examples are single-cell trajectories rather than isolated cells. For each species, entropically regularized unbalanced optimal-transport couplings were computed between consecutive developmental stages with `moscot` 0.5.0 [5], using its `TemporalProblem` interface over the `ott-jax` 0.6.0 backend [1]. Problems were prepared on a CCA-corrected joint principal-component embedding of each stage pair, with entropic regularization *ε* = 0.005 and the squared-Euclidean ground cost (the `moscot` default, not overridden). Marginals were uniform: no proliferation- or apoptosis-based growth rates were estimated. Both marginals were relaxed, so that mass could be created or destroyed where cell numbers change sharply between stages. We used *ρ*_*b*_ = 0.99995 throughout and set *ρ*_*a*_ per stage pair. For mouse, the value was taken from a hand-tuned table spanning 0.3 to 0.996 (Supplementary Table S3), and it was 0.95 by default for all remaining pairs. Because the exact full-rank solver degenerates on the largest late-stage pairs, problems in which the smaller of the two stages contained more than 2500 cells were solved by low-rank Sinkhorn with rank 2000 and batch size 3000. Smaller pairs, for which a rank of 2000 would exceed the problem size, were solved exactly at full rank.

Writing Π^(*s*)^ for the transport matrix between frames *s* and *s* + 1, we row-normalize it into a conditional distribution over descendants,

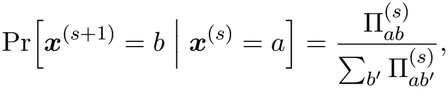

and draw a trajectory (***x***^(1)^,…, ***x***^(*T*)^) over *T* frames as the corresponding Markov chain: an ancestor cell is sampled at the first stage, and each successive cell is sampled from this conditional distribution. We draw 4 × 10^5^ such chains per species, which gives tensors of shape [4 × 10^5^,*T, G*]. Stages designated as held out are retained within each chain but masked from the training sampler. Held-out transcriptomes are therefore never seen during training, while the chain topology remains intact for evaluation.

Source–target pairs are drawn at random and are not restricted to adjacent frames. For each trajectory in a batch, *T* − 1 pairs of frame indices (*i, j*) are sampled uniformly subject to *j* > *i*, so that Δ*u* spans the full range of developmental intervals present in the chain. This sampling removes the degeneracy in which the stage-pair label alone determines Δ*u*, and it allows a single trained model to perform both single-step transitions and long-range direct jumps.

### Encoding of the biological context

The categorical component *c*_*s*_ is encoded offline. Each of its modalities (stage, species, growth factor or cell type, disease, and drug or gene perturbation) is represented by a fixed vector 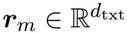 of dimension *d*_txt_ = 3072, obtained by applying a general-purpose language model to the corresponding label. The language model is not updated during Devo training. Each modality *m* is projected independently to the Transformer width *d* = 2048 by its own two-layer perceptron with weights 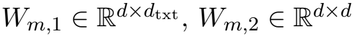 and biases ***b***_*m*,1_, ***b***_*m*,2_ ∈ ℝ^*d*^,

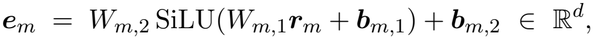

where SiLU(*a*) = *a* sigm(*a*) acts elementwise and sigm(*a*) = (1 + *e*^−*a*^)^−1^ denotes the logistic function. We write ***e***_spc_, ***e***_gf_, ***e***_dis_, ***e***_drg_ and ***e***_stg-txt_ for the resulting text embeddings of species, growth factor, disease, drug and stage.

The continuous coordinate *u*_*s*_ is encoded differently. It lies on a piecewise-linear, cross-species-aligned axis anchored at conserved morphological milestones, so that mouse embryonic day, zebrafish hours post fertilization and human Carnegie stage occupy one common coordinate. It enters the model through Fourier features with *K* = 8 integer frequencies followed by a single linear map with weight *W*_*u*_ ∈ ℝ^*d*×2*K*^ and bias ***b***_*u*_ ∈ ℝ^*d*^,

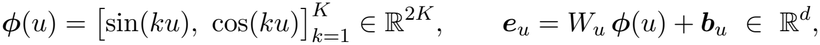

which makes the representation of developmental time smooth in *u*, so that it can be interpolated to coordinate values that were never observed during training.

The two encodings of developmental stage (the text embedding and the Fourier embedding) are combined by a learned elementwise gate with weight *W*_*g*_ ∈ ℝ^*d*×*d*^,

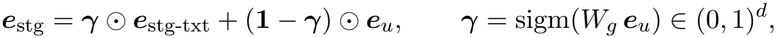

in which ⊙ denotes the elementwise product and **1** ∈ ℝ^*d*^ is the all-ones vector. The model reported as Devo is trained so that either encoding can also be used alone, which bypasses the gate: ***e***_stg_ = ***e***_*u*_ with *u* only, and ***e***_stg_ = ***e***_stg-txt_ with the stage text only (*Model variants*).

On the target side only, an explicit interval embedding is added. Its weight *W*_Δ_ ∈ ℝ^*d*×2*K*^ is zero-initialized, so that the branch contributes nothing at initialization and is used only if it reduces the loss:

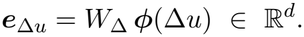

The information carried by ***e***_Δ*u*_ is formally redundant, because *u*_*i*_ and *u*_*j*_ are both supplied and their difference can be computed from them. We made the interval explicit to help the model with transitions over long intervals; its contribution is tested in the ablations (*Ablations*).

Finally, let ***e***_*τ*_ = MLP(PE(*τ*)) ∈ ℝ^*d*^ denote a sinusoidal embedding PE of flow time *τ* followed by a two-layer perceptron. The per-frame conditioning summaries are then the vectors

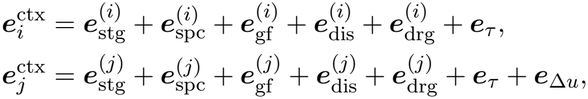

where the superscript (*i*) or (*j*) indicates that the embedding is computed from the source or the target context respectively.

### Generative framework

#### Step 1: a probability path from noise to data

We first define a continuous probability path that transforms Gaussian noise into target-cell transcriptomes under condition *C*. Let ***x***_*j*_ ∼ *q*(·| *C*) denote the expression profile of a target cell sampled from the conditional data distribution, and independently draw ***z***_0_ ∼ *N* (**0**, *I*_*G*_), where *G* is the number of genes. For a flow time *τ* ∈ [0, 1], we construct the linear interpolant

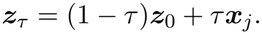

Thus, ***z***_*τ*_ is pure Gaussian noise at *τ* = 0, progressively incorporates the target-cell expression profile as *τ* increases, and reaches ***x***_*j*_ at *τ* = 1. Conditioned on ***x***_*j*_, the interpolated state follows

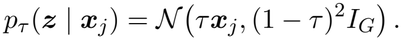

Averaging this conditional path over target cells sampled under *C* gives

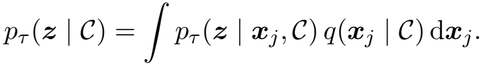

The resulting marginal path begins at the Gaussian reference distribution, *p*_0_ = *N* (**0**, *I*_*G*_), and terminates at the conditional data distribution, *p*_1_(· | *C*) = *q*(· | *C*). Generation can therefore be formulated as transporting samples from the Gaussian reference distribution to the target-cell distribution along this probability path.

#### Step 2: the velocity field that generates the path

For each noise–target pair (***z***_0_, ***x***_*j*_), differentiating the linear interpolant with respect to flow time gives

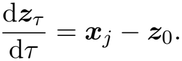

Thus, each interpolated sample moves at a constant velocity from its initial noise vector ***z***_0_ toward its paired target-cell transcriptome ***x***_*j*_. This pair-specific velocity cannot directly define a population-level velocity field, because a given intermediate state ***z***_*τ*_ = ***z*** may be generated by multiple noise–target pairs with different velocities. The velocity at (***z***,*τ*) is therefore obtained by averaging over the compatible pairs, conditional on the current state and biological context:

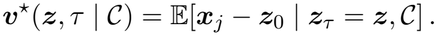

We next show that this conditional mean velocity generates the marginal probability path *p*_*τ*_ (***z*** | *C*). Let *ϕ* : ℝ^*G*^ → ℝ be an arbitrary smooth test function with compact support. The expectation of *ϕ* under the marginal path can be written as

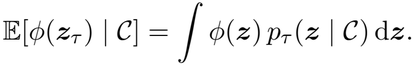

Differentiating the left-hand side with respect to *τ* and applying the chain rule gives

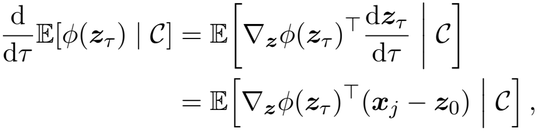

where the second equality follows from the pair-specific velocity ***x***_*j*_ −***z***_0_. Applying the tower property of conditional expectation and conditioning on the current state ***z***_*τ*_ yields

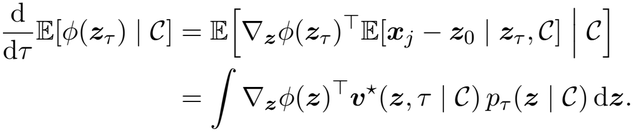

Differentiating the right-hand side of the expectation above under the integral gives a second expression for the same derivative:

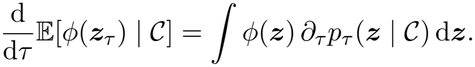

Equating the two expressions and integrating by parts, with the boundary flux assumed to vanish, gives

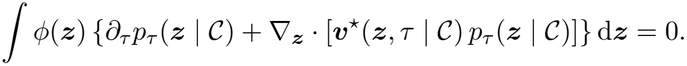

Because this identity holds for every smooth test function *ϕ*, the term in braces must vanish. The marginal path therefore satisfies the continuity equation

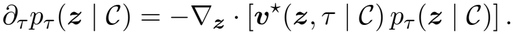

Consequently, the ordinary differential equation

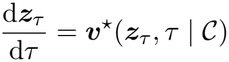

generates the marginal probability path. Integrating this equation from *τ* = 0 to *τ* = 1, starting from ***z***_0_ ∼ *N* (**0**, *I*_*G*_), produces a terminal state ***z***_1_ distributed according to the conditional target-cell distribution *q*(·| *C*).

#### Step 3: learning the marginal velocity field by regression

The marginal velocity field ***v***^⋆^ is defined through a conditional expectation over all noise–target pairs compatible with the current state and therefore cannot be evaluated directly. Conditional flow matching avoids computing this expectation explicitly by regressing the network against the tractable pair-specific velocity ***x***_*j*_ − ***z***_0_.

To see why this recovers the desired marginal field, let *Y* = ***x***_*j*_ − ***z***_0_ denote the pair-specific velocity and let *Z* = (***z***_*τ*_, *τ, C*) collect the variables observed by the network. For any velocity predictor *f* (*Z*), the expected squared error can be decomposed as

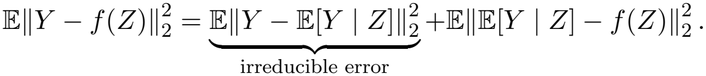

This identity follows by writing

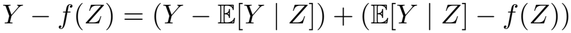

and expanding the squared norm. The resulting cross term vanishes because

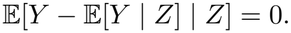

The first term of this decomposition is independent of *f*, whereas the second is non-negative and is minimized when

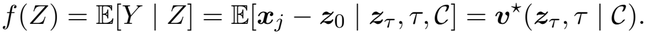

Thus, although the marginal velocity cannot be computed directly, minimizing the squared error against sampled pair-specific velocities recovers it at the population optimum.

Writing ***v***_*θ*_ for the neural velocity field described below, Devo is trained using the conditional flow-matching objective

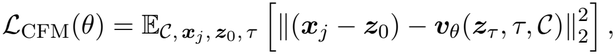

where ***x***_*j*_ ∼ *q*(· | C), ***z***_0_ ∼ *N* (**0**, *I*_*G*_), and *τ* is sampled uniformly from the 1,000-point grid 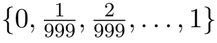. The interpolated state ***z***_*τ*_ is constructed by the linear interpolant defined in Step 1, and ‖ · ‖_2_ denotes the Euclidean norm on ℝ^*G*^.

#### Step 4: generating the conditional target distribution

Training yields a neural approximation ***v***_*θ*_(***z***, *τ, C*) to the marginal velocity field ***v***^⋆^. To generate a target-cell transcriptome, we first draw an initial state

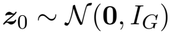

and evolve it from flow time *τ* = 0 to *τ* = 1 according to the ordinary differential equation

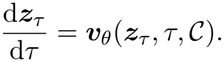

For a fixed condition *C*, let 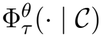 denote the corresponding flow map, such that

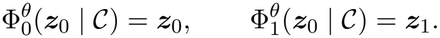

The conditional distribution represented by Devo is the pushforward of the Gaussian prior through the terminal flow map:

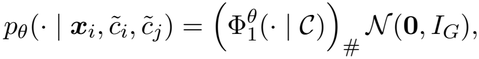

where 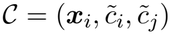 and *f*_#_*μ* denotes the distribution obtained by applying *f* to samples from *μ*. Equivalently, the terminal state

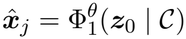

is a sample from 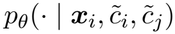.

At the population optimum of the conditional flow-matching objective, ***v***_*θ*_ = ***v***^*^ almost everywhere. Because ***v***^*^ satisfies the continuity equation derived in Step 2, integrating the sampling ODE transports the Gaussian initial distribution at *τ* = 0 to the conditional target distribution at *τ* = 1:

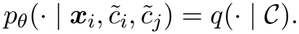

Thus, conditional velocity regression provides the training objective, whereas ODE integration converts the learned field into samples from the predicted target-cell distribution. In practice, we solve the sampling ODE numerically with 100 explicit Euler steps (*Sampling*).

#### Population-level regularization

In addition to the conditional flow-matching objective, we applied an auxiliary moment-matching loss, which encourages the reconstructed minibatch to retain the gene-wise mean and dispersion of the target-cell population. For each sampled flow time, the predicted velocity was converted into a one-step estimate of the target state:

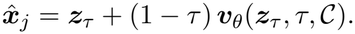

When the pair-specific velocity ***x***_*j*_ − ***z***_0_ is used, this expression recovers ***x***_*j*_ exactly. When the learned marginal velocity is used, it gives an estimate of the clean target state.

Let *μ*_*g*_(·) and *σ*_*g*_(·) denote the empirical mean and standard deviation of gene *g* across cells in a minibatch. We defined

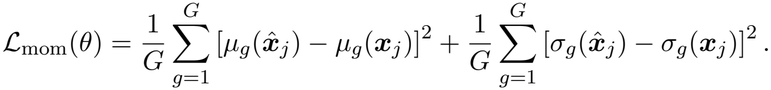

The total training objective was

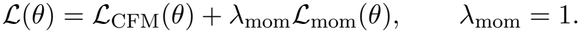

### Tokenization and causal Transformer

The velocity field ***v***_*θ*_ is parameterized by a causally masked Transformer. Transcriptomes enter through a shared linear projection *E* ∈ ℝ^*d*×*G*^,

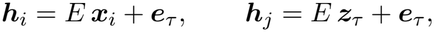

where ***z***_*τ*_ is the flow-interpolated target. The conditions are not added to the content tokens. Instead, the two conditioning summaries 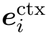 and 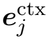 are separate tokens, which gives the length-four sequence

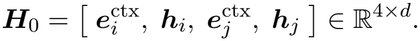

We chose this layout for the following reason. If the conditions were added directly to the target content token, the network could read every condition from that token and solve the task without using the source cell. Placing the conditions in separate tokens is intended to make the network use both the conditions and the source transcriptome. The sequence is processed by *L* = 3 Transformer encoder layers with *H* = 8 attention heads, hidden width *d* = 2048 and feed-forward width 2048, under the strictly upper-triangular causal mask ***M*** ∈ ℝ^4×4^ defined by *M*_*ab*_ = −∞ for *b* > *a* and *M*_*ab*_ = 0 otherwise:

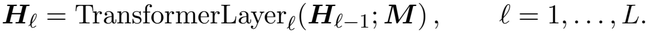

Under this mask, the target content token attends to all three preceding tokens, and no token attends to a later token. The mask acts within a single forward pass over these four tokens and is distinct from the rollout across developmental frames described under *Inference modes*. Writing ***h***^out^ = ***H***_*L*_[4] ∈ ℝ^*d*^ for the hidden state of the final token and *W*_*o*_ ∈ ℝ^2*G*×*d*^ for the output head, the velocity prediction is the first *G* coordinates of the head output,

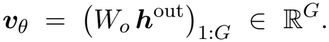

The model has 1.609 × 10^8^ parameters.

### Latent space

In the model reported as Devo in the main figures, the flow acts in a learned latent space of *d*_*z*_ = 200 dimensions, and the description above applies with the latent vector in place of the expression vector. Log-normalized expression is standardized per gene with the mean and standard deviation of the embryo training cells and is mapped to the latent space by an encoder. The encoder is a multilayer perceptron with one hidden layer of 1,024 units and SiLU activation, followed by layer normalization without learned scale or shift, so that the scale of each latent vector is fixed. A decoder of the same form maps a latent vector back to standardized expression, which is then returned to the log-normalized scale. The encoder and decoder are trained in the same run as the flow with a reconstruction loss, the mean squared error between the real cells of each batch and their decoded encodings. This loss is added to the training objective with weight 5. Source and target cells are encoded before they enter the flow, and the flow loss is computed on latent vectors detached from the encoder, so that the flow objective cannot be reduced by shrinking the latent space. At sampling, the source cells are encoded, the initial state is drawn as 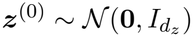, the flow is integrated in the latent space as described under *Sampling*, and the terminal state is decoded to expression. The output of every step is therefore in gene space, and a rollout encodes its own decoded output at the next step. The gene-space model, in which the flow acts on the 1,925 genes directly, is retained as an ablation arm (*Ablations*). The gene-space model is also the model used for the glioblastoma and mouse cortex analyses and, with 55 added genes, for the morphogen screen (*Morphogen screen*).

### Sampling

#### Numerical integration of the learned flow

To generate a target-cell transcriptome under condition *C*, we first sampled an initial state ***z***^(0)^ ∼ *N* (**0**, *I*_*G*_) and numerically integrated the learned ordinary differential equation from flow time *τ* = 0 to *τ* = 1. We used *N* = 100 explicit Euler steps with step size *h* = 1/*N* :

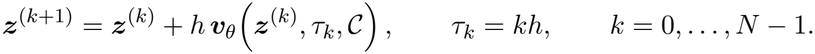

The terminal state

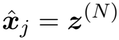

was returned as a sample from the predicted conditional distribution 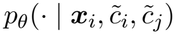. Sampling is deterministic given the initial Gaussian draw and the condition: no additional noise is introduced during ODE integration. Unless otherwise stated, all generated samples were obtained using 100 Euler steps.

### Inference modes

Let 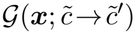 denote one application of the Euler sampler with source state ***x***, source context 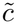 and target context 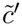. Three inference modes use the same trained model and differ only in the source cells and the conditions supplied.

#### One-step prediction

The source cells are real cells, and the target population is generated in a single application, 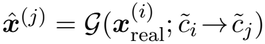. The two frames need not be adjacent.

#### Rollout

An entire developmental trajectory is generated by applying the model repeatedly, with each generated population used as the source of the next transition,

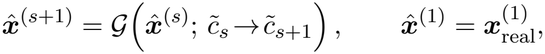

so that only the first population is real and every subsequent frame is model output.

A one-step prediction over a large interval, 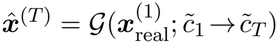, which we call a direct jump, produces a distant frame without generating intermediates. Comparing it with the rollout shows how much of the accuracy depends on passing through the intervening stages.

#### Conditional prediction

The source cells and the sampling noise are held fixed, and the categorical part of the target context is changed, for example to a specified cell type, a morphogen cocktail, a gene knockout or a disease state. The difference between the populations generated under two target contexts is the effect that the model attributes to the condition.

All training pairs have Δ*u*> 0, and all predictions in this study run forward in developmental time.

### Training configuration

Devo was optimized with AdamW at learning rate 10^−4^, weight decay 0 and exponential decay rates *β*_1_ = 0.9 and *β*_2_ = 0.999. The learning rate was not warmed up. Writing *n* for the optimizer-step index and *n*_max_ = 3 × 10^4^ for the total number of steps, it was decayed linearly to zero as *η*_*n*_ = *η*_0_ (1 − *n/n*_max_), with *η*_0_ = 10^−4^. Gradient norms were clipped at 1.0, and steps with non-finite gradients were skipped. Batches comprised 512 trajectories with no gradient accumulation. Each trajectory contributes up to *T* − 1 source–target pairs, which gives on the order of 10^4^ transitions per optimizer step. Species were mixed in approximately equal proportion (zebrafish 0.33, mouse 0.34, human 0.33) at the trajectory level.

Training ran for 3 × 10^4^ steps, equivalent to approximately 12.8 passes over the 1.2 × 10^6^ trajectories. Parameters were maintained in float32 and no mixed-precision training was used. Each run used a single NVIDIA H100 80 GB GPU and completed in 66–77 min, or approximately 1.1–1.3 GPU-hours per seed. Gradient checkpointing was not used. An exponential moving average of parameters with decay 0.9999 was maintained during training but was not used for evaluation. Checkpoints were written every 1500 steps. Checkpoints were not selected on validation or test-set performance: the final checkpoint at step 3 × 10^4^ was used for every evaluation of the embryo model. The checkpoints of the models trained on other systems are given in the sections of those systems. Three independent seeds (42, 1 and 2) were trained under an identical recipe.

### Model variants

The model reported as Devo is trained with stage and *u* dropout (*Ablations*), so that one set of weights can be run with both the stage text and *u*, with *u* only, or with the stage text only. With *u* only, developmental stage is represented only by the continuous coordinate *u* and its Fourier features. The mode used for each species is given under *Condition modes*: the mouse analyses use *u* only, and the zebrafish analyses use the stage text only. Variants of the model with one component removed or replaced are described under *Ablations*.

### Devo as a world model

We call Devo a world model in the sense used in machine learning: a model that predicts the next state of a system from its current state and an action, and that can be applied to its own predictions. Three properties of the transition model govern how it is used and evaluated.

#### It is action-conditioned

The target context 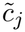 is supplied at inference rather than observed, so the same source state ***x***_*i*_ is mapped to different target distributions under different 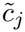. The categorical slots of *c*_*j*_ (cell type label, morphogen cocktail, gene knockout or disease state) and the coordinate *u*_*j*_ together play the role of the action.

#### It can be rolled out

The output of the model is a valid input to the model. It can therefore be applied to its own output to simulate a trajectory with no observed data at the intermediate frames (rollout). Errors can compound over the steps of a rollout, so rollout and one-step prediction are evaluated separately (*Inference modes*).

#### It admits counterfactual comparison

Because the action enters only through the condition, the same source population can be predicted under a substituted cell type label, perturbation or disease state, with the sampling noise held fixed, and the resulting populations compared.

Two qualifications limit this claim. First, the state is the transcriptome, or its encoding in the latent space, and not a planning state. Second, no planning or control procedure is built on the model in this work, and we make no claim in that direction.

### Data preprocessing and quality control

Cells were retained if they had at least 1,000 total UMI counts, a mitochondrial-gene fraction of at most 20% and at most 10,000 detected genes. The upper limit on detected genes removes likely doublets. Mitochondrial and ribosomal-protein genes were removed. Counts were normalized and log-transformed with Scanpy (v1.10.1) [16] as described under *Data representation*. The embryo model operates on 1,925 genes with one-to-one orthologs in mouse, zebrafish and human.

### Optimal-transport trajectory construction

Directed trajectories were built by coupling cells between temporally adjacent stages with entropically regularized unbalanced optimal transport; solver settings are given under *Data representation*. For each stage pair, the joint embedding was computed by canonical-correlation analysis on a PCA of the merged two-stage matrix (ALLCools `pca-cca`, joint PCA on the concatenated data, `row_normalize=False`), which reduces batch effects between stages. The cost was not rescaled.

Each stage was subsampled deterministically to at most 20,000 cells, with a fixed random seed per stage, before both the CCA and the OT step, and the same indices were reused throughout. The cells emitted into trajectories are therefore exactly the cells that the coupling indexes.

Ancestor-chain sampling of these couplings yields multi-stage trajectories (*Data representation*). The ablations contrast this coupling with a randomized-coupling control, the no-OT-coupling arm described under *Ablations*.

### Training data of the embryo model

For each species we constructed a separate Zarr store of 400,000 trajectories, each consisting of cells drawn at successive stages along that species’ developmental window. The cell numbers given below are the totals of each atlas; the trajectories were built from at most 20,000 cells per stage (*Optimal-transport trajectory construction*). Per-trajectory metadata carry the stage label, species and a cell-type label. In the embryo data, the condition slot that holds growth factors in other systems (*Condition encoding* under *Morphogen screen*) holds the cell type. It carries the real cell type of every cell in half of the trajectories and “unknown” in the other half, so that the model learns to generate cells both with and without a specified cell type. At evaluation, the label is set to “unknown” in every task except the steering task (Task 7), in which it names the fate toward which cells are steered. Disease, drug and spatial-neighborhood fields are set to “none” for all embryo data.

Each trajectory spans every stage of its species. Stages held out for zero-shot evaluation are stored in the trajectories and tagged, and the data loader removes them during training, so the model is never trained on a held-out stage as source or target.

#### Mouse (E3.5–E13.5)

The mouse embryogenesis data used here cover 19 developmental stages from E3.5 to E13.5, with 1,504,655 cells in total. The atlas contains a further 154,313 cells at E8.5b, the first stage profiled with the second technology; this stage was not used for training or for evaluation. Training stages were E3.5, E4.5, E5.5, E6.25, E6.5, E7.0, E7.25, E7.5, E8.0, E9.5, E10.5, E11.5 and E12.5 (13 stages). E5.25, E6.75, E7.75, E8.25, E8.5a and E13.5 were held out for zero-shot testing. Three cell types, forebrain/midbrain neuroectoderm, hindbrain neuroectoderm and first heart field, were held out at all stages to test whether Devo can generate cell types that it has not seen.

#### Zebrafish (3.3–24 hpf)

The zebrafish data cover 15 developmental stages from 3.3 to 24 hpf, with 71,203 cells in total. Five timepoints, 4.8, 7, 8, 11 and 12 hpf, were held out to evaluate generalization to intermediate stages, which leaves 10 training stages.

#### Human (Carnegie stages)

The human data cover three developmental stages, CS12, CS13–14 and CS15–16, with 185,140 cells in total. Because of limited sampling depth, no stages were held out.

### Condition encoding

#### Developmental stage and the developmental coordinate *u*

Each stage has two encodings. The stage text is the label of the stage together with its species (for example, the mouse embryonic day), embedded as described under *Text embeddings*. The developmental coordinate *u* places the stages of all species on one axis. Control points were fixed by hand at standard morphological milestones, such as the blastocyst, the onset of gastrulation, the neural plate, somite stages, limb buds and digit rays, and a milestone received the same value of *u* in every species. For mouse and zebrafish, *u* of a stage was obtained by piecewise-linear interpolation between the control points, in embryonic day or hours post fertilization. Each human Carnegie stage was assigned the value of the corresponding mouse stage directly. Organoid culture days were mapped by piecewise-linear interpolation between control points that are mostly not tied to named milestones. Embryogenesis spans *u* from 0 to about 1, and postnatal stages and long-term organoid culture were mapped to *u* > 1. Within a species, *u* increases strictly with time. The correspondence between species is imposed by this construction and is not estimated from the expression data.

#### Spatial-niche encoding

For the two spatial datasets, lung adenocarcinoma progression (Visium) and mouse brain aging (MERFISH), the microenvironment of a cell is the mean expression of its *k* nearest cells or spots in the same section (*k* = 6 for Visium, *k* = 48 for MERFISH). This mean expression is embedded by a two-layer perceptron and added to the target token (see ‘Spatial Devo: model and training’).

#### Text embeddings

Text labels were embedded with the OpenAI model `text-embedding-3-large` (3,072 dimensions). The embeddings were computed once and kept fixed during training.

### Inference

Cells were generated as described under *Sampling*. Each source cell conditions one generated cell, so the predicted population has the size of the source population and is aligned to it cell by cell.

In one-step prediction, the source cells are measured cells of the source stage, and the target population is generated in a single pass. In rollout, the model is applied recursively: it generates the next stage, uses its generated cells as the source of the following stage, and continues until the target stage. No measured expression enters the chain after the starting population. In the figures, the two settings are labeled 1-step and Iter.

Because the model was trained with stage and *u* dropout (*Ablations*), one trained model can be run with both stage text and *u*, with *u* only, or with stage text only. In the text-only mode, the embedding of the interval ***e***_Δ*u*_ is still supplied. One mode was selected for each combination of species and setting on the basis of the evaluation tasks, and all tasks of that combination report this mode: *u* only for mouse one-step prediction (Tasks 1 and 5 one-step, and Tasks 3, 4 and 7) and mouse rollout (Tasks 1 and 5 rollout), and stage text only for zebrafish one-step prediction (Tasks 2 and 6 one-step) and zebrafish rollout (Tasks 2 and 6 rollout). Because the mode was selected on the evaluation tasks, it is not independent of the reported scores; the results of all modes are shown in Figures S7 and S8.

Generated cells carry no cell-type label and were labeled by their similarity to measured cells of the target stage. For each species and target stage, measured target cells were standardized per gene and reduced by PCA, with the number of components chosen by a Kolmogorov–Smirnov test between the score distributions of adjacent principal components, and an approximate nearest-neighbor index was built on these cells. Each generated cell was projected with the same standardization and PCA and assigned the majority label of its 15 nearest measured cells. Generated expression in count space was first converted to log-normalized values. The same reference was used for every method and task. On held-out measured cells, this assignment reached approximately 85% accuracy, compared with 64–72% for the same procedure in log-normalized expression without PCA.

### Benchmark tasks and metrics

Seven benchmark tasks measure the model’s capacity to predict temporal gene-expression dynamics (Tasks 1–4), cell-type transitions (Tasks 5 and 6) and text-based gene-expression generation (Task 7). Tasks 1 and 2 measure the expression change at held-out timepoints in mouse and zebrafish.

Tasks 3 and 4 take one mouse interval and ask whether the change is placed in the correct cell types and whether the model reproduces gene trajectories that are non-monotone in time. Tasks 5 and 6 are fate-map tasks in mouse and zebrafish. In Task 7, the variable is the condition, not the source cell. The paired tasks, 1 with 2 and 5 with 6, are identical in construction, so a cross-species claim rests on the same measurement.

Tasks 1, 2, 5 and 6 are reported in both the one-step and rollout settings. Tasks 3, 4 and 7 are one-step only, because Tasks 3 and 4 are defined on a single E12.5 to E13.5 interval and Task 7 forces a fate label on a single transport. In Tasks 1–6, the cell-type label is set to “unknown”, so the model is not told the cell type of the target. In Task 7, it is set to a fate name, which is the variable that the task manipulates. In Tasks 1, 2, 5 and 6, generated cells are labeled by the cell-type assignment described above. Cells are grouped by source cell type in Tasks 3 and 4 and by the forced cell-type condition in Task 7.

#### Datapoints and error bars

The datapoints over which a metric is averaged differ by metric family. For Tasks 1 and 2, the per-cell-type and profile metrics take one value per (target, cell type), and the population and composition metrics take one value per target. Tasks 5 and 6 take one value per stage pair. For Task 7, the multiclass and marker-correlation metrics take one value per forced fate, and the pairwise metric takes one value per (anchor, other fate, source) triple. Each seed is a separate model whose predictions are scored independently, and expression is never pooled across seeds. Seed averaging is applied to the finished metric within each datapoint, so the reported spread is across datapoints. Tasks 3 and 4 are computed on pseudobulk over all cell types and genes at a single interval, so they produce one value per model per seed, and the seeds provide the only spread. Error bars therefore do not have a common interpretation across panels.

#### Tasks 1 and 2, mouse and zebrafish expression change

Task 1 measures the expression change at a held-out mouse timepoint relative to the preceding timepoint. The target and source pairs are E5.25 from E4.5, E6.75 from E6.5, E7.75 from E7.5, E8.25 from E8.0, E8.5a from E8.25 and E13.5 from E12.5. Task 2 uses the same construction in zebrafish, with 4.8 hpf from 4.3 hpf, 7 hpf from 6 hpf, 8 hpf from 7 hpf, 11 hpf from 10 hpf and 12 hpf from 11 hpf.

To focus on the genes that change between the two stages, all change metrics are computed on the top 50 temporal differentially expressed genes (DEGs), defined per pair as the genes with the largest absolute Wilcoxon rank-sum statistic between real target and real source cells. The statistic is computed across single cells rather than pseudobulk means, and the gene set is defined from real data alone, so all models are scored on the same genes. A pseudobulk is the arithmetic mean expression over the cells assigned to a cell type. Writing *g* for the generated target, *t* for the real target, *c* for the real source and 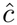 for the source of the prediction, all at pseudobulk level, eight metrics are reported per setting. The real change is always *t* − *c*, and the predicted change is 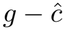. In the one-step setting, 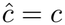. In the rollout setting, 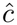 is the model’s own generated population at the preceding stage, so the predicted change is the change made by the last step of the chain:

- `perCT_delta`, the per-cell-type Pearson correlation between 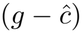 and (*t* − *c*) over the 50 DEGs;
- `perCT_logFC`, the same on log_2_ fold changes, 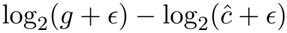 for the prediction and log_2_(*t* + *ϵ*) − log_2_(*c* + *ϵ*) for the real data, with *ϵ* = 0.01;
- `pop_delta` and `pop_logFC`, the same two quantities on whole-population means without a cell-type split;
- `profile_r`, the per-cell-type Pearson correlation between generated and real target pseudobulks over all 1,925 genes, which measures fidelity rather than change;
- `profile_r2`, the per-cell-type coefficient of determination against the real target pseudobulk, which is unbounded below and therefore sensitive to scale errors that Pearson correlation does not detect;
- `prop_corr`, the Pearson correlation between generated and real cell-type proportions at that target;
- `CT_coverage`, the number of cell types the model produced with at least 30 cells, divided by the total number of cell types present in the real target.

For both settings, *c* is the pseudobulk of the full real source population at that stage, not the subsampled input cells of any particular method, so every method is measured against the same real change, whatever its own source sampling. In the rollout setting, a cell type enters the per-cell-type change metrics only if the generated preceding stage contains at least 30 cells of that type. The other four metrics take no reference and are evaluated directly on the predictions. For log fold-change metrics, negative values are clipped to 0 inside the logarithm. The `CT_coverage` denominator carries no cell-count filter, because applying the same threshold to the real population would let the ratio exceed 1 whenever the real target is smaller than the 2,500-cell prediction.

A cell type enters the per-cell-type metrics if it has at least 30 cells in the real target population and the model generates at least 30 cells of that type, so that pseudobulk profiles are estimated reliably. Different methods are therefore evaluated on different sets of cell types, depending on which cell types they generate. Cell types that the model failed to produce still enter the composition metrics as zero, and these metrics are computed over every cell type present in the real target, so all models are scored on the same set. Target cell types absent from the source, 23 of the 141 (target, cell type) combinations across the six mouse pairs, are retained in the profile metrics but excluded from the change metrics, which have no source expression to subtract. The change and profile metrics are therefore averaged over different numbers of cell types by construction.

Together, these metrics measure the fidelity and temporal dynamics of generated expression per cell type, as well as cell-type proportions. The population delta and log fold change reflect the combined effect of per-cell-type expression changes and cell-type proportion changes.

#### Task 3, cell-type specificity

Task 3 uses the mouse E12.5 to E13.5 interval, with E13.5 held out from training, and asks whether the predicted change is placed in the correct cell types. It is scored on the full set of genes that change at this step.

The starting population is a balanced pool of 1,000 cells per cell type at E12.5, over 12 curated cell types spanning CNS, neural crest, surface ectoderm, limb and skeletal mesoderm, splanchnic mesoderm, endothelium and amniochorionic mesoderm. Cell counts are equalized because every metric here is computed from a pseudobulk mean per (cell type, stage), whose sampling error falls as the inverse square root of the cell count. Two of the four metrics compare across cell types, and drawing cells at their natural abundance would give each cell type a different noise level and let the rarest ones dominate that comparison.

The gene set is the union over the 12 cell types of each cell type’s own E12.5 to E13.5 DEGs. A gene is a DEG for a cell type if a one-way ANOVA over the five stages from E9.5 to E13.5, on three pseudo-replicates per stage formed from disjoint random cell subsets, is significant at a Benjamini–Hochberg false discovery rate below 0.05; its absolute E12.5 to E13.5 change is at least 0.20; and it is detected in at least 10% of that cell type’s cells at E12.5 or E13.5. The union gives 456 genes. Every gene is scored in every cell type, so genes that change in one cell type but not another test specificity directly.

Writing *d*_*r*_ and *d*_*g*_ for the real and generated E12.5 to E13.5 differences in pseudobulk expression, in log-normalized units, over the 12 cell types and the selected genes, four metrics are reported:

- `step_dir`, the fraction of (gene, cell type) entries with |*d*_*r*_|≥ 0.20 for which sign(*d*_*g*_) = sign(*d*_*r*_). The real changes are not sign-balanced, with 58.5% of the 1,255 scored entries being decreases, so a constant-sign predictor reaches 0.585 rather than 0.5;
- `step_r`, the per-cell-type Pearson correlation between *d*_*g*_ and *d*_*r*_ across genes, averaged over the 12 cell types;
- `step_CT_corr`, the per-gene Pearson correlation between *d*_*g*_ and *d*_*r*_ across the 12 cell types, reported as the median over the 456 genes;
- `step_top1_CT`, the fraction of the 456 genes whose largest absolute change occurs in the correct cell type.

The change metrics here subtract the pseudobulk of the 1,000-cells-per-type starting sample from which every method is propagated, not the full E12.5 population as in Tasks 1 and 2.

#### Task 4, non-linear dynamics

Task 4 asks whether the model captures genes whose trajectories are non-monotone over E9.5 to E13.5 and therefore cannot be produced by extrapolating a model that is linear in time. It uses the panel, source, cell types and scoring of Task 3 and differs only in the gene set. Of the 456 genes, 82 are non-monotone in the cell type in which they change most. A gene qualifies if its five-stage profile turns at one of the three interior stages, E10.5, E11.5 or E12.5, rather than at an endpoint, and if both arms of the turn exceed 0.30. For a peak, the gene must rise by at least 0.30 from E9.5 to the peak and fall by at least 0.30 from the peak to E13.5, and correspondingly for a dip. The same ordering must hold in each of the three pseudo-replicates, so a turn produced by one noisy stage mean does not qualify.

Two metrics are reported, `nl_step_r` and `nl_step_dir`, which are `step_r` and `step_dir` recomputed on this subset. Of the 226 entries scored by `nl_step_dir`, 73.0% are decreases, so its constant-sign level is 0.730. The two tasks are scored separately because the monotone majority dominates the full gene set, so performance on Task 3 does not constrain performance on Task 4.

#### Tasks 5 and 6, mouse and zebrafish cell-type transition

Tasks 5 and 6 compare the source-to-target cell-type transition map implied by the model with the OT coupling, in mouse and zebrafish respectively. The reference is a row-normalized crosstab of source cell type against target cell type over the cells coupled by OT, giving for each source cell type its distribution over target fates. The model matrix is the row-normalized crosstab of the test-set source cell type, known from the real source cells, against the assigned cell type of that cell’s prediction at the target stage. Four metrics are reported per setting:

- `ctmap_row_r`, the per-source-cell-type Pearson correlation between the model’s row and the OT row, clipped below at 0 and averaged over source cell types, each weighted by its number of coupled cells. Abundant source cell types therefore count proportionally more than rare ones. Because the weight comes from the coupling rather than from the model’s output, a source cell type the model never produced scores 0 at full weight instead of being skipped, so coverage enters the metric;
- `ctmap_top1`, the same weighted sum over source cell types whose arg-max target fate matches the OT arg-max;
- `offdiag_row_r` and `offdiag_top1`, the same quantities recomputed after deleting each source cell type’s own column from both distributions and renormalizing. These score fate transitions separately from the same-cell-type mass that dominates the coupling. A row enters the off-diagonal metrics if at least four target cell types remain after the diagonal is removed, and a stage pair enters if at least four rows are scored.

#### Task 7, language-based cell generation

Task 7 measures whether the model has learned a map from cell-type text embedding to expression change. A source population is transported to E8.5a with the cell-type slot, a frozen language-model embedding of a cell-type name, forced in turn to each of several target fates. Source cells are held fixed across forced fates, so any difference between generated populations is attributable to the condition text alone. We then measure how well the generated expression matches each commanded fate.

The design is anchored on two E8.5a cell types held out from training, hindbrain and first heart field, so every forced generation of an anchor is zero-shot. For each anchor, a ladder of source populations is built by stepping back through its lineage, from the immediate progenitor at E8.0 through successively earlier and less committed progenitors to pluripotent epiblast at E5.5. At each rung, the anchor is compared with the other descendants of that same progenitor, which are the fates the source could still have become. The comparison therefore involves fewer alternative fates as the source approaches the target. At the closest rung, the anchor is separated from a single sibling fate, and at the most distal rung from all eight alternatives.

For hindbrain, the rungs are rostral neuroectoderm at E8.0, against forebrain/midbrain alone; epiblast at E7.25 and E6.5, against forebrain/midbrain and spinal cord; and epiblast at E6.25 and E5.5, against all eight other fates. For first heart field, the rungs are splanchnic mesoderm at E8.0, against second heart field alone; nascent mesoderm at E7.25 and E7.0, against second heart field and paraxial mesoderm B; and epiblast at E6.25 and E5.5, against all eight other fates. This gives 21 anchor-versus-other pairs for each anchor, 42 in total.

The nine target fates are hindbrain, forebrain/midbrain, spinal cord, first heart field, second heart field, paraxial mesoderm B, primitive erythroid cells, endothelium and gut. Scoring is done in a marker space built from the fates in each comparison. For each such fate, the top 20 genes most specific to it at real E8.5a are taken, defined by the fate centroid minus the cell-weighted mean of the other fates in the comparison, and their union forms the marker set.

The two assignment metrics are additionally self-standardized. For each gene, the mean and standard deviation are taken over the fates being compared, using the real fate centroids on the real side and the generated per-fate means on the generated side, and each side is standardized by its own statistics. Cells are then compared against the standardized real centroids. Because the reference is the real centroids, a model that produces two distinct populations is not rewarded unless they resemble the commanded fates. Three metrics are reported:

- `steer_multiclass` measures how often generated cells are classified as the commanded cell type. It uses the union of each fate’s top 20 markers over all nine fates, 125 unique genes. Each generated cell is assigned to the nearest of the nine standardized real fate centroids by cosine similarity, and the metric is the fraction of cells landing on the commanded fate, averaged over the nine fates. It is computed at the E5.5 epiblast rung, with one datapoint per fate. Chance is 1/9 and the real-cell ceiling is 0.88.
- `steer_pairwise` measures pairwise classification accuracy across progenitor stages. It uses the same marker construction restricted to the fates reachable from that rung’s source, ranked by the absolute difference between the two compared fates’ standardized centroid values and capped at 30 genes. Cells are projected onto the line joining the two standardized real centroids about its midpoint, and accuracy is half the sum of the fraction of forced-A cells on A’s side and the fraction of forced-B cells on B’s side. It is averaged over all 42 anchor-versus-other pairs, with one datapoint per pair. Chance is 0.5 and the real-cell ceiling is 0.92.
- `steer_marker_corr` measures the similarity of generated and real cells at pseudobulk resolution. It uses, for each fate, the top 20 markers of that fate. For each marker, it takes the Pearson correlation across the nine cell types between the gene’s profile over the real fate centroids and its profile over the generated per-fate means, and averages over the 20 genes. The correlation is taken across cell types rather than across genes, so it measures whether each marker is high in the correct fates and low in the others. Genes constant across fates on either side have an undefined correlation and are excluded. It is computed at the E5.5 epiblast rung, with one datapoint per fate. Chance is 0. In Figures S4E and S8E, the bar is the mean over the five fates hindbrain, forebrain/midbrain, spinal cord, first heart field and second heart field.

### Published and baseline methods

To evaluate Devo, we ran widely used perturbation-prediction and text-to-expression models and designed simple baselines for each task. These methods differ in output resolution (single cell or bulk) and input (source expression, text or time alone), so not every method applies to every task or metric. A method admits a rollout arm if it takes source expression as input and can therefore consume its own output; text-to-cell generators take text only. For each method, we describe what it emits, at what resolution, whether it admits one-step and rollout arms, and which metric families it cannot fill. The next three paragraphs give the rules shared by the baselines, and each baseline named in them is defined in its own paragraph below.

Cell-emitting baselines are matched to the model’s cell count wherever their construction allows: 2,500 cells in Tasks 1, 2, 5 and 6, and 12,000 cells in Tasks 3 and 4, with 1,000 per source cell type. Devo, CellFlow, STATE and Linear bulk (single-cell emission) write one cell per row of the 2,500-cell test set. The test set is filled by drawing from each stage’s real population with replacement, so it holds 2,500 rows at every stage, including stages with fewer distinct cells. Linear sc emits one cell per sampled trajectory, with 2,500 drawn from a pool of 40,000. Resample and 1-NN (single cell) emit one cell per real target cell, capped at 2,500. They therefore emit only as many cells as the target contains, 331 at E5.25 and 2,075 at E6.75, against 2,500 for every other method. A pseudobulk over fewer distinct cells is noisier, which attenuates the correlations that these metrics are built from, so these two baselines are scored at a small disadvantage at the two smallest mouse targets.

Each baseline draws on the full population of the relevant stage, with the held-out cell types removed. The bulk baselines average that whole population, while the cell-level baselines draw a subsample from it, so the pool is the same and only the number of emitted cells differs.

In Tasks 1 and 2, to give each baseline its best performance, retrieval resolution is matched to metric resolution. Resample, 1-NN and Linear bulk are composites whose per-cell-type metrics derive from a draw or fit keyed on the target’s cell type, and whose population metrics derive from a composition-blind whole-stage draw. For all cell-emitting baselines, the per-cell-type and proportion metrics in Tasks 1 and 2 use the PCA and *k*-NN cell-type assignment described above, and any cell-type label used internally by the method, such as a retrieval key or fit group, is discarded before scoring. Tasks 3 and 4 instead use the retrieval key or fit group to group cells, without reassignment. Every baseline whose construction includes a random draw is emitted three times with independently seeded draws, and its metric is the mean over the three. This applies to both halves of each composite baseline. In Tasks 3 and 4, the three repeats are kept as individual datapoints rather than averaged, because the seed is the only replicate available there.

#### Copy

Copy returns the test-set source cells unchanged, so row *i* of the prediction is row *i* of the source. In the rollout setting, the chain-start cells are carried forward unchanged. Cell types are reassigned by PCA and *k*-NN with the real target cells as reference, so the same cell can be assigned to a different cell type even though its expression is unchanged. Consequently, the per-cell-type delta and log fold change in Tasks 1 and 2 are not zero, and the transition maps in Tasks 5 and 6 have non-zero off-diagonal values. In Tasks 3 and 4, target cells are grouped by source cell type, so the change for Copy is zero.

#### Resample

Resample draws source cells with replacement. In Tasks 1, 2, 5 and 6, for the per-cell-type metrics, we sample 2,500 cells from the target stage so that cell-type proportions match the target, and replace each with a source cell of the corresponding cell type. For the population metrics, cells are drawn composition-blind from the whole source population. The sampled cells are assigned to target-stage cell types by PCA and *k*-NN rather than keeping the label of the cell type they were drawn from. In Tasks 3 and 4, the prediction for each cell type is the pseudobulk of 1,000 real E12.5 cells of that cell type, without reassignment. In these tasks, Resample differs from Copy only by sampling noise. Copy carries the seed cells forward, so its change is exactly zero, whereas Resample compares independent 1,000-cell draws.

#### Mean

Mean is the pseudobulk averaged over training timepoints, taken per cell type using real cell-type labels for the per-cell-type metrics and pooled for the population metrics in Tasks 1 and 2. For Tasks 3 and 4, the per-cell-type mean over E9.5 to E12.5 is used. The pseudobulk at each training timepoint is the average of all cells in each cell group, without subsampling. Mean emits no cells, so the composition metrics are undefined for it.

#### 1-NN

1-NN retrieves cells keyed on the target condition, in two forms. 1-NN (bulk) takes the pseudobulk of the nearest training condition: the (stage, cell type) pseudobulk for the per-cell-type metrics and the pooled pseudobulk at the nearest training timepoint for the population metrics. 1-NN (single cell) is the cell-level counterpart: for each real target cell of type *c*, it draws a real cell of type *c* from the nearest training stage. It applies the same target composition reweighting as Resample, but Resample draws only from the source stage, whereas 1-NN (single cell) can draw from later stages. When the required cell type is one of the three held out of training, both forms substitute the nearest remaining cell type by cosine similarity of cell-type text embeddings, so each still emits a prediction. The same rule is used in Task 7, where the fallback is the nearest known fate. In Task 7, the retrieval pool is the source stage of each ladder rung rather than a fixed stage, so the same forced fate retrieves a different population from E5.5 than from E8.0, and the baseline is source-dependent in the same way as the model.

1-NN (bulk) reports no change metric in Tasks 1 and 2. At four of the six mouse targets and three of the five zebrafish targets, the nearest training timepoint is the source timepoint. The prediction is then the source pseudobulk itself, the predicted change is identically zero, and its correlation with the real change is undefined. Averaging only the remaining targets would report a selection of the easiest pairs rather than a score, so the change and fold-change columns are left empty. Its profile correlations compare the predicted profile with the real target directly and need no subtraction, so they are reported. In Tasks 3 and 4, the nearest training timepoint is again the source, and the value for 1-NN (bulk) is the sampling difference between the full E12.5 population and the 1,000-cell starting sample used by every method. It is reported as a noise reference rather than as retrieval quality. In these tasks, 1-NN (single cell) is identical to Resample.

#### Linear sc

Linear sc fits a per-gene least-squares line of expression against the developmental coordinate *u* for each sampled trajectory and emits one cell per trajectory at the test timepoint. In Tasks 1, 2, 5 and 6, the line is fitted on two adjacent training timepoints, one preceding and one following the test stage if available, or on two stages on one side if the test stage is the last in the trajectory. In Tasks 3 and 4, the trajectory is the cell’s own OT-traced history over E9.5 to E12.5, extrapolated one step. For this purpose, the E9.5 to E10.5 to E11.5 to E12.5 couplings were re-solved with the settings used for the training data while force-including all 12,000 starting cells at E12.5.

#### Linear bulk

Linear bulk uses the same least-squares fit on pseudobulks rather than single cells. A per-cell-type fit based on real cell-type labels supplies the per-cell-type metrics, and a pooled fit supplies the population metrics. It is reported in two forms that share the fit and differ in how the prediction is emitted and scored. Linear bulk (bulk-scored) evaluates the fit at the test timepoint and is compared directly with the real pseudobulk, with cell-type labels known by construction. Linear bulk (single-cell emission) converts the same fit into single cells, so that it passes through the same cell-level scorer as the generative methods. Writing *Y*_*c*_(*t*) for the pseudobulk of cell type *c* at training day *t*, the per-gene fit over the training days *T*_*c*_ used for that target is the ordinary least-squares line

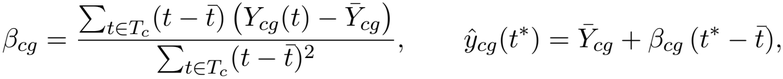

with *t*^∗^ the target day, 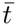 the mean of *T*_*c*_ and 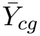 the mean of gene *g* over those days. The bulk-scored form reports *ŷ*_*c*_(*t*^∗^) directly. The single-cell form takes the fitted change between source and target,

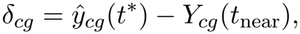

where *t*_near_ is the training day closest to the source day, and adds it to every source cell of that type, 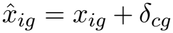 for each source cell *i* of type *c*. The shift is constant within a cell type, so each emitted cell keeps the within-type variation of the real source cell it was built from and gains only the population-level change predicted by the fit. This baseline can move a population, but it cannot create or remove within-type heterogeneity, change which cell types are present, or let two cells of the same type diverge. These are properties that a generative model must supply itself. The regressor is the developmental day of the stage.

#### CellFlow and STATE

CellFlow and STATE are two published frameworks for predicting perturbation responses. Both take a source cell population and a condition and emit a target population, so both run in the one-step and rollout settings. We retrained both on the same timepoints as Devo, in the same 1,925-gene log-normalized space, with the number of transitions balanced across species so that no species dominates the gradient. The three mouse cell types held out from Devo’s training were also removed from the target side of every training pair, so neither framework is asked to reproduce a cell type that Devo did not see. Both were trained on all ordered stage pairs (*i, j*) with *j* > *i*, the stage pairs from which Devo also samples. The condition is the target stage, encoded by the cross-species developmental coordinate *u* that Devo receives. Each framework was trained with three seeds. For each framework, the training length that we report was chosen on the benchmark tasks, as stated below.

CellFlow was trained as optimal-transport flow matching (solver `otfm`). Its condition comprises four covariates, the target time *u* and three binary species indicators, embedded jointly to 256 dimensions. Source and target populations are paired by a split covariate that identifies the species and source frame, which tells the solver which control population each target is matched to. Training ran for 300,000 iterations at batch size 1,024, and a checkpoint was saved every 60,000 iterations. We report the checkpoint at 180,000 iterations, which had the highest one-step accuracy on the benchmark tasks; the final checkpoint was less accurate under rollout. CellFlow was run in three output spaces, which differ only in the representation in which the flow is learned and in network width. In gene space, the flow acts directly on the 1,925 genes with 1,024-unit hidden and decoder layers. In PCA space, genes are standardized and reduced to 100 principal components, the flow acts on these with 512-unit layers, and predictions are returned to gene space by inverting the projection and standardization and clipping negative values to zero. In VAE space, a variational autoencoder is first trained on the standardized genes for 15,000 Adam steps at batch size 1,024, with a 64-dimensional latent space, encoder widths of 512 and 256, decoder widths of 256 and 512 and a KL weight of 10^−3^. The flow then acts on the 64-dimensional posterior mean with 512-unit layers, and predictions are decoded and clipped in the same way. In both latent spaces, the predictions of a model are decoded with the projection or the autoencoder that was fitted in the training run of that model. The three spaces test whether the difficulty lies in the transport or in the dimensionality of the space in which it is solved. At inference, the source population is supplied as control cells carrying the target time and species, and the flow is integrated over its full length by the adaptive ODE solver of CellFlow, with a limit of 4,096 steps and an error raised if the solve does not finish.

STATE was trained with `state tx train` on cell sets of 256, at batch size 32, for 48,000 steps, the training length with the highest accuracy on most benchmark tasks among those compared. It was run in two variants that differ in the space in which the transformer predicts. In the expression variant, the model reads and writes the 1,925-gene vector directly, and the gene decoder is not trained because the representation is already gene space. In the ST+SE variant, cells are first embedded with the released State Embedding model, the transformer predicts in that embedding space, and a decoder back to genes is trained jointly under a loss that combines maximum mean discrepancy in embedding space with the same discrepancy in gene space at weight 0.1, as described in the STATE paper. STATE’s condition interface expects one fixed-length feature vector per perturbation label and is designed for discrete perturbations. Because our condition is continuous developmental time, we supplied a feature file in which stage *u* is represented by the five-dimensional vector [*u*, sin *u*, cos *u*, sin 2*u*, cos 2*u*], with control cells assigned the zero vector. Because *u* lies in [0, 1], the harmonic terms complete less than one period and do not encode periodicity. They act as a smooth non-linear basis that keeps adjacent stages close in feature space while giving the network more than a single linear coordinate. At inference, the source cells are supplied as the control set for the target condition. All three CellFlow output spaces and both STATE variants are reported.

#### Text-to-cell generators

C2S (zero-shot) and InstructCell are text-to-cell generators prompted with the target cell type and day. They are oracle-conditioned, receiving the label that Devo never sees at inference, and are therefore an upper reference for the classifier rather than a comparison at equal information. They have no source cell, so the transition tasks are undefined for them, and their composition metrics reflect an input rather than a prediction.

#### Data ceiling

The data ceiling scores 2,500 real target cells as a prediction. It gives the maximum attainable by any 2,500-cell method, because the residual error is the sampling noise of estimating the target pseudobulk from 2,500 cells.

#### Metric coverage

Not every method is defined on every metric, and a blank entry is absent by construction rather than missing. Two properties of a method decide which metrics it can fill.

The first is whether it emits single cells. Mean, 1-NN (bulk) and Linear bulk (bulk-scored) do not. They predict directly at a known cell type, so they fill the per-cell-type metrics (`perCT_delta`, `perCT_logFC`, `profile_r` and `profile_r2`) and the population metrics (`pop_delta` and `pop_logFC`), but not the composition metrics (`prop_corr` and `CT_coverage`), because a method whose output is already organized by cell type predicts no cell-type distribution. The text generators emit cells but are given the target cell type, so their composition metrics would report an input rather than a prediction and are left blank. Copy, Resample, 1-NN (single cell), Linear sc, Linear bulk (single-cell emission), CellFlow, STATE and the data ceiling emit cells whose labels are assigned by the classifier, and fill all four families. This also means that the per-cell-type metrics do not denote the same measurement across methods. A bulk method reaches them by predicting at a given cell type, whereas a cell-emitting method reaches them by generating cells that the classifier must then assign.

The second is whether a method admits a rollout arm, as defined above. Only Copy, CellFlow and STATE do, so the rollout metrics of Tasks 1, 2, 5 and 6 are filled by these three and are blank for every other baseline.

By task, Copy, CellFlow and both variants of STATE are defined on Tasks 1–6, with rollout on Tasks 1, 2, 5 and 6. Resample is one-step only, on Tasks 1–4, and 1-NN (single cell) is one-step only, on Tasks 1 and 2. Mean, 1-NN (bulk) and Linear bulk (bulk-scored) are one-step only, on Tasks 1–4. Linear sc and Linear bulk (single-cell emission) are one-step only, on Tasks 1–6. The text generators are mouse-only and have no source cell, so they are defined on Tasks 1, 3, 4 and 7 and not on the zebrafish tasks. The data ceiling is computed for Tasks 1–4 and 7 and is given in the panel titles of Figures S2 and S4; Tasks 5 and 6 have none. Tasks 5 and 6 additionally require a cell-level prediction row-aligned to the test-set source, so only Copy, Linear sc and Linear bulk (single-cell emission) appear there among the baselines. Task 7 requires forced-fate generation from a shared source, which the text generators, both forms of 1-NN and the data ceiling satisfy. 1-NN (bulk) carries only the bulk-resolution marker correlation, whereas the other methods apply to the two cell-resolution scores.

### Ablations

Seventeen ablation arms and a control isolate the contribution of individual components (Figures S7 and S8). Every run is trained from scratch on the same data with the same held-out cell-type filter, for 30,000 steps with the same three seeds, and is scored through the same pipeline. Each arm changes one factor relative to the control, with two exceptions. Dropout with source dropout combines two factors. The latent arm adds the learned latent space (*Latent space*) to the stage and *u* dropout recipe and is the model reported as Devo in the main figures. Each run is evaluated in its deployed condition mode.

The control carries the frozen language-model stage text with no dropout of either stage branch. Stage and *u* dropout is the deployed recipe; it drops the stage text with probability 0.3 and, independently, the *u* branch with probability 0.3, never both. Source dropout on labeled trajectories replaces the source frame with a null-source token with probability 0.5 on trajectories that carry a real cell-type label, and dropout with source dropout combines it with the deployed stage dropout.

No stage text removes the text branch entirely, so stage is carried by *u* alone. Stage one-hot, species one-hot and cell-type label one-hot each replace one frozen language-model embedding table with a one-hot code, preserving identity while removing semantic geometry. No *u* removes the scalar developmental-unit branch, and no Δ*u* trains without the signed temporal interval, so the interval must be recovered from the two absolute stage tokens.

No moment sets the weight of the per-gene moment-matching loss to zero. Legacy source conditioning replaces the four-token layout, in which the source cell has its own token, with an earlier design in which the source embedding is concatenated to the target token. Scheduled sampling with re-prediction re-predicts each pair’s source from an earlier frame during training, exposing the model to its own output while keeping random stage pairing.

ZINB loss retrains on raw counts with an additional zero-inflated negative binomial loss that learns per-gene dispersion and dropout, while the flow target remains log-normalized. ZINB mean emission is the same checkpoint evaluated by returning the dense negative binomial mean instead of the flow output, renormalized so that library size cancels. The zero-inflated negative binomial is a standard model for single-cell counts, and these two arms test whether emitting counts under it is preferable to the flow’s continuous output.

Diffusion replaces conditional flow matching with an epsilon-prediction denoising model sampled by DDIM. No OT coupling permutes target cells within each minibatch at load time, so the same cells are seen but the source-to-target pairing is destroyed.

### Training on the other systems

The models of Figures 3–6 are described with each system: the organoid, glioblastoma and autism analyses under *Organoid benchmark, Glioblastoma organoids* and *Autism spectrum disorder effect in mouse cortex* ; the morphogen screen under *Morphogen screen*; the zebrafish knockout atlas under *Zebrafish knockout atlas*; and the spatial datasets under *Spatial Devo: model and training*. These models were trained from random initialization, except the glioblastoma model and the mouse cortex models, which were initialized from the embryo-trained model as described in their sections.

### Organoid benchmark

#### Cross-validation over studies

The organoid atlas holds 24 studies. Twenty studies (13 of brain organoids and 7 of intestinal, lung or pancreatic organoids) were assigned to five folds, and four brain studies were used for training only. For each fold, one model was trained on the studies of the other four folds together with the four training-only studies, so that every evaluated study was predicted by a model that had not been trained on it.

#### Models

Devo, STATE and CellFlow were trained on organoid data only, from random initialization (“from scratch”). Devo was trained in latent space. The zero-shot models of Figure S9C are the embryo-trained models of Figure 2, applied without any organoid training. Each model was also initialized from its embryo-trained counterpart and then trained on the same folds. This initialization did not improve the predictions. The correlation of the one-step change within cell types (defined under *Measures and aggregation*) was 0.49 with this initialization against 0.55 with random initialization for Devo, 0.53 against 0.54 for STATE, and 0.37 against 0.40 for CellFlow (means over the 20 held-out studies; not shown in a figure). Each trained model was evaluated at one saved step, chosen by the same rule for all models. The rule was applied to each of the four measures (one-step and rollout, each within cell types and over the population; *Measures and aggregation*). For a measure, the best step is the one with the highest mean over the 20 studies. A step is accepted if its mean paired difference to the best step over the 20 studies is within one paired standard error, and the earliest accepted step is the choice of that measure. The step chosen by most measures was used, with ties resolved toward the later step. This gave step 32,000 for Devo, 24,000 for STATE and 90,000 for CellFlow. The rule uses the scores of the held-out studies, so the step was not selected independently of the reported scores; the same rule was applied to the three models.

#### Baselines

The Linear baseline fits, for each gene, a linear trend of expression against culture day on the training studies and applies it to the source cells. For one-step prediction, the fit uses all training transitions whose two endpoints lie within 15 days of the endpoints of the target transition. A fit per cell type is used for the per-cell-type measure and a pooled fit for the population measure. The Copy baseline returns the source cells unchanged, so its population change under rollout is zero by definition.

#### Measures and aggregation

The measure is the Pearson correlation between the predicted and the measured change in expression, computed within each cell type or over all cells of a day as in the embryo benchmark (*Benchmark tasks and metrics*). One-step prediction starts from the real cells of the preceding measured day. Rollout, in which the model is applied repeatedly to its own output, starts from the first measured day of the study. A study value is the mean over its units (study × target day × cell type, or study × target day). Bars show the mean of the study values and error bars the s.e.m. over studies (*n* = 20; 13 brain and 7 non-brain studies in Figure S9C).

#### Cell-type composition

The composition panel shows the study of Uzquiano et al. [15], predicted by rollout from its first measured day (day 23) with the model of the fold in which this study is held out. Each generated cell was assigned the majority cell type of its 15 nearest real cells, as in the scorer. Fractions are means over the three training seeds (12 days from day 35 to day 192, 14 cell types).

#### Atlas embedding

The atlases of brain, lung, pancreas and intestine organoids were concatenated, and 100,000 cells were drawn at random. A UMAP was computed on these cells with Scanpy (principal component analysis, neighbor graph and UMAP at default settings). Culture days above 200 are shown as 200.

### Glioblastoma organoids

#### Prediction

For each of three patients with samples at week 2 and week 24 (8165C, 8165PV and 8167) [3], the real week-2 cells (day 14) were predicted to day 168 under the healthy condition by a model trained on healthy organoids only. This model is the gene-space model with stage and *u* dropout. It was initialized from the embryo-trained model and trained further on a mixture of 80% pairs from 15 studies of healthy brain organoids and 20% embryo pairs of the three species in equal parts; step 40,000 and three training seeds were used. The predicted change is the mean of the generated cells minus the mean of the source cells, averaged over the three seeds. The real change is the population mean at week 24 minus that at week 2. The linear baseline applies the linear trend of healthy organoids to the same week-2 cells. Of three variants of this baseline, the one with the highest correlation on the 50 genes that change most in each patient is shown. This choice uses the measured change of the tumors and therefore favors the baseline.

#### Genes

Genes were selected on real data only, as those that change consistently in the three patients: DESeq2 with the design ∼ patient + time, adjusted *P* < 0.05, within the gene panel (61 genes).

#### Cell-state programs

Programs are the meta-modules of Neftel et al. [8], restricted to the gene panel: cycling (G1/S and G2/M, 51 genes), MES1 (27 genes) and AC-like (18 genes). The score of a program is the mean log expression of its genes. Healthy organoids are represented by the sample means of eight brain studies at days 10–21 (10 samples) and days 147–192 (7 samples). Error bars show the s.e.m. over patients or over healthy samples.

### Autism spectrum disorder effect in mouse cortex

#### Predicted effect of the ASD token

The predicted effect of the ASD token is the change that the token causes in the prediction from a fixed set of cells. Predictions were generated twice from the same wild-type mouse cells of a stage with identical sampling noise, once with the ASD token and once with the healthy token as the target condition. The predicted effect is the difference between the two mean outputs, for each of three training seeds. The mock token was trained on control-to-control pairs of the human ASD organoid study, and the SCZ and PTHS tokens were trained on human schizophrenia and Pitt–Hopkins organoids. Their effects were computed in the same way. Each token model was the gene-space model with stage and *u* dropout, initialized from the embryo-trained model at step 30,000 and trained further at a learning rate of 10^−5^ on a mixture of equal parts of two kinds of pairs: time pairs of wild-type mouse cortex, and human organoid pairs in which a control cell is the source and a knockout cell at organoid day 120 is the target, labeled with the disease condition “Autism spectrum disorder”. The mouse entry of the token is a copy of the human entry, so the token is shared between species. No mutant mouse cell entered training. The mock, SCZ and PTHS models were trained in the same way with their own human pairs in place of the ASD pairs. Three seeds were trained for each model. Each token model was trained for 20,000 further steps, and the checkpoint at step 50,000 was used. The measured mouse effect of a genotype is its DESeq2 log_2_ fold change against wild type at that stage. The organoid effect is the DESeq2 log_2_ fold change of the human knockout lanes against the control cells of the same lanes.

#### Tested genes and comparisons

The tested genes of a stage are the panel genes with adjusted *P* < 0.05 in at least two of the 11 mouse genotypes at that stage (208 genes at E14.5, 260 at P4 and 33 at P14). In Figure 3F the measured effect is the mean over the 11 genotypes and each predicted effect is *z*-scored over the tested genes. In Figure 3G the correlation is taken over the tested genes between the effect of each genotype and the mean token effect over seeds (*n* = 11 genotypes).

#### Developmental delay of the mutants

Developmental delay was measured in excitatory neurons as a shift along a developmental axis. The developmental axis of an interval is the change of wild-type animals over the interval that ends at the scored stage, on the 300 panel genes with the largest absolute DESeq2 statistic for wild type over that interval. The position of an expression profile is its projection on this axis, in fractions of the interval. The shift of a genotype is the mean position of its animals minus the mean position of the wild-type animals. The predicted shift uses animals predicted from the E14.5 cells of each mutant or wild-type animal by a model trained on wild-type mice only, so that the mutant and the wild-type positions are both predictions. This model was initialized from the embryo-trained gene-space model at step 30,000 and trained further, at a learning rate of 10^−5^ and with stage and *u* dropout, on time pairs of wild-type mouse cortex only (E14.5, P4 and P14), without embryo pairs; step 50,000 and three training seeds were used. Linear adds the wild-type change to the E14.5 cells of each animal. Each bar holds 11 genotypes.

#### Differentiation axis (Figure 3I, Figure S9D)

The radial glia-to-neuron axis is the mean expression of wild-type cortical-plate neurons minus that of wild-type radial glia at E14.5, and the same vector is used at all stages. For each effect, we report its Pearson correlation with the axis over the tested genes of the stage. A negative value indicates a shift toward the progenitor end. Bars show the mean and error bars the s.e.m. over the 11 genotypes (measured mouse effect) or over the three training seeds (tokens). The organoid effect is a single value.

#### Gene-set enrichment (Figure 3H)

Genes were ranked by the predicted effect of the ASD token at E14.5 (mean of three seeds) and tested by preranked gene-set enrichment analysis (gseapy; GO Biological Process 2023; set size 15–500; 1,000 permutations). The four sets with the lowest and the four with the highest normalized enrichment score are shown, after removal of kidney and renal development sets. No set reached FDR < 0.05 (smallest FDR 0.22).

### Morphogen screen

#### Data

We used a combinatorial morphogen screen in induced neurons derived from human iPSCs [6] (GEO accession GSE249572). Neurons were induced by NGN2 (excitatory, iGlut) or ASCL1 (inhibitory, iGABA). Cells were profiled on five plates, three with NGN2 and two with ASCL1. The screen contained 711,338 cells and 206 conditions (cocktails). Each cocktail is a combination of doses of BMP4, CHIR, FGF8, RA, SHH and XAV. The dose levels in the condition labels were: BMP4 0, 5, 15 and 50 ng/ml; CHIR 0, 0.2, 0.7, 1.5 and 3.0 *μ*M; FGF8 0, 10, 50, 100 and 250 ng/ml; RA 0, 1, 10, 100 and 1,000 nM; SHH 0, 15, 50, 150 and 500 ng/ml; XAV 0, 0.2, 1 and 5 *μ*M (units from table S1 of the original study [6]). The control is the cocktail with all doses at 0. A factor was counted as present when its dose was above 0. One NGN2 plate has no control cells and was excluded. The remaining four plates hold 631,774 cells and 154 cocktails, including the control and 21 single-factor cocktails. We used the cells that passed the quality control of the original study [6] and applied no further cell filter.

#### Gene panel and normalization

Expression was restricted to the 1,925 genes of the Devo panel and 55 marker genes of the screen that this panel lacks. Counts were normalized to 10,000 per cell over the 1,925 panel genes and log(1 + *x*)-transformed.

#### Wells

The unit of evaluation is a well, defined as one cocktail on one plate. A well was scored only if it held at least 40 cells and all of its single-factor components were measured on the same plate, so that the Additive baseline (see *Additive*) is defined.

#### Deployed split

The control and all single-factor cocktails were placed in training. The 16 cocktails that combine only SHH and FGF8 were excluded from training. The remaining training slots, up to 55 training cocktails in total, were filled with multi-factor cocktails. These were allocated across SHH-dose strata by largest remainder and drawn with a fixed seed, over the 154 cocktails on the kept plates. This gave 55 training cocktails (control, 21 single factors and 33 combinations) and 99 held-out cocktails. The held-out cocktails form 162 scored wells. A held-out cocktail was assigned to the “new doses” group when some training cocktail had exactly the same set of present factors at other doses (122 wells), and to the “new combo” group otherwise (40 wells).

#### Cross-validation over factor sets

The 132 multi-factor cocktails on the kept plates fall into 20 factor sets, where a factor set is the set of factors present in a cocktail. The sets were assigned to five folds by a seeded random-restart search (400 restarts, seed 0). The search balanced, in decreasing weight, the number of scorable wells per fold, the number of FGF8-containing wells per fold, and the number of wells per fold that contain each factor. It also penalized folds in which a factor had no well. A set was never split across folds. In fold *k*, training contained the control, all 21 single-factor cocktails and every multi-factor cocktail whose set was not in fold *k*. The cocktails of fold *k* were held out. Over the five folds, 228 wells were scored, 55 with FGF8 and 173 without.

#### Induction-background transfer

To test transfer between the two induction backgrounds (NGN2 and ASCL1), we selected the 61 multi-factor cocktails with at least one scorable well in each background. These were split into five groups, stratified by the presence of FGF8 (dealt round-robin within each stratum) and balanced on scorable wells (seed 0). The same groups were used in both directions. For the direction NGN2 to ASCL1 and group *k*, the cocktails of group *k* were held out on the ASCL1 plates and kept in training on the NGN2 plates. Training contained every other cocktail–plate combination, including the control and all single factors in both backgrounds. The reverse direction was built in the same way. This gave 82 scored NGN2 wells and 75 scored ASCL1 wells.

#### Held-out dose level

In three separate cases, one dose level of one factor was removed from every training cocktail: RA at 100, SHH at 150 and SHH at 500. RA 100 and SHH 150 are interior levels. SHH 500 is the highest level and requires extrapolation. In each case, training contained every kept-plate cocktail without the held-out level, including the other single-factor doses, and the test set contained every cocktail with the held-out level. The scored wells were 24 (RA 100), 24 (SHH 150) and 45 (SHH 500). All training and test sets were built with the same code as the deployed split; only the assignment of cocktails changed.

#### Training pairs

Each training example pairs a control cell with a treated cell of the same plate. Pairing within a plate removes the plate shift, which is about twice the size of the morphogen effect. For every training cocktail–plate group, 800 pairs were drawn. In each pair, the control cell was drawn at random from all control cells of that plate and the treated cell at random from the group, both with replacement (seed 0). For the deployed split, this gave 124 groups and 99,200 pairs. The control cell is the source and the treated cell is the target. The plate is not given to Devo as a condition; it reaches the model only through the source cell.

#### Test sets

For each held-out cocktail–plate group, up to 400 distinct treated cells were taken without replacement. Each was paired with a control cell drawn at random from the same plate.

#### Condition encoding

The cocktail entered Devo through the growth-factor condition. In place of a text embedding, each cocktail was encoded by a numeric dose vector. For each factor, the vector holds four parts: a presence bit (1 if the dose is above 0); a scaled log dose, *s* = log(1+*d*)/ log(1+*d*_max_), where *d*_max_ is the highest dose of the factor; *s*^2^; and a one-hot vector over the dose levels of the factor. The vector was zero-padded to the 3,072 dimensions of the condition input and scaled to unit norm. The scalar terms carry the order of doses, and the one-hot terms make each measured level separable. The source cell received the encoding of the control cocktail. All other conditions were constant. The stage label was a fixed placeholder.

#### Unseen dose level

In the held-out dose-level design, the one-hot slots still cover every dose level in the screen, so the held-out level has a slot that is 0 in every training cocktail. The input weights of this slot receive no gradient (weight decay is 0) and stay at their random initialization. We therefore set this slot to 0 at test time, without renormalizing the vector. This choice was fixed before scoring. The model then receives only trained inputs: the presence bit, *s* and *s*^2^ at the new dose. Training always used the unmodified table.

#### Model and optimization

We used the Devo architecture and flow-matching objective described above, in gene space (1,980 genes), with the four-token layout, the interval embedding ***e***_Δ*u*_, the moment loss at weight 1.0 and `text-embedding-3-large` embeddings for the remaining text conditions. During training, the stage text and the stage coordinate were each dropped with probability 0.3, never both in the same example. Models were trained from random initialization for 10,000 steps with batch size 256. The learning rate started at 1 × 10^−4^ and decayed linearly to 0 at step 10,000. Weight decay was 0. Each model was trained with three seeds (42, 7 and 13). We used the non-EMA weights at step 10,000.

#### Sampling

For each test pair, Devo generated one cell from the control cell of the pair under the target cocktail. Sampling integrated the learned velocity with 100 Euler steps from Gaussian noise. Random number generators were seeded with 0 before sampling.

#### Recipe selection

Before fixing the recipe, we compared gene-space against latent-space training and random against optimal-transport (OT) pairing on the deployed split (three seeds each). The latent arm used the autoencoder recipe of the deployed embryo model (*d*_*z*_ = 200, reconstruction weight 5), with a basis built from the training cells of each split. The OT arm replaced the random control of each pair by a draw from a balanced entropic OT coupling (*ε* = 0.02, squared Euclidean cost in a per-plate 50-component PCA, controls subsampled to at most 2,000 per plate). Latent-space training with OT pairing was also run on the cross-validation, induction-background and held-out-dose tasks. Neither change improved accuracy on any task, so all morphogen panels use gene space with random pairing.

#### STATE

STATE was trained as a set-level baseline that was given the same dose information. Because standard STATE cannot score a cocktail that is absent from training, each cocktail was represented by a continuous six-dimensional vector, log_10_(1+*d*)/ log_10_(1+*d*_max,train_), where *d*_max,train_ is the highest training dose of the factor. Held-out cocktails were encoded on the same scale. For the held-out SHH 500 level, this places SHH outside the training range. Unlike Devo, STATE was given the plate (as its cell type, which sets the control population of each set) and the induction background (as its batch). Control cells of each plate were deduplicated before training. The input and output space was the 1,980-gene log-normalized expression. We used the STATE transition model with hidden size 768, a LLaMA backbone of 8 layers and 12 heads, energy-distance loss (blur 0.05), cell-set length 256, batch size 32, learning rate 1 × 10^−4^ and 8,000 steps, with random basal mapping. Other settings were the repository defaults. Seeds were 42, 7 and 13, and the final checkpoint was used. For the induction-background and held-out-dose tasks, STATE was trained with seed 42 only. Predictions were made by calling the model directly on the control cells of the test pairs, in sets of 256 within each cocktail–plate group. They were read from the main output of the model in the 1,980-gene space.

#### Additive

This baseline predicts the response of a cocktail on a plate as the sum of the measured responses of its single factors, at the same doses, on the same plate. A response is the mean log expression of the cells of a cocktail minus the mean of all control cells on that plate. In all figures, Additive is this prediction scaled by one global factor *k*. The factor was fit by least squares through the origin, pooled over all training multi-factor wells (at least 40 cells) and restricted in each well to its 50 genes with the largest absolute measured response: *k* = ∑*a t/* ∑*a*^2^, where *a* is the additive prediction and *t* the measured response. The factor *k* was refit for each split. For the held-out dose level, the missing single-factor response was interpolated linearly in log_10_ dose between the nearest lower and higher training doses on that plate. Above the highest training dose, it was extrapolated linearly from the two highest training doses. Where only one training dose existed on the plate, that response was used unchanged.

#### 1-NN dose

This baseline returns the measured response of the closest training cocktail with the same factor set on the same plate (at least 40 cells). Distance is the sum over the factors of the set of | log_10_*d* − log_10_*d*^′^|. Ties were averaged. On the deployed split, this baseline is defined only in the new doses group and for 111 of its 122 wells, so its bar in Figure 4B has *n* = 111. For the held-out dose level, the candidate is the same cocktail with the held-out factor at the nearest training dose; if that well was absent, the next nearest dose was used. It is defined for 16 of the 24 wells at RA 100.

#### Copy background

For the induction-background task, this baseline (“Copy” in Figure S10B) applies to the target plate the measured response of the cocktail in the other background, averaged over the plates of that background with at least 40 cells.

#### Response R^***2***^

Response R^2^ measures how well the predicted mean change in expression of a well, relative to its control cells, matches the measured change in magnitude and direction. Because no scale is refit, it penalizes a response of the wrong size. The cells of each well were split at random into halves A and B (one permutation, seed 0). The measured response on each half is the mean of its treated cells minus the mean of their paired control cells. Genes were the 50 with the largest absolute measured response on half A. On these genes, 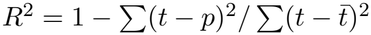, where *t* is the measured response on half B. For Devo and STATE, *p* is the mean of the generated cells of half B minus the mean of the same paired control cells. For the other baselines, *p* is their predicted response. Selecting genes on half A and scoring on half B avoids rewarding a prediction for matching the noise that chose the genes. The generated expression was scored as generated, with no flooring or rescaling.

#### Aggregation and tests

Each well received one score per model and seed. Devo and STATE were summarized by the per-well mean over the three seeds (one seed for STATE in the induction-background and held-out-dose tasks). Bars show the mean over wells with the s.e.m. Two models were compared by a two-sided Wilcoxon signed-rank test on their per-well differences.

#### Marker programs

We scored three gene programs: RA targets (*CYP26A1, CRABP1, CRABP2, RARB, HOXA1*), posterior (*HOXA2, HOXB2, HOXB4, HOXB5, GBX2*) and anterior (*FOXG1, SIX3, OTX2, EMX2, LHX2*). Each gene was *z*-scored using its mean and standard deviation over all real test cells (63,838 cells). The program score of a cell is the mean *z* over the genes of the program; genes with zero variance were skipped. The change in the program score of a well is the score of its treated cells minus the score of their paired control cells. For Devo and STATE, it is the score of the generated cells minus the same control cells. For Additive, the predicted response was converted to the same scale as the mean over program genes of response divided by standard deviation. Agreement was measured as the Pearson correlation, over the 162 held-out wells of the deployed split, between predicted and measured changes. For Devo and STATE, we report the mean correlation over the three seeds; the dots in the scatter plots show the Devo model of seed 42. Other programs (dorsal, ventral, dopaminergic) were evaluated but are not shown, because their marker genes were rarely detected in these neurons or their expected factor response was absent in the measured data.

#### Factor association in the measured data

We used all 282 measured wells with at least 40 cells (training and held-out cocktails, all four plates). For each well, the change in program score was computed from the mean expression of the well minus the control mean of its plate. For each program, this change was regressed by ordinary least squares on six indicators of factor presence plus one indicator per plate. We report the *t* statistic of each factor coefficient. For display, the change of each well was centered on its plate mean.

#### Perturbation strength

For each cocktail on each plate, the strength is the Euclidean distance between its mean log-normalized expression and that of the control cells of the same plate, after subtraction of the expected sampling noise: 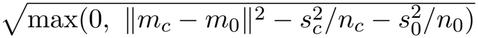, where *m* is a mean over cells, *s*^2^ the sum over genes of the within-group variance and *n* the number of cells. The strength was computed over a separate panel of 2,000 genes of the screen, of which 697 are in the 1,980-gene panel of the models. It is used only for display in Figure S10A. A grid position that holds more than one cocktail shows the mean weighted by cell number. Counts in the key are grid positions in each induction background.

### Zebrafish knockout atlas

#### Data

We used the zebrafish perturbation atlas ZSCAPE [12], in which embryos injected with CRISPR–Cas9 guides against one or two genes, and control-injected embryos, were profiled whole by single-cell RNA sequencing. Raw counts and cell metadata were taken from the authors’ release, and cells were restricted to the 2,686,684 cells of the processed object distributed in the CellFlow dataset repository (`theislab/cellflow-datasets`, file `zesta.h5ad`) [4]. We applied no further filtering of cells, so the cell set is the one defined by the authors of that object. The data comprise 610,839 control cells and 2,075,845 knockout cells from 812 embryos on 10 hash plates, with 23 knockouts (18 single and 5 double, 23 distinct genes) profiled at 18, 24, 36, 48 or 72 hpf. This gives 71 knockout × stage combinations (12, 16, 22, 15 and 6 at the five stages), each with 4 to 16 embryos (median 8) and 4,736 to 77,277 cells (median 25,132), and control embryos at all five stages. Cell-type labels are the 101 broad cell types of the atlas annotation. Zebrafish genes were mapped to the 1,925 human-symbol genes of the pretraining gene space. Raw counts of zebrafish genes that map to the same column were averaged, and each cell was normalized to 10^4^ counts over the 1,925 genes and log-transformed. In control cells, 1,911 of the 1,925 genes have non-zero variance.

#### Controls and embryo halves

A knockout effect is always measured against plate-matched controls: the control cells of the same stage from the hash plates that hold the knockout embryos. When these plates hold fewer than 300 control cells at that stage, the control cells of all plates at that stage are used. For scoring, the embryos of each held-out combination were split at random into two halves (A and B; fixed seed).

#### Held-out designs

Four held-out designs were used (Figure S11A). In each, all other conditions remained in training. Control embryos remained in training at every stage, except in the unseen-stage design, in which the 48-hpf controls were held out together with the knockouts of that stage. (i) Held-out knockout × stage: 15 combinations, chosen so that every knockout keeps at least one stage in training. They were predicted from control cells of the target stage (*n* = 15; Figure S11D) and from 18-hpf control cells (*n* = 14, because one held-out combination is itself at 18 hpf; Figure 4E, Figures S11B and S11C). (ii) Later stages: five knockouts profiled at three or more stages (*noto, mafba, tbx1, cdx4* +*cdx1a* and *tbx16* +*msgn1*) were kept in training at 18 and 24 hpf (*tbx1* at 24 hpf only), and their eight combinations at 36 and 48 hpf were held out. The five knockouts were drawn with a fixed seed, one from each of five strata of effect size, among the knockouts of the stratum with the most profiled stages. The held-out combinations were predicted from 18-hpf control cells (Figure 4F–I, Figure S11E, Figure S12) and from cells of the same knockout at 24 hpf (Figure S11F). (iii) Unseen knockout: five knockouts (*cdx4, egr2b, smo, tbxta* and *zc4h2*), one per stratum of effect size, were held out at all of their stages (16 combinations) and predicted from control cells of the target stage (Figure S11G). (iv) Unseen stage: every condition at 48 hpf, control embryos included, was held out, and the 15 conditions that were also profiled at 36 hpf were predicted from cells of the same condition at 36 hpf. Figure S11H shows the 14 knockout conditions; the control condition has no knockout effect and is not scored there.

#### Knockout encoding

Each targeted gene is represented by the protein language-model embedding of its product (ESM-2, 2,560 dimensions) distributed with the CellFlow dataset [4]. We used these vectors as distributed; the file does not name the ESM-2 model. For Devo and STATE, each gene vector was centered on the mean of the 23 target genes and scaled to unit norm; a double knockout is the mean of its two gene vectors, rescaled to unit norm. In Devo the vector, zero-padded to 3,072 dimensions, enters the drug condition slot of the source and of the target cell, and control cells carry the no-drug embedding. CellFlow received the two gene embeddings of a knockout through its attention pooling, as in its zebrafish tutorial.

#### Devo training

Unless stated otherwise, Devo is the latent-space model (autoencoder latent of 200 dimensions; *Latent space*) trained from random initialization on the atlas only. One model was trained per held-out design. Training pairs were built from the training conditions of the design by random pairing of cells (no optimal transport), with 3,000 pairs for each ordered pair of conditions. The ordered pairs were of four kinds: control cells at an earlier stage to control cells at a later stage; plate-matched control cells to knockout cells of the same stage; knockout cells at an earlier stage to cells of the same knockout at a later stage; and control cells at an earlier stage to knockout cells at a later stage. This gives 209 condition pairs (627,000 cell pairs) for the held-out knockout × stage design and 243 (729,000) for the later-stage design. Stage enters only through the developmental coordinate *u* (0.44, 0.50, 0.53, 0.58 and 0.64 for 18, 24, 36, 48 and 72 hpf); the stage text embedding was disabled. Models were trained with the flow-matching objective and the moment loss for 30,000 steps at a learning rate of 10^−4^ and a batch size of 512, with training seeds 42, 1 and 2. For the pretrained variant (Figure S11I), the same model was initialized from the embryo-pretrained latent-space model and trained on a mixture of 80% atlas pairs and 20% pretraining pairs of the three species.

#### Devo inference

For each held-out combination, 2,500 source cells were drawn from the source condition (fixed seed; the same cells for every model and for the Source Ctrl baseline) and one target cell was generated per source cell with 100 Euler steps. In the single-step setting, the model predicts the target stage directly from the source stage, with the control token on the source cell and the knockout token on the target cell. In the rollout setting (Figure S11C), the prediction passes through every sampled stage between source and target, and each step takes the previous output as its source. All main-figure results use the single-step setting.

#### STATE and CellFlow

Both models were trained in the 1,925-gene space on the same training conditions, with the same *u* as the time covariate, and with three training seeds each (STATE 42, 1 and 2; CellFlow 0, 1 and 2). Because both learn a mapping from a fixed control population, one model was trained per design and source. For predictions from target-stage controls, the source population was the plate-matched controls of the same stage. For predictions from 18-hpf controls, it was the 18-hpf control cells, with every later training condition as a target. For predictions from the same condition, it was the cells of that condition at an earlier stage. Cells were capped at 8,000 per condition. STATE received, for each target, the knockout vector concatenated with *u* of the target stage and, when source and target stages differ, *u* of the source stage and their difference. STATE was trained for 28,000 steps at a batch size of 16. CellFlow used the architecture of its zebrafish tutorial and was trained for 80,000 iterations at a batch size of 2,048. Both models predicted from the same 2,500 source cells as Devo.

#### Analytic baselines

Each baseline returns 2,500 cells and was drawn three times; scores use the mean of the three pseudobulks. Source Ctrl returns the source cells unchanged. Copy Stage returns measured cells of the same knockout at its nearest training stage (nearest in log hpf, the earlier stage in a tie). In the unseen-stage design, the source cells are the same knockout at 36 hpf, so Copy Stage is a copy of the source. Copy Effect, used in the later-stage design, returns plate-matched control cells of the target stage shifted by the knockout effect at the last training stage of that knockout (pseudobulk of the knockout minus pseudobulk of its plate-matched controls). Perturb Mean, used in the unseen-knockout design, returns the source cells shifted by the mean effect of the training knockouts at the target stage, each measured against its plate-matched controls.

#### Knockout effect

This score is the correlation between the predicted and the measured effect of a knockout on the genes that it changes most. For a held-out combination, the measured effect on an embryo half is the pseudobulk (mean log-normalized expression) of that half minus the pseudobulk of the plate-matched controls of the target stage. The 50 genes with the largest absolute effect on half A were selected, and the score is the Pearson correlation over these genes between the predicted effect (mean of the generated cells minus the same control pseudobulk) and the effect measured on half B. The agreement between replicate embryos is the same score with half A as the prediction.

#### Deviation from the average trajectory

This score tests whether a prediction departs from the average trajectory of the training knockouts in the same way as the measured cells. For a combination of knockout *k* at stage *t* predicted from source cells *s*, the average trajectory is the change from the source pseudobulk to the plate-matched control pseudobulk at *t*, plus the mean effect at *t* of the other knockouts in training, each against its plate-matched controls. The deviation of a population is its pseudobulk minus the source pseudobulk minus the average trajectory. The 50 genes with the largest absolute measured deviation on embryo half A were selected, and the score is the Pearson correlation over these genes between the predicted deviation and the deviation measured on half B. A prediction that equals the source plus the average trajectory has a deviation of zero and is scored 0.

#### Control PCA and energy distance

Log-normalized expression was standardized per gene and reduced by principal component analysis fitted on the control cells only. We retained 56 significant components (ALLCools `significant_pc_test`, *P* cutoff 0.1), and all measured and generated cells were projected into this space. The energy distance between the generated cells *x* and up to 2,500 measured target cells *y* follows the definition used by CellFlow, 2 E‖*x* − *y*‖^2^ −E‖*x* − *x*^′^ ‖^2^ −E‖*y* − *y*^′^‖^2^ in this space. Because the distances are squared, this quantity equals twice the squared distance between the means of the two populations, so it measures how far the generated population lies from the measured one and not whether the two have the same spread.

#### Statistics

Scores of Devo, STATE and CellFlow were averaged over the three training seeds for each held-out combination. Methods were compared over combinations with two-sided Wilcoxon signed-rank tests (SciPy), without correction for multiple comparisons. Held-out combinations of one design share knockouts and stages and are not independent.

#### Cell-type abundance

Generated cells were assigned a cell type by a multinomial logistic regression on the 56 control principal components, fitted for each target combination on up to 50,000 of its measured cells. As in the embryo benchmark, the classifier is therefore fitted on measured cells of the held-out combination, in the same way for every model. For every cell type that makes up more than 0.5% of the measured knockout cells or of the plate-matched control cells, the change in abundance is log_2_((*p* + 10^−3^)/(*p*_ctrl_ + 10^−3^)), where *p* is the fraction of the cell type among measured or generated knockout cells and *p*_ctrl_ its fraction among control cells. Fractions of generated cells were averaged over training seeds. Accuracy is the Pearson correlation over cell types between predicted and measured changes. Target Ctrl in Figure S12F denotes plate-matched control cells of the target stage passed through the same classifier. Single embryo is the mean, over the embryos of a combination, of the correlation between the changes computed from one embryo and from all embryos.

#### Depletion score

The depletion score measures, in the neighborhood of each control cell, whether knockout cells are rarer than expected from the sizes of the two populations. For each of 8,000 plate-matched control cells of the target stage, the 50 nearest neighbors were found among these control cells and the knockout cells in the control PCA space (pynndescent). With *n*_*k*_ knockout cells among the *k* = 50 neighbors, *N*_*k*_ knockout cells and *N*_*c*_ control cells, the score is 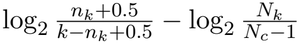, so that negative values mark control states that are depleted in the knockout. The measured score uses up to 7,500 measured knockout cells, and the predicted score the generated cells of the three training seeds pooled. Scores were averaged per cell type over the cell types with at least 30 of the 8,000 control cells. The embedding is a t-SNE of the control cells (ALLCools), and the color scale is clipped at the 99th percentile of the absolute measured score, rounded up.

#### Marker genes

Among the 50 genes of the knockout-effect score, the ten most decreased and the ten most increased genes by the effect measured over all embryos are shown, with the measured effect and the predicted effect of each model averaged over training seeds. Rows are labeled with the zebrafish genes that map to each column of the gene space.

#### Time course

With the models of the later-stage design, Devo predicted directly from 2,500 control cells at 18 hpf to 20, 22, 24, 27, 30, 33 and 36 hpf, for the control condition and for the knockout, with *u* of the target interpolated linearly in hpf between the sampled stages. Generated cells were assigned the cell type of their nearest neighbor in the control PCA space among up to 300,000 cells of the training conditions, because no measured cells exist at the intermediate times. Lines start at 18 hpf from the fraction of the cell type among the source cells under the same rule. Measured fractions use the atlas labels and are shown for all embryos of a condition and for single embryos.

### Spatial Devo: model and training

Two spatial datasets test whether Devo can predict how a tissue changes when it also receives the microenvironment of each cell, that is, the mean expression of its spatial neighbors. The datasets are mouse brain aging (MERFISH) and human lung adenocarcinoma (LUAD) progression from precursor lesions (Visium). Both use the same model, Devo spatial, which is described here. Devo spatial follows the Devo architecture (conditional flow matching on a Transformer, a learned latent space and embedded text labels) with a shorter token sequence: the label embeddings are added to the source and target tokens instead of forming tokens of their own, and the microenvironment embedding is added to the target token. Flow time is written *t* in this section. The dataset-specific inputs, pairing, splits and evaluation are described in the section of each dataset. Notation follows the Devo methods: ***x*** ∈ ℝ^*G*^ is a log-normalized expression vector over *G* genes.

#### Prediction task

Each training example is a source cell (or spot) ***x***_*i*_ at an earlier stage or age, paired with a target cell ***x***_*j*_ at the next stage or age. Sections at different stages are different tissue, so no cell has a measured descendant. Pairs are therefore built by optimal transport (OT) within each dataset (see the section of each dataset). Given the source cell, its labels, the target stage and, in Devo spatial, the microenvironment of the source cell, Devo generates the target expression.

#### Neighborhood input

For each cell *i*, the neighborhood *N* (*i*) is the *k* nearest cells or spots in the same section (Euclidean distance on tissue coordinates), with *k* = 48 for MERFISH and *k* = 6 for Visium (the hexagonal ring of neighboring spots). The microenvironment of a cell is represented by the mean expression of its neighbors (the neighbor mean),

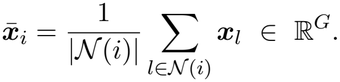

The model receives only the neighbor mean of the source cell, in training and at prediction. The neighbor mean of the target cell is never used.

#### Latent space

Devo generates the target in a 100-dimensional latent space and decodes it to genes. The encoder applies gene-wise standardization (means and standard deviations from training cells only), then Linear(*G* → 1024), SiLU, Linear(1024 → 100) and a layer normalization without affine parameters. The decoder is Linear(100 → 1024), SiLU, Linear(1024 → *G*), followed by undoing the standardization. The autoencoder is trained jointly with the generative model by a mean-squared reconstruction loss on the real source and target cells (weight 1.0). The generative model receives detached latent codes, so its loss cannot shape the encoder.

#### Tokens and conditioning

Each example is a sequence of two tokens, one for the source and one for the target. Every token is the sum of 1,024-dimensional embeddings: (i) expression, Linear(100 → 1024) of the source latent code (source token) or of the noisy target code at flow time *t* (target token); (ii) five categorical labels, stage, cell type, species, disease and drug, each encoded as a text embedding of the label and passed through its own two-layer perceptron to 1,024 dimensions; the source token receives the source stage and cell type, the target token the target stage and a target cell-type slot (defined for each dataset in its section); (iii) a sinusoidal embedding of *t*, passed through a two-layer perceptron and added to both tokens; (iv) in Devo spatial only, the source neighbor mean embedded by a two-layer perceptron, 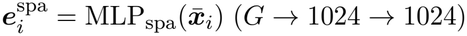, added to the target token. The two tokens are processed by a Transformer encoder with 3 layers, model width 1,024, 16 attention heads and feed-forward width 2,048. A linear head reads the latent velocity from the target token.

#### Generative objective

Devo is a conditional flow-matching model with a standard Gaussian prior. For a target code ***z***_1_ and noise ***z***_0_ ∼ *N* (**0, *I***), the network ***v***_*θ*_ regresses the velocity ***z***_1_ − ***z***_0_ of the straight path

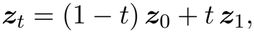

with *t* drawn uniformly from [0, 1], given the conditioning C (source code, labels and, in Devo spatial, 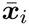). The source cell enters only through C, not as the starting point of the flow.

#### Optimization

For both datasets, the model was trained from random initialization with AdamW (learning rate 10^−4^, decayed linearly to zero over 40,000 steps; weight decay 0.05). Each batch holds 256 pairs drawn uniformly from the training pairs. Checkpoints were saved during training together with an exponential moving average (EMA) of the weights (rate 0.9999). Dropout, augmentation and the reported checkpoint differ between the datasets and are given in the section of each dataset.

#### Sampling

The flow ODE

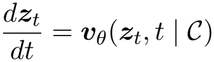

is integrated from Gaussian noise at *t* = 0 to *t* = 1 with Heun’s method in 10 steps, in bfloat16, with sampler seed 1003. The final code is decoded to *G* genes. One sample is drawn per source cell.

#### No-spatial control

Devo no spatial is the control for the microenvironment input. It is trained from random initialization with the same data, pairs, recipe, schedule and reported checkpoint as Devo spatial, but without the microenvironment pathway (iv). It differs from Devo spatial only in that it does not receive 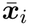, so the comparison of the two models measures whether the microenvironment carries information about the target.

#### Linear sc baseline

Linear sc is the linear extrapolation baseline in both datasets and is built in the same way as Linear sc of the embryogenesis benchmark (‘Published and baseline methods’). It fits, for each gene, a least-squares line of expression against the stage coordinate along OT-traced trajectories and moves each source cell along that line. Here the trajectories are the training OT pairs of each dataset, and all pairs share one line per gene. Each source cell keeps its own expression as the intercept and is predicted as

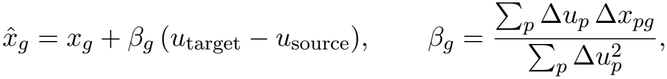

where Δ*u*_*p*_ is the stage-coordinate gap and Δ*x*_*pg*_ the expression change of gene *g* in training pair *p*. Two fits are used, and the choice follows the level at which a score is computed. A pooled fit over all training pairs is used for population- and section-level scores and for spatial maps. A fit per source cell type, over the pairs whose source cell carries that label, is used for per-cell-type and per-group scores. Linear sc receives neither the microenvironment nor the target cell type. It changes every gene at a constant rate, so an aging rollout equals a direct jump to the final age.

#### Linear regression (supplementary figures only)

This baseline is a ridge regression (scikit-learn [9], ℓ_2_ penalty 10) that maps the source expression, the source neighbor mean and the stage information (defined for each dataset) to the target expression. It is fitted on all training pairs, receives the same microenvironment input as Devo spatial, and is shown only in Figure S13C.

### Mouse brain aging dataset

#### Dataset and preprocessing

##### Source

We used the MERFISH coronal mouse brain aging atlas of Sun et al. [13] (`aging_coronal.h5ad`), measured with a 300-gene aging panel. It holds 1,453,144 segmented cells from 20 mice, one coronal section per mouse and one mouse per age, from 3.4 to 34.5 months. The mice form two batches, A (10 mice, 3.8–33.2 months) and B (10 mice, 3.4–34.5 months), each spanning young to old (Supplementary Table S1). Every cell carries one of 18 cell types and one of 7 brain regions from the atlas annotation (Supplementary Table S2). All cells were used, and no further filtering was applied.

##### Expression

Counts of all 300 panel genes were library-size normalized and log-transformed,

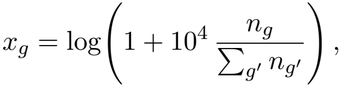

where *n*_*g*_ is the count of gene *g* in the cell. Raw section coordinates (μm) were kept.

##### Held-out mice

Five mice were held out: 7 (5.4 months, batch A) and 57 (4.3 months, batch B), which serve as unseen starting sections, and 46 (33.2 months, A), 80 (19.8 months, B) and 86 (24.6 months, B). No training pair involves a held-out mouse.

##### Region-free setting

The model receives the cell type of a cell but never its brain region. Training pairs match cell type only, and the cell-type label embedding is the mean of the embeddings of that cell type’s ‘cell type in region’ labels, so the region cannot be read from it. Regions are used only to group cells for scoring.

##### Registration

For every pair of consecutive ages within a batch, the source section was mapped onto the target section by an affine transform fitted with iterative closest point registration constrained to match cells of the same cell type. Identity and *x*-mirrored starts were both tried, and the fit with the lower matched distance was kept. Only cell-type labels and coordinates enter the registration; no expression is used.

##### Source–target pairs

Training transitions link consecutive training mice within a batch, with bridges that skip held-out mice (1→11, 53→61 and 75→93). This gives 13 training transitions: in batch A, 1→11→14→19→30→33→38→42; in batch B, 53→61→70→75→93→97→101. Every cell of the source section is paired, which gives 943,700 training pairs. Pairing uses balanced entropic OT on registered coordinates within each cell type. For the source cells of one cell type at registered positions ***a***_*i*_ and the target cells of the same type at positions ***b***_*l*_, the cost is

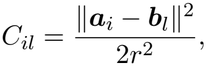

with length scale *r* = 50 μm, and the coupling with uniform marginals was computed by log-domain Sinkhorn iterations (at most 1,500 iterations, stopping when the largest row-marginal error is below 2 × 10^−3^). Each source cell was then assigned one target cell by Gumbel-max sampling from its row of the coupling, under a capacity that lets each target cell be used ⌊*n*_*s*_/*n*_*t*_⌋ or ⌈*n*_*s*_/*n*_*t*_⌉ times (*n*_*s*_ and *n*_*t*_, numbers of source and target cells of the type; seed 0). Every target cell is therefore used about equally. Across the training transitions, 69% of pairs stay in the source cell’s brain region, 93% of target cells are used and the median registered pair distance is 197 μm. The choice of this rule is described in ‘Choice of the pairing rule’.

##### Model input and training

Labels were embedded with Bio-Medical-Llama-3-8B (4,096 dimensions): stage (the mouse’s age, 20 levels), cell type, species (mouse), disease (normal) and drug (none). Age also enters as a continuous channel, the age rescaled to [0, 1] over 3.4–34.5 months. The target cell-type slot holds the source cell’s type, because pairs never change cell type. The microenvironment input is the 48-cell neighbor mean. During training, Gaussian noise with standard deviation 0.3 times each gene’s standard deviation was added to the source expression and to its neighbor mean, and dropout was 0.3. The reported weights are the EMA weights after 40,000 steps.

#### Rollout prediction

A rollout applies the model to its own output. It starts from every cell of a real section and steps through the consecutive ages of its batch, and the prediction of each step is the source of the next step. The 48-cell neighbor mean is recomputed at every step from the generated cells, kept at the start section’s cell positions, so no real data after the start section is used. We scored 13 rollouts, each starting or ending at a held-out mouse: 1→7, 7→11, 7→46 (8 steps), 53→57, 57→61, 57→80 (4 steps), 57→86 (5 steps), 57→93 (6 steps), 75→80, 75→86 (2 steps), 75→93 (3 steps), 80→86 and 80→93 (2 steps). Rollouts without a step count have one step. The two long rollouts, batch A from held-out mouse 7 (8 steps to 33.2 months) and batch B from held-out mouse 57 (6 steps to 28.5 months), are used for the trajectory analyses.

#### Baselines for the aging analyses

Linear sc (‘Spatial Devo: model and training’) uses age in months as the stage coordinate and the 943,700 training pairs. Its pooled fit gives the section-level scores and the maps, and its fit per cell type (all 18 types) gives the per-group and trajectory scores. Linear regression (supplementary figures only) maps the source expression, the source 48-cell neighbor mean, the age gap Δ*u* and the product of Δ*u* with the one-hot source cell type to the target expression. It is fitted on the training pairs with real neighbor means and rolled out in the same way as Devo, with the neighbor mean recomputed from its own predictions. Devo no spatial is described in ‘Spatial Devo: model and training’.

#### Age-associated genes

Genes that change with age (age genes) were selected on training mice only. For each cell type × region group and gene, we computed the Spearman correlation between age and the group’s mean expression, within each batch over its training mice (8 in batch A and 7 in batch B; groups need at least 20 cells in a section and at least 5 sections per batch). The correlations of the two batches were averaged with sign, so that a gene must change in the same direction in both. The 50 genes with the largest median absolute correlation over groups are the age genes.

#### Section-level change accuracy

Section-level change accuracy measures how well a method predicts the expression change of each group of cells between the start section and the target section of a rollout. Cells were grouped by cell type × region, with a generated cell keeping the region of its start cell. For a rollout and a group with at least 50 cells, the predicted change is the group’s mean prediction minus its mean in the start section, and the real change is the group’s mean in the real target section minus its mean in the start section. The section Δ-PCC is the Pearson correlation of the predicted and the real change over genes, computed over all 300 genes and over the 50 age genes. Group values are averaged per rollout. Methods were compared over the 13 rollouts, and over the 797 rollout × group values, by the number improved and a two-sided Wilcoxon signed-rank test. The 797 group values come from 70 distinct groups (58 to 65 per rollout) that recur over rollouts that share sections, so they are not independent.

#### Along-trajectory gene correlation and age-slope agreement

Along the two long rollouts, groups need at least 20 cells at every age, which gives 126 groups (63 per rollout). For each group and age gene, the along-trajectory correlation is the Pearson correlation, over the rollout’s ages (8 or 6), between the predicted and the real group mean. Each group contributes its median over the 50 age genes. The same correlation against the straight-line age trend fitted by least squares to the real group means is reported as a supplementary analysis. Age-slope agreement (Figure S14B) compares the rate of change of the age genes between the prediction and the real sections. The age slope of each age gene (least squares over the rollout’s ages) was computed for the prediction and for the real sections, and the agreement is the Pearson correlation of the two slope vectors over the 50 genes. Methods were compared over the 126 groups by the number improved and a two-sided Wilcoxon signed-rank test. Figure 5G follows single age genes in three of these groups along both long rollouts: *C4b* in oligodendrocytes of white matter (CC/ACO) and of cortical layer 2/3, and *Fcrls* in microglia of the lateral septum (LS/NDB). Each line is the mean expression of the gene in the group predicted by one method at each age of the rollout, drawn from the group’s real mean in the start section, and the points are the real group means of the sections at those ages. Linear sc uses its fit per cell type. The examples were chosen to show a difference in the rate of change between two regions (*C4b*) and a change that is not constant over age (*Fcrls*). They are illustrations and not a benchmark. Figure S14A compares the along-trajectory correlation of the methods for each of the 50 age genes, as the mean over the 126 groups of both long rollouts, with a two-sided Wilcoxon signed-rank test over genes. Figure S14C shows the mean absolute error at the held-out ages of the two long rollouts (19.8 and 24.6 months in batch B, 33.2 months in batch A), computed on the mean expression of the 50 age genes in each cell type × region group.

#### Age-gene spatial maps

Maps follow the rollout from held-out mouse 57 (batch B). Map correlations are also reported for the rollout from held-out mouse 7 (batch A). Real sections at later ages contain different cells, so they were mapped into the start section’s frame by inverting the chained registrations. Predicted maps show the start section’s own cells at their positions (8,000 cells drawn at random). For each map, real and predicted expression were averaged on a 200 μm grid in the start frame, and the spatial correlation is the Pearson correlation over grid squares holding at least 3 cells of each. The color scale is shared within a gene (1st–99th percentile of real values over the rollout). The gene shown, *C4b*, is the age gene with the highest mean spatial correlation for Devo spatial among the 16 top-ranked age genes, at the start section and the last four ages of the rollout (18.8, 19.8, 24.6 and 28.5 months). Figure S14D reports, for all 16 of these age genes, the map correlation averaged over the steps of both long rollouts, with a two-sided Wilcoxon signed-rank test over the 16 genes.

#### Own-niche gain and niche attribution

These analyses ask how the microenvironment input changes the aging that Devo spatial predicts. Cells were drawn from the first step of the two long rollouts, from held-out mouse 7 (5.4 months) to mouse 11 (9.8 months) and from held-out mouse 57 (4.3 months) to mouse 61 (6.6 months). Up to 60 cells were drawn per start section and cell type × region group with at least 50 paired cells, which gives 8,318 cells in total. The real target of a cell is its OT-paired cell in the next section. The output that these analyses explain is the age score over the 50 age genes (‘Age-associated genes’),

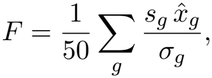

where *s*_*g*_ is the sign of the Spearman correlation between age and the gene’s section mean over training mice and *σ*_*g*_ the gene’s standard deviation over 50,000 randomly drawn training cells.

##### Own-niche gain

The own-niche gain measures how much closer the predicted age score is to that of the real target when a cell is predicted with its own neighbor mean than with another neighbor mean. Each cell was predicted with its own neighbor mean and, with the same source expression and the same noise draw, with one of the following replacements: the neighbor mean of another sampled cell of the same start section and cell type; that of another sampled cell of the same start section, cell type and region (5 random reassignments each, seed 11); or the mean neighbor mean of its cell type (‘Typical niche’, Figure S15A). For a cell type, the gain is

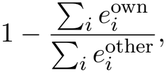

where *e*_*i*_ is the squared difference between the predicted age score and that of the real target and 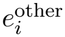 is averaged over the 5 reassignments. The two start sections are pooled. Each gain was tested with a one-sided Wilcoxon signed-rank test over cells (*e*^own^ *< e*^other^), with Benjamini–Hochberg correction over the 15 cell types (Figure 5H). Figure S15A pools all cells. Figure S15B relates the gain of each cell type to the accuracy of Devo no spatial for that cell type (two-sided Spearman correlation over the 15 cell types). This accuracy is the section Δ-PCC over the 50 age genes (‘Section-level change accuracy’), averaged over the rollouts from mice 7 and 57 and over the cell type’s regions.

##### Integrated Gradients

The age score was attributed to the 300 genes of the neighbor mean with Integrated Gradients [14], differentiating the whole sampler (encoder, 10 Heun steps from a fixed per-cell Gaussian draw, decoder) in float32:

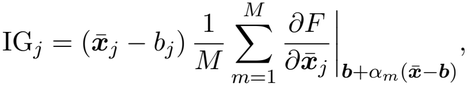

with *F* the predicted age score and *M* = 24 midpoints *α*_*m*_. The baseline ***b*** is the mean neighbor mean of training cells of the same cell type in the sections at most 10 months old (mice 1, 11, 53 and 61; up to 20,000 cells per type), and the region is not used. Attributions summed to the difference between the two predictions with a median relative error of 0.5% over the 51 attributed outputs. For a cell type, the signed attribution of a microenvironment gene is its mean IG over the type’s cells, as a share of the type’s total mean |IG| (color in Figure 5I; a positive value raises the predicted age score). The three genes with the largest mean |IG| are shown for each of the four cell types with the largest own-niche gain against another cell of the same type, with their values (Figure 5I). Their expression by region (Figure 5J) is the mean expression and the fraction of cells with nonzero expression, per region, in 40,000 cells drawn at random (seed 0) from the same four training sections; the mean is scaled to the range 0–1 over regions for each gene.

##### Regional specificity and composition

Region *η*^2^ of a gene is the fraction of the variance of its level in the neighbor mean that is explained by brain region, over 40,000 cells of training sections of at most 10 months. To separate composition from expression state, each neighbor-mean level was recomputed with every neighbor replaced by the mean expression of its cell type (composition part), and the remainder is the within-type part. Figure S15D shows the variance share of the two parts for the 15 microenvironment genes with the largest share of the total absolute attribution, and their mean over all 300 genes weighted by that share (‘Weighted mean’). Figure S15C relates the share of the total absolute attribution of each of the 300 genes to its region *η*^2^ (Spearman correlation).

##### Neighborhood extent

Among the 48 nearest cells of the same section that form the neighborhood, the 48th neighbor lies at a median distance of 86 μm (40,000 cells of the four training sections of at most 10 months), and 88% of neighbors share the region annotation of the cell (71% in CTX L1/MEN to 94% in STR CP/ACB).

##### Region decoding

Region decoding tests whether the brain region of a cell can be read from its own expression or from its neighbor mean. For each cell type, up to 3,000 cells per region (regions with at least 300 cells, all 20 sections) were assigned to their annotated region by multinomial logistic regression (standardized features, *l*_2_ penalty *C* = 0.1, at most 2,000 iterations, which every fit completed with convergence) from the cell’s own 300-gene expression, from its 48-neighbor mean, or from both. Five-fold cross-validation was grouped by mouse, so test mice were never seen in fitting. We report balanced accuracy over regions (Figure S15E).

#### Regional rate of aging

##### Real data

For astrocytes, microglia, oligodendrocytes and inhibitory neurons, the age score of each mouse × region (mean over at least 20 cells; 20 mice) was modeled as score ∼ mouse + region + age:region, and the age × region terms were tested with an *F*-test (statsmodels). Figure S15F draws, per region, a LOESS curve of the score over that region’s ages (statsmodels `lowess`, local linear, span 0.8), with a 95% band from 1,000 bootstrap resamples of the mice. Regions with fewer than 10 mice are drawn as points.

##### Model predictions

Along the two long rollouts, the age score of the predicted and the real mean of every cell type × region group present at all ages (at least 20 real cells) was computed at each age, and its slope against age was fitted by least squares. Within each cell type with at least four regions, we report the Pearson correlation across regions between the predicted and the real slopes, and its median over cell types for each long rollout (Figure 5K; rates are given per 10 months). Nine cell types in batch B and ten in batch A have at least four regions. The points of Figure 5K are the regions of astrocytes, microglia, oligodendrocytes and inhibitory neurons in the two long rollouts (52 points), whereas the medians in the panel titles are taken over all cell types with at least four regions.

#### Checks of the aging registration and pairs

These checks ask whether the registration places cells in the corresponding brain region and whether the OT pairs link cells of similar expression state. The lung pairs were checked in the same way (‘Checks of the lung pairs’). Figure S13A shows three-dimensional views of 6,000 cells per section and 300 randomly drawn OT pairs. Cell type is identical within every aging pair by construction, so cell-type agreement is not tested. For the registration, 20,000 source cells were sampled per training transition (*n* = 13), and we recorded the share whose nearest target cell, of any type, lies in the same brain region. This share was computed with source coordinates passed through the registration and, as a control, with the source section only translated so that its centroid matches the target’s. The control does not apply the *x*-mirror that the fitted registrations contain. The two were compared over transitions with a two-sided Wilcoxon signed-rank test. Expression similarity within a cell type is the mean cosine similarity between paired source and target expression (each profile centered on its own mean over genes), over up to 3,000 OT pairs per cell type and transition. It was compared with the value for the same source cells paired with random target cells of the same type in the same target section, and the comparison was tested over the 18 cell types with a two-sided Wilcoxon signed-rank test. The Mantel correlation is the Pearson correlation between the pairwise expression distances of 600 randomly drawn source cells and those of their OT-paired targets, computed per transition. It was compared with the value for random same-type targets with a two-sided Wilcoxon signed-rank test over the 13 transitions. These three checks are not drawn in Figure S13. With the registration, 61.7% of source cells had their nearest target cell in the same brain region, against 58.6% with centering only (higher in 12 of 13 transitions, *P* = 0.0012). The cosine similarity of OT pairs was higher than that of random pairs in 17 of 18 cell types (mean 0.550 against 0.532, *P* = 1.5 × 10^−5^). The Mantel correlation was higher for OT pairs in 13 of 13 transitions (mean 0.61 against 0.54, *P* = 2.4 × 10^−4^).

#### Choice of the pairing rule

This analysis compares three region-free pairing rules, built for the same 13 training transitions and registrations: the nearest registered target cell of the same type; balanced entropic OT within cell type (the rule described in ‘Source–target pairs’); and a random target cell of the same type, with every target used about equally. For each rule we computed the share of pairs that stay in the source cell’s region, the share of target cells used and the median registered pair distance. The fidelity of the paired change measures how closely the change that the pairs present to the model matches the real change of a group. It was computed per training transition × source cell type × region group with at least 50 cells, as the Pearson correlation over genes between the paired change (mean paired target minus mean source) and the real change (mean of that group in the target section minus mean source), together with the size ratio ‖Δ_pairs_‖/‖Δ_real_‖. Devo spatial and Devo no spatial were trained on the pairs of each rule with the same recipe and scored on the section Δ-PCC of the 50 age genes over the 13 rollouts, with two-sided Wilcoxon signed-rank tests. Pair links were drawn for 300 astrocytes of the transition from mouse 61 (6.6 months) to mouse 70 (15.8 months) (Figure S13B). Figure S13C shows the rollout benchmark, in which each bracket gives the number of rollouts improved and the *P* value, and Figure S13D the fidelity of the paired change.

### Lung adenocarcinoma progression dataset

#### Dataset and preprocessing

##### Source and cohort

We used the spatial-transcriptomic atlas of human LUAD tumorigenesis of Peng et al. [10] (Gene Expression Omnibus `GSE307534`, BioProject `PRJNA1321930` [11]), profiled with 10x Genomics Visium CytAssist on formalin-fixed, paraffin-embedded surgical resections. Each section carries one histological stage along the adenocarcinoma sequence AAH → AIS → MIA → LUAD: atypical adenomatous hyperplasia (AAH), adenocarcinoma *in situ* (AIS), minimally invasive adenocarcinoma (MIA) and invasive LUAD. Sections of one patient are separate lesions resected at a single operation, so the stages of one patient are distinct tissues, not the same tissue sampled over time. After removal of one normal-tissue section, the atlas holds 627,092 spots from 55 sections of 25 patients. One patient was profiled at LUAD only and has no precursor to pair from. The modeling cohort therefore comprises 24 patients, 53 sections and 600,402 spots: 115,973 AAH spots from 10 patients, 163,018 AIS spots from 12 patients, 52,145 MIA spots from 4 patients and 269,266 LUAD spots from all 24 patients. Every patient has one LUAD section and at least one precursor section, and two patients have both an AAH and an AIS section.

##### Expression

Raw counts were library-size normalized and log-transformed as for the aging data, with *n*_*g*_ the count of gene *g* in the spot. We kept the *G* = 1,500 most highly variable genes. Every input, prediction and metric is in this 1,500-gene space. Each spot keeps its two-dimensional coordinate within its section.

##### Spot cell types

Visium spots contain about 1–10 cells, so each spot was summarized by its dominant cell type. A reference of 19 human lung cell types (Supplementary Table S2) was built from the CZ CELLxGENE Census [2] (stable release 2025-11-08): about three million lung cells were mapped onto the 19 types and subsampled to 28,500 cells balanced across types, over the 17,635 genes shared with the Visium panel. TACCO [7] (OT annotation over 2,500 discriminative genes, with platform normalization and bisection boosting) estimated each spot’s composition, and the spot was assigned its most abundant type. These labels are used as conditioning for the source spot, to define cell-type groups and to train the classifier that labels predicted expression (see ‘Cell-type identity of predicted spots’). They are never the target of the expression loss.

##### Source–target pairs

Pairs were built by OT within each patient with moscot [5] (`SpatioTemporalProblem`, ott-jax backend [1]). For every patient, up to 8,000 spots were drawn at random from each stage present, and a coupling was solved between consecutive stages of that patient: a precursor stage and LUAD for most patients, and AAH→AIS and AIS→LUAD for the two patients with two precursor stages. The joint cost combined expression principal components and spot coordinates with mixing weight *α* = 0.5 and entropic regularization *ε* = 0.01. Marginals were unbalanced, with source and target masses set from moscot’s human proliferation and apoptosis gene-set scores, so that mass could be created or removed where spot numbers change between stages. Each source spot *i* was paired with the target spot *j* = arg max_*b*_ Π_*ib*_ that receives most of its transported mass. A target spot can be the partner of several source spots.

##### Patient-level split

Three patients were held out, one per precursor stage: P1 (AAH→LUAD), P3 (AIS→LUAD) and P10 (MIA→LUAD). None of their spots enters model fitting, baseline fitting, gene selection for the metrics, or the reference set of the cell-type classifier. Each held-out patient contributes 8,000 test pairs. The real LUAD expression that a prediction is scored against is the expression of the OT-paired target spot. Of the 8,000 pairs, 70% (P1), 70% (P3) and 73% (P10) have distinct target spots. The remaining 21 patients provide 179,788 training pairs: 85,107 AIS→LUAD, 54,738 AAH→LUAD, 24,000 MIA→LUAD and 15,943 AAH→AIS. The figure reports the AAH→LUAD (P1) and AIS→LUAD (P3) patients. MIA→LUAD (P10) is left out of every panel except the learned microenvironment embedding (‘Learned niche embedding’), which pools all three held-out patients.

##### Model input and training

Labels were embedded with OpenAI `text-embedding-3-large` (3,072 dimensions) of a short descriptive sentence per label: stage (AAH, AIS, MIA or LUAD), the spot’s TACCO cell type, species (human), disease (lung adenocarcinoma) and drug (none). The source token receives the source stage and the source spot’s cell type, and the target token receives the target stage (LUAD). The cell type of the future LUAD spot is unknown at prediction time, so the target cell-type slot was trained under a masking schedule. With probability *p* the slot holds a zero vector (the ‘unknown’ token), and otherwise it holds the text embedding of the paired target spot’s TACCO label. The probability *p* rises linearly from 0 at the first step to 1 at step 40,000. At prediction the slot is always the zero vector, so the model never receives the label of the spot it predicts. Dropout was 0.1. Training ran on one NVIDIA H200 GPU, and Devo spatial has 58.7 million parameters. The reported model is the raw (non-averaged) checkpoint at step 10,000, where *p* = 0.25 and the learning rate was 7.5 × 10^−5^.

##### Prediction

For each held-out source spot the model is given the source expression, source stage and cell type, target stage LUAD, the unknown target cell-type token and, for Devo spatial, the source spot’s six-neighbor mean.

#### Checks of the lung pairs

Each training and evaluation pair links a precursor spot to the LUAD spot of the same patient that the OT coupling assigns to it. Because the two spots come from different lesions, we checked that the pairs link spots of related identity and state. The checks use all 203,788 pairs of training and held-out patients, grouped by transition (AAH→AIS, AAH→LUAD, AIS→LUAD, MIA→LUAD). In each comparison with random pairing, the source spots are kept and the targets are replaced at random. (i) Example pairs are drawn between the precursor and LUAD sections of the held-out patients (Figure S16A). (ii) Cell-type agreement is the fraction of pairs whose source and target spots carry the same TACCO label, compared with the fraction expected if labels were paired at random,

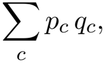

where *p*_*c*_ and *q*_*c*_ are the fractions of source and target spots of type *c* (Figure S16B; for example 0.38 against 0.25 for AIS→LUAD). (iii) Expression similarity within a cell type is the mean cosine similarity between the row-centered expression of a source spot and of its target, over up to 3,000 pairs in which both spots have that type (types with at least 100 such pairs). It is compared with the value for the same source spots paired with randomly permuted targets of that type (Figure S16C; higher for the OT pairs in every cell type). (iv) Composition agreement is the Pearson correlation, over cell types and transitions, between the cell-type fractions among the paired targets and among all spots of the target sections (Figure S16D; *r* = 0.99). It tests that the pairing does not over- or under-sample any cell type of the LUAD lesion. Sampling used a fixed seed (0). Three further checks were computed and are not drawn in the current Figure S16: the Mantel correlation between the Euclidean expression distances among 600 sampled source spots and those among their paired targets; target reuse, the number of distinct target spots divided by the number of pairs per patient and transition; and the transition matrix of source to target cell types (source types with at least 50 pairs), each compared with randomly permuted targets.

#### Baselines for the lung analyses

Linear sc (‘Spatial Devo: model and training’) uses the stage coordinate *u* = 0, 1, 2 and 3 for AAH, AIS, MIA and LUAD and the 179,788 training pairs. Its per-cell-type fit uses the TACCO label of the source spot, the label that Devo also receives, and falls back to the pooled fit for labels with fewer than 50 training pairs. Copy source returns the source spot unchanged (no transition) and is shown in the composition panel. Linear regression (supplementary figures only) maps the concatenation of source expression (1,500 genes), source neighbor mean (1,500 genes), one-hot source stage and one-hot target stage (four stages each) to target expression. All methods are evaluated on the same test pairs.

#### Differentially expressed genes and cell-type groups

For a transition from stage *a* to stage *b*, gene *g* is differentially expressed (DE) when the absolute standardized mean difference between the stages is at least 0.25,

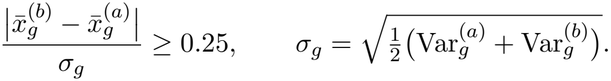

Means and variances use training-patient spots only (spots in a training pair at stage *a* or *b*), so gene selection uses no held-out data. This gives 352 DE genes for AAH→LUAD and 428 for AIS→LUAD. Cell-type-specific DE sets restrict both sides to spots of one type and require at least 50 spots on each side and at least 5 DE genes. A cell-type group is a held-out patient together with a source cell type (the TACCO label of the source spot) with at least 200 source spots, which gives 12 groups in P1 and P3.

#### Population and cell-type transition accuracy

Population transition accuracy measures whether a method predicts the mean expression change of a transition. For each held-out transition, the real change (paired LUAD spot minus source spot) and each method’s predicted change (prediction minus source spot) were averaged over all test pairs. Accuracy is the Pearson correlation between the two mean-change vectors over the transition’s DE genes (Δ-PCC),

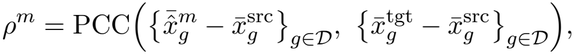

where *m* is the method and *D* the DE set. Because there are two patients, values are shown per patient with their mean, and no test is reported. Cell-type transition accuracy is the same Δ-PCC computed within each of the 12 cell-type groups, with means taken over the group’s spots and the correlation taken over the cell type’s own DE genes. Methods are compared on the same groups by the paired difference, the number of groups improved and a two-sided Wilcoxon signed-rank test.

#### Gene-level spatial maps

Spatial maps use the held-out AIS→LUAD patient (P3; 8,000 test pairs). Each source spot is drawn at its own tissue position and colored by its source (AIS) expression, by the real expression of its paired LUAD spot, or by a method’s prediction. Every map, real or predicted, is smoothed in the same way: each spot’s value is the mean over its 15 nearest source spots. Each map is labeled with the Pearson correlation between its smoothed values and those of the real LUAD map. Each map is colored on its own 1st–99th percentile scale because predicted maps have a smaller amplitude than the real map. Genes were chosen by a fixed rule. Among the 428 AIS→LUAD DE genes, we kept those for which Devo spatial’s smoothed correlation is at least 0.55 and exceeds that of Linear sc (pooled fit), Devo no spatial and copy source by at least 0.02. Among all trios of these genes whose real smoothed maps correlate pairwise at most 0.30 in absolute value, the rule takes the trio with the largest mean margin over the best other method. The three genes shown, *HORMAD1, SMOC2* and *KRT15*, were chosen by this rule when linear regression was the comparison, and all three also pass it with Linear sc. The panel therefore illustrates spatial patterns for which Devo spatial has the highest correlation, and it is not a benchmark. Correlations for every DE gene and method are given in the source data. Figures S17B and S17C compare the map correlation of Devo spatial with that of Linear sc and of Devo no spatial over all DE genes of the AIS→LUAD patient (P3; 428 genes) and of the AAH→LUAD patient (P1; 352 genes). The insets give the number of genes for which Devo spatial is higher and the *P* value of a two-sided Wilcoxon signed-rank test over genes.

#### Cell-type identity of predicted spots

Predicted spots have no measured cell type, so the predictions of every method are labeled by one *k*-nearest-neighbor classifier (*k* = 15, Euclidean distance on the 1,500 log-normalized genes; scikit-learn [9]). It is trained on 60,000 LUAD spots drawn at random (seed 0) from the targets of training pairs, with their TACCO labels, and contains no spot of a held-out patient. The classifier labels the predictions for ‘Predicted LUAD composition’ (Figure 6D).

#### Predicted LUAD composition

For each of the held-out AAH→LUAD (P1) and AIS→LUAD (P3) patients, the predicted LUAD composition of a method is the fraction of its 8,000 predictions assigned to each cell type by the classifier (‘Cell-type identity of predicted spots’). The real composition is the fraction of each TACCO label among the paired LUAD spots. Categories are the cell types with at least 200 real paired LUAD spots in that patient, and all other types are pooled as ‘Other’. Linear sc uses its per-cell-type fit, and copy source passes the source spots themselves through the classifier. Each predicted composition is compared with the real one by the Jensen–Shannon divergence (base 2; 0 is identical, lower is better). Uncertainty was estimated from 1,000 bootstrap resamples of spots, with the same resample for every method. The same classifier applied to the real paired LUAD expression gives a divergence of 0.065 (AAH) and 0.097 (AIS), which is the error of the labeling itself.

#### AT2 state change

This analysis measures how close the predicted states of one source cell type are to their real LUAD states. For each of the held-out AAH→LUAD (P1; 5,860 AT2 source spots) and AIS→LUAD (P3; 3,146) patients, the AT2 source spots, their real paired LUAD spots and each method’s predictions were placed in the space of the 30 principal components of training-patient LUAD spots (genes standardized with their training mean and standard deviation). The distance of a method’s predicted states to the real paired LUAD states is the energy distance in this space, computed on 2,000-spot subsamples and averaged over five seeds. The source states give the distance before any change. Linear sc uses its per-cell-type fit. The panel draws a joint UMAP of 2,500 AT2 source spots per patient (seed 0) with their real targets and the three predictions (Figure S17A).

#### Learned niche embedding

This analysis asks whether the microenvironment embedding learned by Devo spatial, 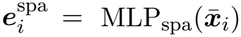 (‘Spatial Devo: model and training’), groups source spots by how they change better than the raw neighbor mean 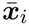 does. For the 8,000 held-out source spots of each held-out patient (P1, P3 and P10), each representation defines the 30 nearest other spots by cosine distance. For each gene, the *k*-nearest-neighbor *R*^2^ measures how well the real change *y*_*i*_ of a spot (paired LUAD spot minus source spot) is predicted by the mean change of its neighbors in a representation,

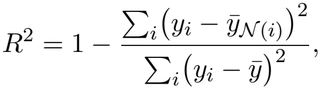

where 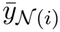 is the mean over the 30 neighbors of spot *i* and 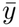 the mean over all spots. *R*^2^ is computed within each patient and averaged over the three patients, for the 1,499 panel genes with a defined score (Figure 6F; color is Δ*R*^2^, learned minus raw). A gene is above the diagonal when the learned embedding gives the larger *R*^2^. Two curated sets summarize the comparison: 23 tumor-progression genes (*S100P, SLPI, LCN2, SPINK1, GDF15, CTSE, PSCA, AKR1B10, ANXA10, DUOXA2, NAPSA, CEACAM5, TFF3, TFF1, TFF2, MUC5B, MUC5AC, AGR2, KRT8, KRT16, CLDN4, MET* and *HSPA1B*) and 15 structural genes of smooth muscle, plasma cells and macrophages (*MYH11, TAGLN, ACTA2, CNN1, DES, LMOD1, PLN, TPM2, ACTG2, SPEG, SYNPO2, SORBS1, IGHA1, IGKC* and *MARCO*). As a control for the effect of training, the same scores were computed for the embedding network with the same architecture at random initialization (seed 0). Figure S17E shows, for P1 and P3 separately, Δ*R*^2^ (embedding minus raw neighbor mean) of the two gene sets for the trained and the randomly initialized embedding. In this panel, *y*_*i*_ is the real LUAD expression of the paired spot in place of the change. The two sets were compared by the number of genes with Δ*R*^2^ > 0, with a two-sided Fisher’s exact test.

#### Weight on spot position in the pairing

This analysis varies the weight *α* on spot coordinates in the OT cost (Figure S17D). The 8,000 test spots of the held-out AIS→LUAD patient (P3) were re-paired with moscot as in ‘Source–target pairs’, on the same subsample, with *α* = 0 (expression only), 0.25, 0.5 (the pairing used everywhere else) and 0.9. The models were not retrained: the same predictions of Devo spatial and Devo no spatial were scored against the targets of each pairing. For each *α* the panel reports the mean, over the 428 DE genes, of the smoothed map correlation with the real paired LUAD map (‘Gene-level spatial maps’), and the share of DE genes for which Devo spatial is closer than Devo no spatial or the precursor map. The precursor map is the map of Linear sc (pooled fit), which shifts each gene by a constant and so has the same smoothed map correlation as the source map. The asterisks mark *P* < 0.05 in a two-sided Wilcoxon signed-rank test over genes of Devo spatial against each reference at that *α*.

#### Statistics for the spatial analyses

All tests are two-sided, except the one-sided Wilcoxon signed-rank test of the own-niche gain. Wilcoxon signed-rank tests (SciPy) pair methods on identical rollouts, groups or rows. Bootstrap tests resample the same groups for both methods. The unit of replication is the rollout (aging section accuracy; *n* = 13), the rollout × group (aging trajectories; *n* = 126), the cell (own-niche gain; one-sided Wilcoxon signed-rank test with Benjamini–Hochberg correction over cell types), the held-out patient (lung population accuracy and composition; *n* = 2, no test) or the patient × cell-type group (lung cell-type accuracy; *n* = 12). Aging rollouts share sections, and lung groups come from two patients, so group-level *P* values describe consistency across groups rather than generalization to new individuals. One training seed was used per model. Spot- and cell-count thresholds were fixed before scoring, and no data were excluded after scoring.

#### Figure-specific analyses of the embryo model

##### Temporal gene programs

Genes were selected on real cells only, over the five mouse stages from E9.5 to E13.5 and the 12 cell types of Task 3. For each cell type and stage, the pseudobulk mean was computed, together with three pseudo-replicate means from disjoint random subsets of cells. A gene was called dynamic in a cell type if it met three conditions: a one-way ANOVA across stages on the pseudo-replicates had a Benjamini–Hochberg false discovery rate below 0.05; the difference between its highest and lowest stage mean was at least 0.40 in log-normalized units; and the gene was detected in at least 10% of the cells of that cell type at one or more stages. Shared genes were dynamic in at least 75% of the cell types, with a mean pairwise Pearson correlation of at least 0.50 between the temporal profiles of those cell types. Specific genes were dynamic in exactly one cell type. For each cell type, the seven specific genes with the largest amplitude were drawn, and cell types with fewer than three specific genes received no block. The panel shows 81 genes (14 shared and 67 specific). The Devo columns are a rollout from real E9.5 cells through four steps to E13.5. For display, each specific gene was centered on the mean of its own cell type over the five stages, and each shared gene was centered within each cell type. Values were then divided by the standard deviation of the centered values of that gene, separately for real and generated data, and the color scale was limited to ±3.

##### Non-monotonic genes

Pairs of a gene and a cell type were selected on real cells with the rule of Task 4. Among the genes that pass the ANOVA and detection filters above in a cell type, the rule keeps those whose five-stage profile has an interior maximum or minimum, both sides of which differ from the extremum by at least 0.30, with the same ordering in each of the three pseudo-replicates. For each gene and direction, the cell type with the largest amplitude was kept. The panel shows the 38 pairs whose extremum lies at E12.5 (28 maxima and 10 minima), so that the reversal occurs in the step to the held-out stage E13.5. Devo values at E13.5 are a one-step prediction from real E12.5 cells. The columns from E9.5 to E12.5 show the real values in both blocks. Each row was standardized across stages, separately for the real and the Devo block.

##### Transition diagrams

The diagrams show the rollout setting of Tasks 5 and 6. For each stage pair, the 12 source and the 12 target cell types with the largest mass in the OT coupling were drawn. The left blocks give the proportions of the 12 source cell types in the OT coupling, renormalized among them, and are identical for all methods. The width of a ribbon is the proportion of its source cell type multiplied by the fraction of cells of that source type that the method assigned to the target type. This fraction is computed over all target cell types, and cells assigned to other target types are pooled into one block. A source cell type for which a method had no generated cell at the source stage sends no ribbon and is hatched. Transition matrices of Devo, STATE and CellFlow were averaged over three training seeds. The numbers above each panel of Figure S5 are `ctmap_row_r` and `offdiag_row_r` of that stage pair under rollout, averaged over seeds.

##### Display of the full benchmark

The Devo bar in Figures S2 and S4 is the latent model of the main figures (described in the next paragraph), trained with three seeds. The value in each panel title is the data ceiling of that metric, obtained by scoring real target cells with the same code. Individual data points are drawn for bars with at most 10 data points. For `profile_r2`, which is unbounded below, the axis is symmetric about zero and scaled to the largest positive bar. Bars and error bars beyond the axis limit are cut and marked with a triangle. The axis of `steer_pairwise` in Figure S4 starts at its chance level of 0.5. For `steer_marker_corr`, the bar is the mean over the five fates hindbrain, forebrain/midbrain, spinal cord, first heart field and second heart field.

##### Latent arm and display of the ablation

In addition to the control and the 16 arms described under *Ablations*, Figures S7 and S8 include the model used in the main figures, which combines stage and *u* dropout with a flow learned in a latent space of 200 dimensions (blue bar). It differs from the stage and *u* dropout arm in one factor and from the control in two. The latent space is described under *Latent space*. All 18 models were trained with three seeds. A metric was averaged over seeds within each data point, and bars show the mean and s.e.m. over data points. For Tasks 3 and 4, the three seeds are the data points. The dashed line marks the mean of the control. Arms with stage and *u* dropout were scored in their deployed conditioning mode. Bars below −1 are cut at −1 and marked with a triangle.

##### Attribution of predicted fates

We studied four progenitor populations whose cells give rise to two fates over one transition: primitive streak at E7.25 (rostral neuroectoderm or nascent mesoderm at E7.5), caudal lateral epiblast at E8.0 (neuromesodermal progenitors or spinal cord at E8.25), neural crest at E8.55 (glia of the peripheral nervous system or osteoblast progenitors at E9.5) and splanchnic mesoderm at E8.0 (second or first heart field at E8.25). For each population, 600 source cells were sampled (567 for splanchnic mesoderm). The fate bias of a source cell is the fraction of its descendants in the optimal-transport trajectories that belong to the first fate, among its descendants in either fate.

The predicted fate was read from the generated cell with a fate score, which summarizes the expression of the genes that differ between the two fates. The standardized mean difference (SMD) of every gene between the two fates was computed from 4,000 real cells of each fate, and the genes with |SMD| ≥ 0.5 formed the readout. The fate score is the mean over the readout genes of the expression divided by its standard deviation, with the sign of the SMD. Predictions used the latent model with 20 Euler steps and a starting noise that was fixed for each cell. The target cell type was set to unknown, so that the fate was not given to the model.

The fate score was attributed to the expression of the genes of the source cell with Integrated Gradients [14]. The baseline was the mean of all source cells of the population, the path integral used 16 midpoints along the straight path from the baseline to the cell, and gradients were taken through all integration steps. Three values were derived for each gene. The importance is the mean absolute attribution over cells. The direction is the sign of the Spearman correlation over cells between the deviation of the gene from the baseline and its attribution. The signed attribution is the product of the importance and the direction. Values are means over the three training seeds.

For the perturbation test, the expression of one gene was raised by one standard deviation, or lowered by one standard deviation and floored at zero, in all source cells. The perturbed gene was removed from the readout, and the shift of the mean fate score was divided by the difference in fate score between the real cells of the two fates. The ten genes with the largest importance inside the readout, the ten with the largest importance outside it, and 30 random genes of matched expression were tested in each population.

Known regulators were taken from the literature after the attributions had been inspected. A regulator was counted as not used when the absolute value of its signed attribution was below 5% of the largest importance among the 1,925 panel genes in that population (both averaged over three seeds).

As a selection-free check, Gene Ontology biological-process terms (`GO_Biological_Process_2023`) whose names contained developmental keywords (neural plate, neural tube, neuroectoderm, mesoderm, gastrulation, epithelial to mesenchymal transition, canonical Wnt, BMP signaling, neural crest, glial, Schwann, osteoblast, ossification, heart field, heart tube, cardiac muscle cell differentiation, somite and spinal cord) and contained at least five panel genes were tested (33 terms per population). For each term, the signed attributions of its genes were compared with those of all other panel genes by a two-sided Mann–Whitney U test, with Benjamini–Hochberg correction across the 33 terms within each population.

#### Experimental validation of Devo

##### Differentiation of *Ngn2-*induced neurons in combination with morphogen patterning

To evaluate Devo’s predictive capacity, we differentiated excitatory cortical layer 2/3 neurons by overexpression of the neuronal transcription factor *Neurogenin-2 (Ngn2*), which has been shown to convert iPSCs into mature excitatory cortical neurons (Zhang *et al. 2013*). Wild-type human iPSCs (hiPSCs) containing an integrated *Ngn2* cassette under a doxycycline-inducible TET-controlled promoter were plated on growth factor-reduced Matrigel-coated plates (Corning, 354230) and cultured in StemFlex medium (Thermo Fisher Scientific, A3349401). On Day (-1), the dox-inducible hiPSCs were passaged onto Matrigel-coated plates using Accutase (Sigma, A6964) and plated in StemFlex medium supplemented with 1:100 RevitaCell (Thermo Fisher Scientific, A2644501). On Day (0), the medium was replaced with StemFlex medium supplemented with 4 μg/ml doxycycline (Sigma D5207). On Day (1), the medium was switched to neuronal induction medium containing advanced DMEM/F12 (Thermo Fisher Scientific, 12634010), 1% N-2 supplement (Thermo Fisher Scientific, 17502048), 1% MEM-NEAA (Thermo Fisher Scientific, 11140050), 1 μg/ml laminin (Sigma L2020), and 4 μg/ml doxycycline. Two combinations of growth factors were freshly added to this base medium to test two RNA expression profiles after neuronal induction. The first iNeuron combination (iN1) included 10 ng/ml BDNF and 10 ng/ml NT3, the classical growth factors for the differentiation and maintenance of cortical neurons. The second iNeuron combination (iN2) included the same concentrations of BDNF and NT3 and, in addition, 200 ng/ml Shh and 100 ng/ml FGF8, which have been shown to minimally redirect NGN2-induced neuron (NGN2-iN) identity when added post-induction (Lin *et al*. 2023). On Day (3), the base medium was switched to 1:1 Neurobasal (Thermo Fisher Scientific 21103049) and DMEM/F12 (Thermo Fisher Scientific 10565018), 2% B-27 supplement (Thermo Fisher Scientific 12587010), and 1% GlutaMAX (Thermo Fisher Scientific 35050061), with freshly added growth factors. Shh at 200 ng/ml was replenished every day in the iNeuron combination 2 condition, and the remaining growth factors were added every 48 h at each medium change from Day (1) onward. The cells were maintained for 21 days to mature.

##### Bulk RNA sequencing

Undifferentiated dox-inducible human iPSCs and differentiated iNeuron samples (dox-iPSC, iN1, iN2, n=3) were harvested for RNA extraction after 21 days of differentiation. The samples were washed with phosphate-buffered saline, and the cells were dissociated with Accutase. The cells were then centrifuged for 4 min at 1000 rpm, and the cell pellet was resuspended in 800 μl QIAzol lysis reagent (Qiagen, 79306). The samples were frozen at -80°C and later purified using RNeasy Mini kit50 (Qiagen, 74104). Briefly, 800 μl of cell lysate was thawed at room temperature, 160 μl chloroform (Fisher Scientific, ICN19400225) was added, and the samples were shaken vigorously for 15 s. The samples were incubated for 2–3 min at room temperature and then centrifuged at 12,000 × *g* for 15 min at 4°C. The aqueous phase was collected into a new tube and mixed with an equal volume of 70% molecular-grade ethanol. The samples were mixed, transferred to an RNeasy Mini spin column with a collection tube, and centrifuged for 15 s at 8000 × *g*. The flow-through was discarded. The samples were washed with RW1 buffer once and RPE buffer twice, according to the RNeasy Mini kit50 instructions, followed by a dry spin. The samples were eluted in RNase-free water and evaluated for RNA quality using a NanoDrop and a Bioanalyzer (Molecular Pathology Core, CUIMC). All RIN values were >9. Library preparation and bulk RNA sequencing were performed by the JP Sulzberger Columbia Genome Center. mRNA was enriched from total RNA by poly-A pulldown, and standard libraries were prepared using the TruSeq Stranded mRNA Library Prep Kit (Illumina). Next-generation sequencing was performed at ∼40 million reads per sample with 75 bp paired-end reads.

## Supplemental Figures

**Table S1.** Mice of the aging atlas and the train/test split. One coronal section per mouse. Held-out mice never enter a training pair. Training transitions link consecutive training mice within a batch, with bridges 1 → 11, 53 → 61 and 75 → 93 that skip held-out mice (13 transitions, 943,700 pairs, every cell of each source section).

| Mouse | Batch | Age (months) | Cells | Role |
|---|---|---|---|---|
| 53 | B | 3.4 | 73,309 | training |
| 1 | A | 3.8 | 62,296 | training |
| 57 | B | 4.3 | 79,824 | held out (rollout start) |
| 7 | A | 5.4 | 68,707 | held out (rollout start) |
| 61 | B | 6.6 | 78,862 | training |
| 11 | A | 9.8 | 68,661 | training |
| 14 | A | 12.9 | 80,194 | training |
| 19 | A | 15.5 | 65,870 | training |
| 70 | B | 15.8 | 72,453 | training |
| 75 | B | 18.8 | 86,801 | training |
| 80 | B | 19.8 | 86,061 | held out |
| 30 | A | 21.4 | 61,534 | training |
| 33 | A | 23.5 | 66,538 | training |
| 86 | B | 24.6 | 85,027 | held out |
| 38 | A | 26.7 | 59,404 | training |
| 93 | B | 28.5 | 85,137 | training |
| 42 | A | 30.9 | 66,416 | training |
| 97 | B | 32.6 | 82,641 | training |
| 46 | A | 33.2 | 49,634 | held out |
| 101 | B | 34.5 | 73,775 | training |
| Total (20 mice) |  |  | 1,453,144 |  |

**Table S2.** Cell types of the two spatial datasets. Left, lung adenocarcinoma progression (Visium): dominant cell type per spot assigned by TACCO against a 19-type CZ CELLxGENE lung reference, over all 627,092 spots of the 25 patients. Right, mouse brain aging (MERFISH): atlas cell types and brain regions over all 1,453,144 cells of the 20 mice. Aging models are told the cell type only; regions are used to group cells for scoring. Cell type × region groups used for scoring are those with enough cells (Methods).

| **Lung, spot cell type** |  |
| Cell type | Spots |
|---|---|
| AT2 | 293,219 |
| Plasma cell | 86,873 |
| Smooth muscle | 65,556 |
| AT1 | 44,954 |
| Fibroblast | 36,765 |
| Endothelial | 36,607 |
| Myeloid | 14,437 |
| Ciliated | 12,433 |
| Secretory | 10,869 |
| Epithelial (other) | 7,168 |
| Basal | 6,912 |
| Neutrophil | 2,481 |
| Mast cell | 2,263 |
| Dendritic cell | 2,054 |
| NK cell | 1,267 |
| B cell | 1,139 |
| CD4 T cell | 1,081 |
| T cell (other) | 656 |
| CD8 T cell | 358 |
| Total (19 types) | 627,092 |
| **Aging, cell type** |  |
| Cell type | Cells |
| Inhibitory neuron | 336,305 |
| Excitatory neuron | 311,370 |
| Oligodendrocyte | 222,730 |
| Astrocyte | 150,638 |
| Medium spiny neuron | 124,244 |
| Endothelial | 122,381 |
| Microglia | 55,514 |
| OPC | 35,452 |
| Pericyte | 28,257 |
| VLMC | 28,234 |
| VSMC | 14,676 |
| Ependymal | 7,592 |
| Macrophage | 6,389 |
| Neuroblast | 3,823 |
| Neural stem cell | 2,582 |
| Neutrophil | 1,175 |
| T cell | 1,042 |
| B cell | 740 |
| Total (18 types) | 1,453,144 |
| **Aging, brain region (scoring only)** |  |
| Region | Cells |
| CTX_L2/3, cortex layers 2/3 | 413,355 |
| STR_CP/ACB, caudoputamen and nucleus accumbens | 409,970 |
| STR_LS/NDB, lateral septum and diago-nal band nucleus | 215,985 |
| CTX_L4/5/6, cortex layers 4–6 | 198,520 |
| CC/ACO, corpus callosum and anterior commissure | 117,875 |
| CTX_L1/MEN, cortex layer 1 and meninges | 77,851 |
| VEN, ventricles | 19,588 |

**Table S3.** Optimal-transport solver settings per stage pair. Couplings were computed with moscot 0.5.0 over the ott-jax 0.6.0 backend, with entropic regularization *ε* = 0.005, squared-Euclidean ground cost on a CCA-corrected joint principal-component embedding, uniform marginals, and *ρ*_*b*_ = 0.99995 throughout. The unbalancedness parameter *ρ*_*a*_ was set per stage pair for mouse and left at its default of 0.95 for all other pairs. *n*_min_ is the number of cells in the smaller of the two stages; pairs with *n*_min_ > 2500 were solved by low-rank Sinkhorn (rank 2000, batch size 3000), the remainder exactly at full rank.

| Species | Stage pair | *ρ<sub>a</sub>* | *n*<sub>min</sub> | Solver |
|---|---|---|---|---|
| Mouse | E3.5 → E4.5 | 0.99 | 67 | full rank |
|  | E4.5 → E5.25 | 0.98 | 67 | full rank |
|  | E5.25 → E5.5 | 0.99 | 331 | full rank |
|  | E5.5 → E6.25 | 0.92 | 321 | full rank |
|  | E6.25 → E6.5 | 0.985 | 321 | full rank |
|  | E6.5 → E6.75 | 0.9 | 2,075 | full rank |
|  | E6.75 → E7.0 | 0.3 | 2,075 | full rank |
|  | E7.0 → E7.25 | 0.65 | 13,537 | low-rank |
|  | E7.25 → E7.5 | 0.9 | 10,994 | low-rank |
|  | E7.5 → E7.75 | 0.82 | 10,994 | low-rank |
|  | E7.75 → E8.0 | 0.93 | 14,493 | low-rank |
|  | E8.0 → E8.25 | 0.996 | 15,935 | low-rank |
|  | E8.25 → E8.5a | 0.96 | 15,935 | low-rank |
|  | E8.5a → E8.5b | 0.99 | 16,909 | low-rank |
|  | E8.5b → E9.5 | 0.98 | 20,000 | low-rank |
|  | E9.5 → E10.5 | 0.68 | 20,000 | low-rank |
|  | E10.5 → E11.5 | 0.8 | 20,000 | low-rank |
|  | E11.5 → E12.5 | 0.9 | 20,000 | low-rank |
|  | E12.5 → E13.5 | 0.95 | 20,000 | low-rank |
| Zebrafish | hpf3.3 → hpf3.8 | 0.95 | 200 | full rank |
|  | hpf3.8 → hpf4.3 | 0.95 | 200 | full rank |
|  | hpf4.3 → hpf4.8 | 0.95 | 1,158 | full rank |
|  | hpf4.8 → hpf5.3 | 0.95 | 1,467 | full rank |
|  | hpf5.3 → hpf6 | 0.95 | 5,716 | low-rank |
|  | hpf6 → hpf7 | 0.95 | 4,101 | low-rank |
|  | hpf7 → hpf8 | 0.95 | 4,101 | low-rank |
|  | hpf8 → hpf9 | 0.95 | 5,442 | low-rank |
|  | hpf9 → hpf10 | 0.95 | 5,442 | low-rank |
|  | hpf10 → hpf11 | 0.95 | 1,614 | full rank |
|  | hpf11 → hpf12 | 0.95 | 1,614 | full rank |
|  | hpf12 → hpf14 | 0.95 | 4,001 | low-rank |
|  | hpf14 → hpf18 | 0.95 | 4,001 | low-rank |
|  | hpf18 → hpf24 | 0.95 | 6,962 | low-rank |
| Human | CS12 → CS13-14 | 0.95 | 20,000 | low-rank |
|  | CS13-14 → CS15-16 | 0.95 | 20,000 | low-rank |

**Figure S1.**
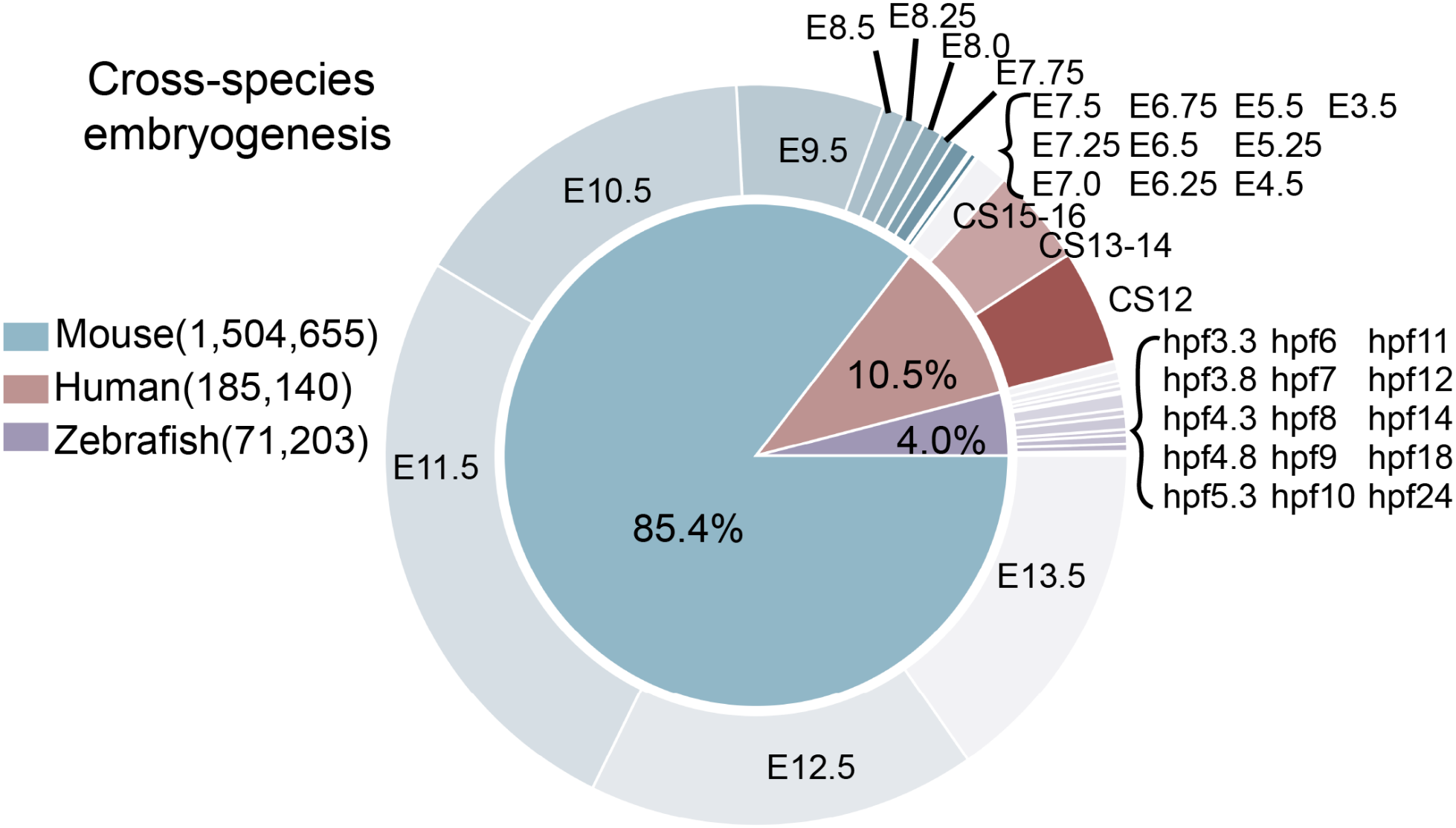
Cross-species embryogenesis data atlas, related to Figure 1. Donut plot summarizing 1,760,998 single-cell transcriptomes collected across mouse, human and zebrafish embryogenesis. The inner sectors show the species-level composition of the dataset, with mouse contributing 85.4% of cells, human 10.5% and zebrafish 4.0%. The outer ring further stratifies each species by developmental time point, spanning mouse embryonic days E3.5–E13.5, human Carnegie stages CS12–CS16 and zebrafish 3.3–24 hours post-fertilization. Cell numbers for each species are shown in the legend.

**Figure S2.**
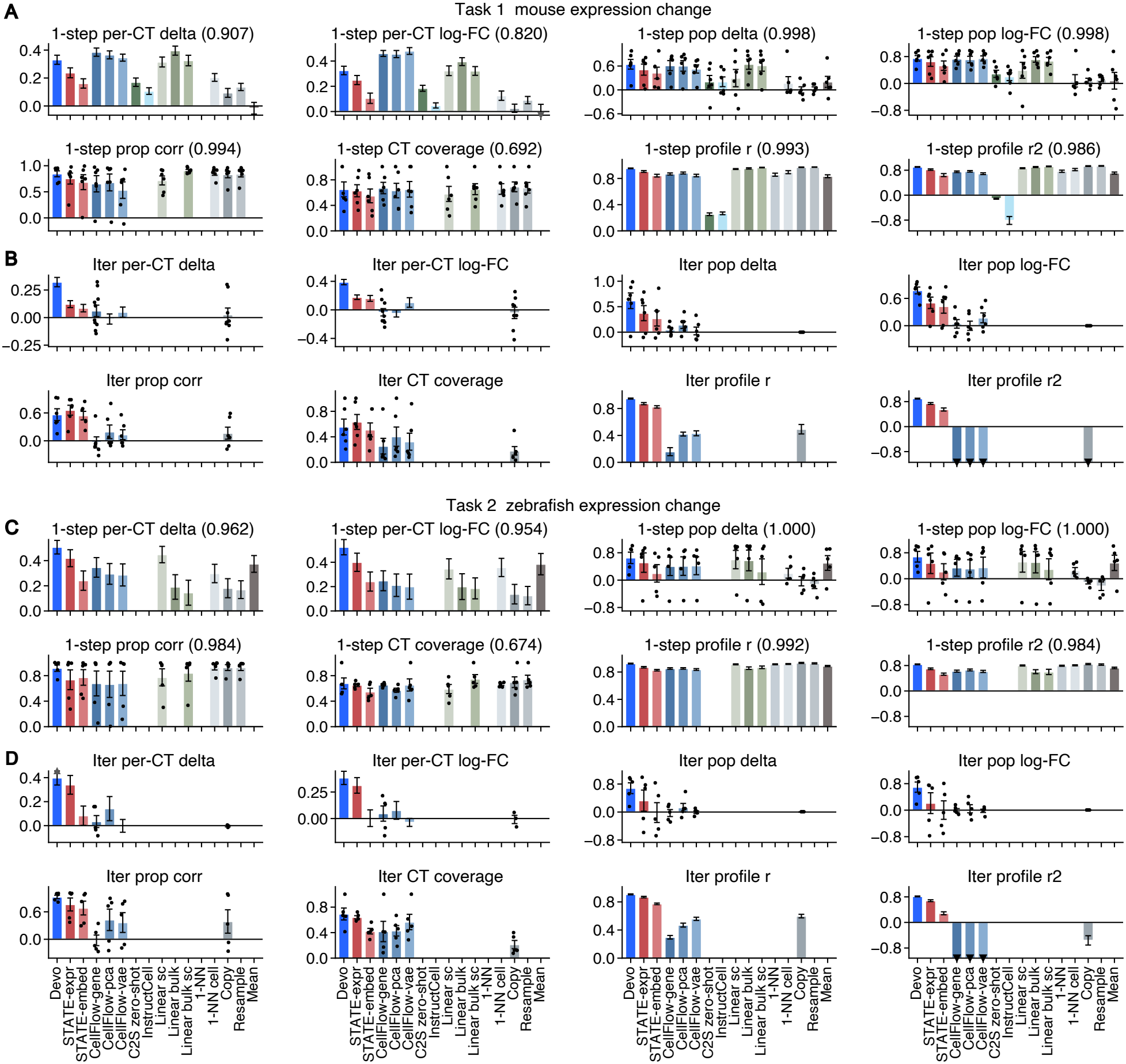
Benchmark of expression-change prediction at held-out stages, related to Figure 2. **(A–D)** All metrics of Task 1 in mouse (A and B) and Task 2 in zebrafish (C and D) for Devo and 15 other methods, under one-step prediction (A and C) and rollout (B and D). Under rollout, only methods that can take their own output as input are shown. Bars show the mean and error bars the s.e.m. over data points, and dots show the data points where *n* ≤ 10. Data points are held-out stages for the population, proportion and coverage metrics (*n* = 6 in mouse and 5 in zebrafish) and held-out stage × cell type pairs for the per-cell-type and profile metrics (*n* differs between methods). Values of Devo, STATE and CellFlow are means over three training seeds. The number in a panel title is the score of real target cells. Triangles mark bars and error bars that are cut at the axis limit. Metrics are defined in Methods.

**Figure S3.**
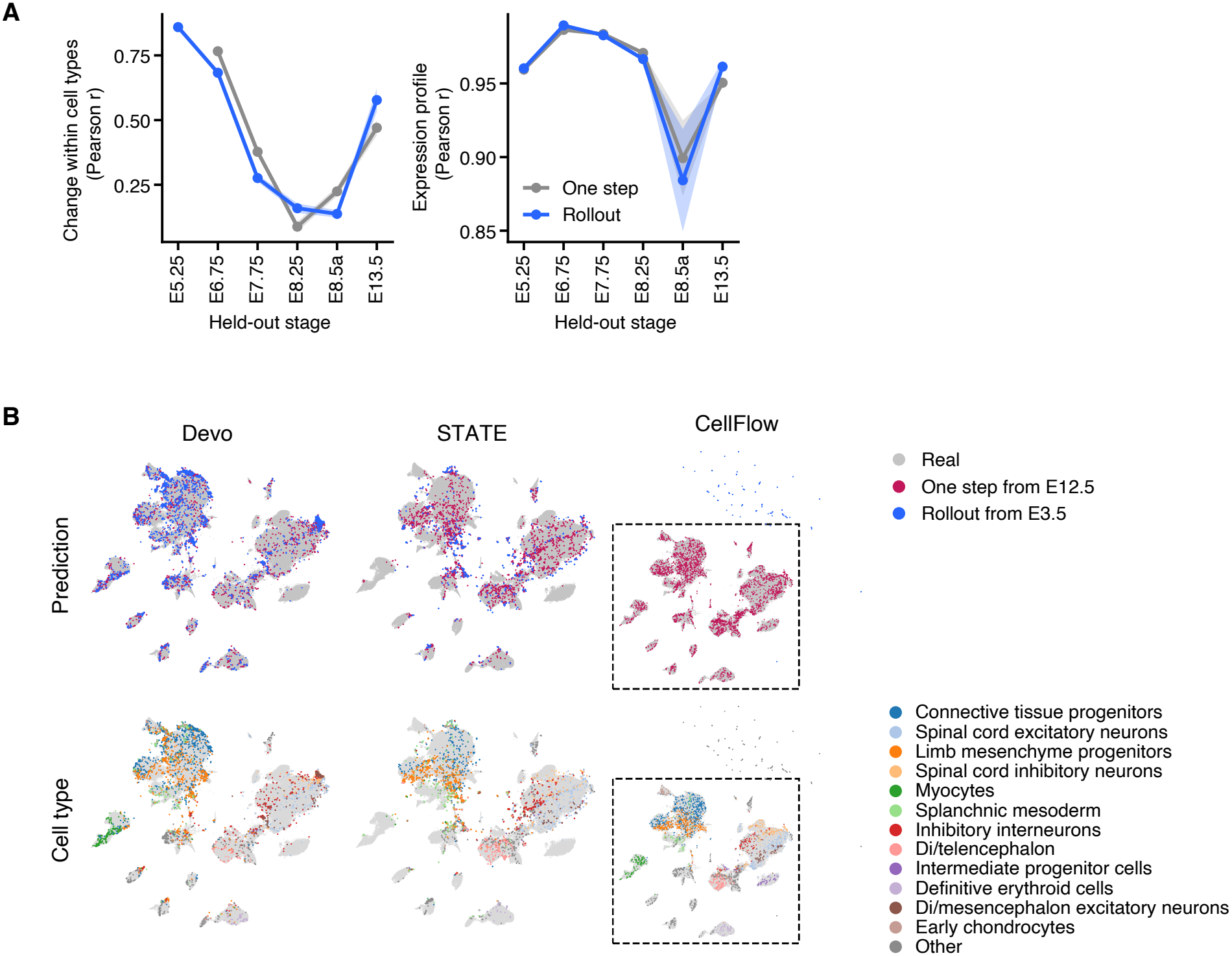
Rollout of Devo, STATE and CellFlow across mouse embryogenesis, related to Figure 2. **(A)** Accuracy of Devo at the six held-out mouse stages for one-step prediction from the real preceding stage and for rollout from E3.5, which reaches these stages after 2, 6, 10, 12, 13 and 18 steps. Left, Pearson correlation of the predicted change within cell types; right, Pearson correlation of the expression profile. Lines show the mean and bands the s.e.m. over three training seeds. The one-step value of the left panel is not defined at E5.25, because no cell type has at least 30 real cells at the preceding stage. **(B)** t-SNE of real cells at E13.5 together with cells generated by each method in one step from E12.5 or by rollout from E3.5 (*n* = 2,500 cells per method and mode; one training seed). Top, real cells (gray) and generated cells; bottom, generated cells colored by their assigned cell type, over real cells in gray. Devo and STATE share axis limits. CellFlow is shown on a larger range, and the dashed box marks the limits of the other two columns.

**Figure S4.**
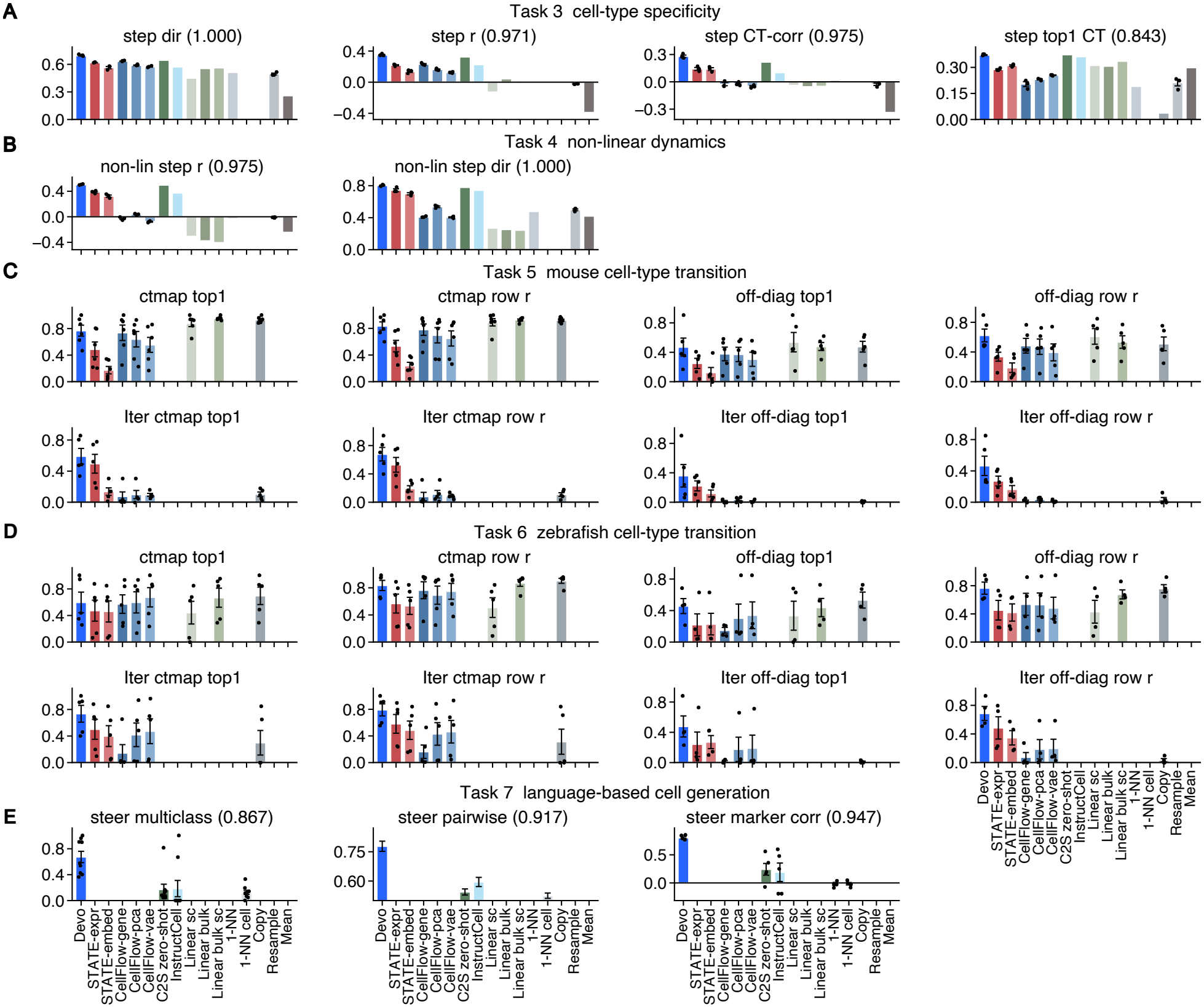
Benchmark of cell-type specificity, non-linear dynamics, cell-type transitions and language-based generation, related to Figure 2. **(A–E)** All metrics of Task 3 (A), Task 4 (B), Task 5 in mouse (C), Task 6 in zebrafish (D) and Task 7 (E). Methods, bars, error bars, dots and panel titles are as in Figure S2. In (C) and (D), the upper row shows one-step prediction and the lower row shows rollout. Data points are training seeds in (A) and (B) (*n* = 3 for Devo, STATE and CellFlow; the other methods have one value, except Resample with three), held-out stage pairs in (C) and (D) (*n* = 4 to 6), and specified fates or fate pairs in (E) (*n* = 9, 42 and 5 for the three metrics). A method without a bar is not defined for that metric (Methods).

**Figure S5.**
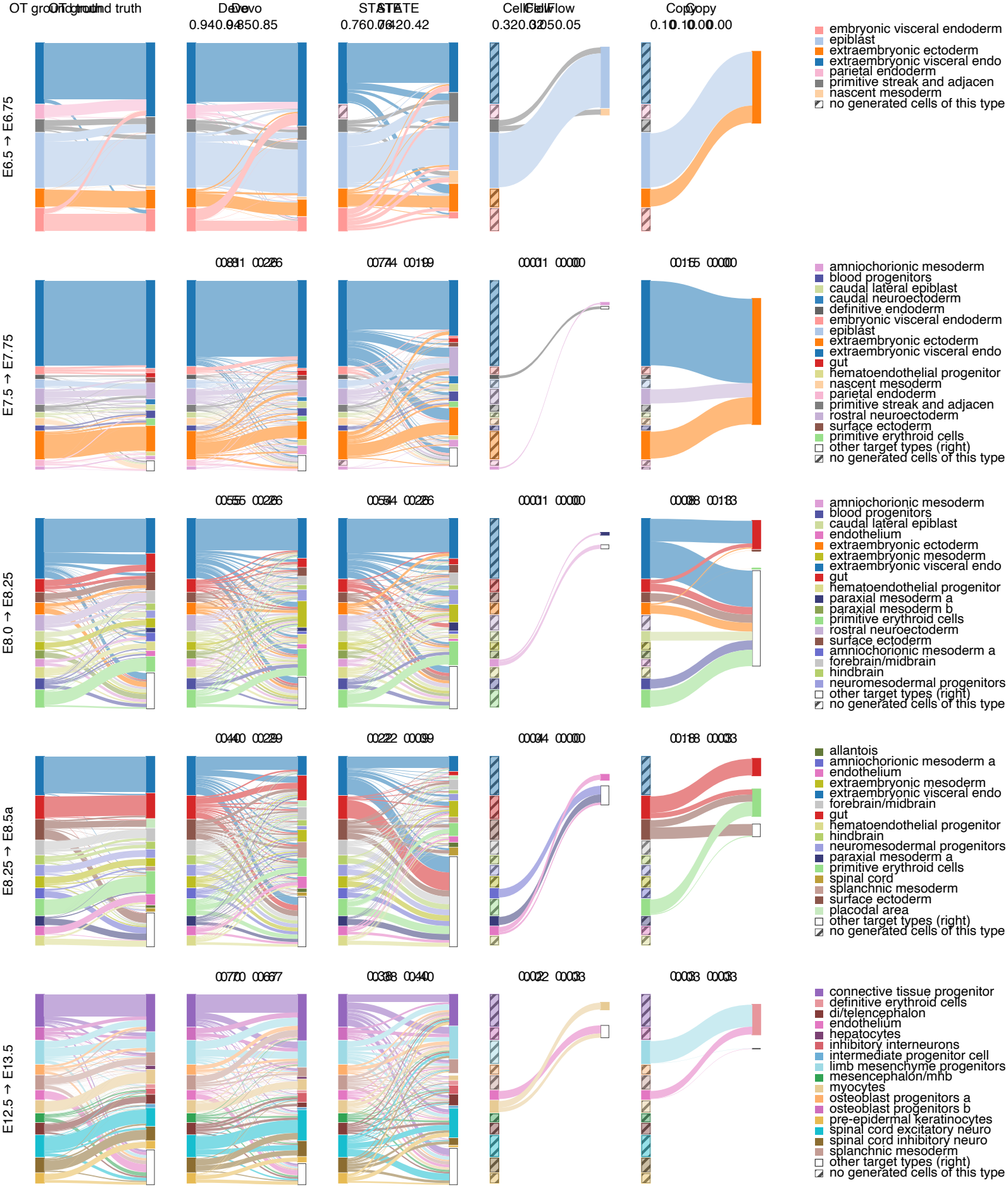
Cell-type transitions under rollout at held-out mouse stages, related to Figure 2. Transitions between source and target cell types at five held-out mouse stage pairs (rows), in the optimal-transport reference and as generated by four methods under rollout (columns). Left blocks show the 12 most abundant source cell types at their proportions in the reference and are the same in every column. The width of a ribbon is the fraction of that source type assigned to each target type. The two numbers above a panel are the correlation of the transition map with the reference over all transitions (left) and after removal of the transitions that keep the cell type (right). Maps of Devo, STATE and CellFlow are means over three training seeds.

**Figure S6.**
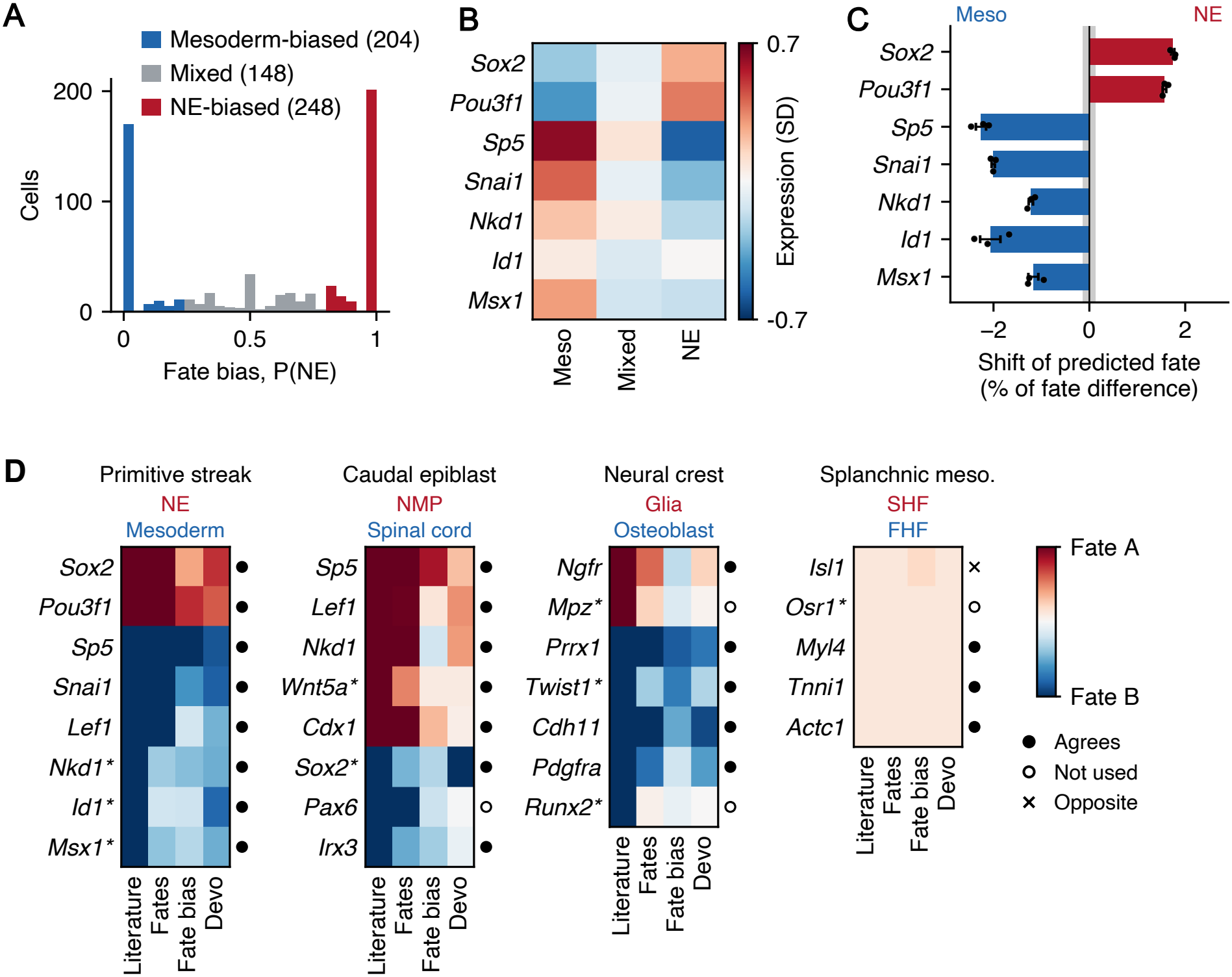
Genes that Devo uses to route progenitors between fates, related to Figure 2. **(A)** Fate bias of primitive streak cells at E7.25 (*n* = 600): the fraction of the descendants of each cell, in the optimal-transport trajectories, that become rostral neuroectoderm (NE) and not nascent mesoderm. **(B)** Expression of seven regulators in the cells grouped by fate bias, shown as the difference from the mean of all cells in units of the s.d. over cells. **(C)** Shift of the predicted fate when a gene is raised by one s.d. compared with lowered by one s.d. in the input, as a percentage of the difference between the two fates. Bars show the mean and error bars the s.e.m. over three training seeds (dots). The gray band shows the median absolute shift for random genes. **(D)** Known regulators of four fate decisions. Columns show the direction reported in the literature, the difference in expression between real cells of the two fates (standardized mean difference, from −1 to 1), the Spearman correlation between expression and fate bias in the source cells (from −0.5 to 0.5), and the attribution by Devo relative to the largest attribution in that population (from −1 to 1). Asterisks mark genes outside the gene set that defines the predicted fate. NMP, neuromesodermal progenitors; SHF and FHF, second and first heart field.

**Figure S7.**
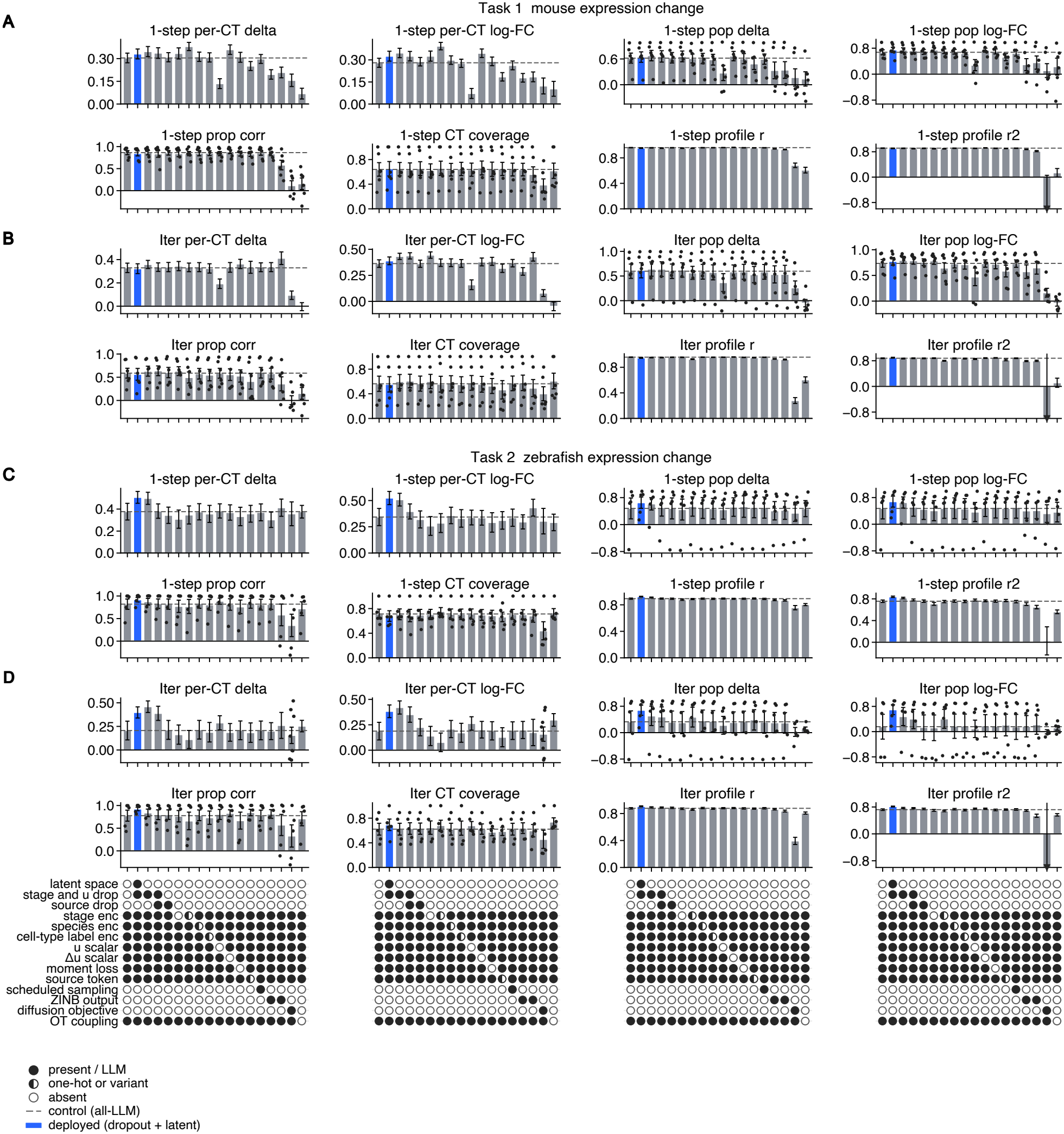
Component ablation on the expression-change tasks, related to Figure 2. **(A–D)** All metrics of Task 1 in mouse (A and B) and Task 2 in zebrafish (C and D), under one-step prediction (A and C) and rollout (B and D), for 18 Devo models. The matrix below the bars gives the components of each model. Each model was trained with three seeds, and values are means over seeds. Bars show the mean and error bars the s.e.m. over data points, which are defined as in Figure S2 (*n* = 6 stages in mouse and 5 in zebrafish; *n* of stage × cell type pairs differs between models). Dots show the data points where *n* ≤ 10. Triangles mark bars that are cut at the axis limit.

**Figure S8.**
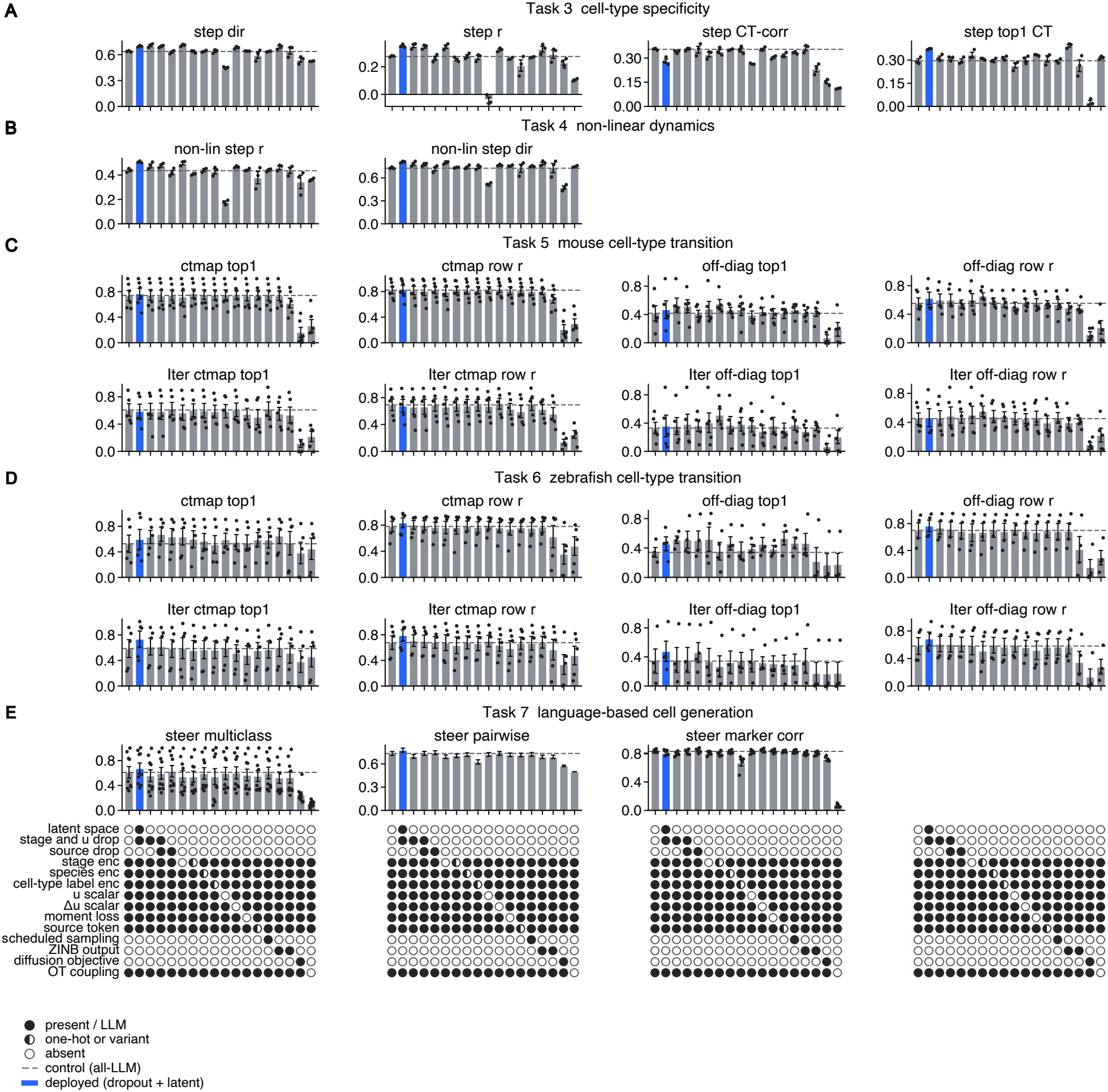
Component ablation on the specificity, dynamics, transition and generation tasks, related to Figure 2. **(A–E)** All metrics of Task 3 (A), Task 4 (B), Task 5 in mouse (C), Task 6 in zebrafish (D) and Task 7 (E) for the 18 models of Figure S7. Bars, error bars, dots and the matrix are as in Figure S7. Data points are the three training seeds in (A) and (B), held-out stage pairs in (C) and (D) (*n* = 4 to 6), and specified fates or fate pairs in (E) (*n* = 9, 42 and 5 for the three metrics).

**Figure S9.**
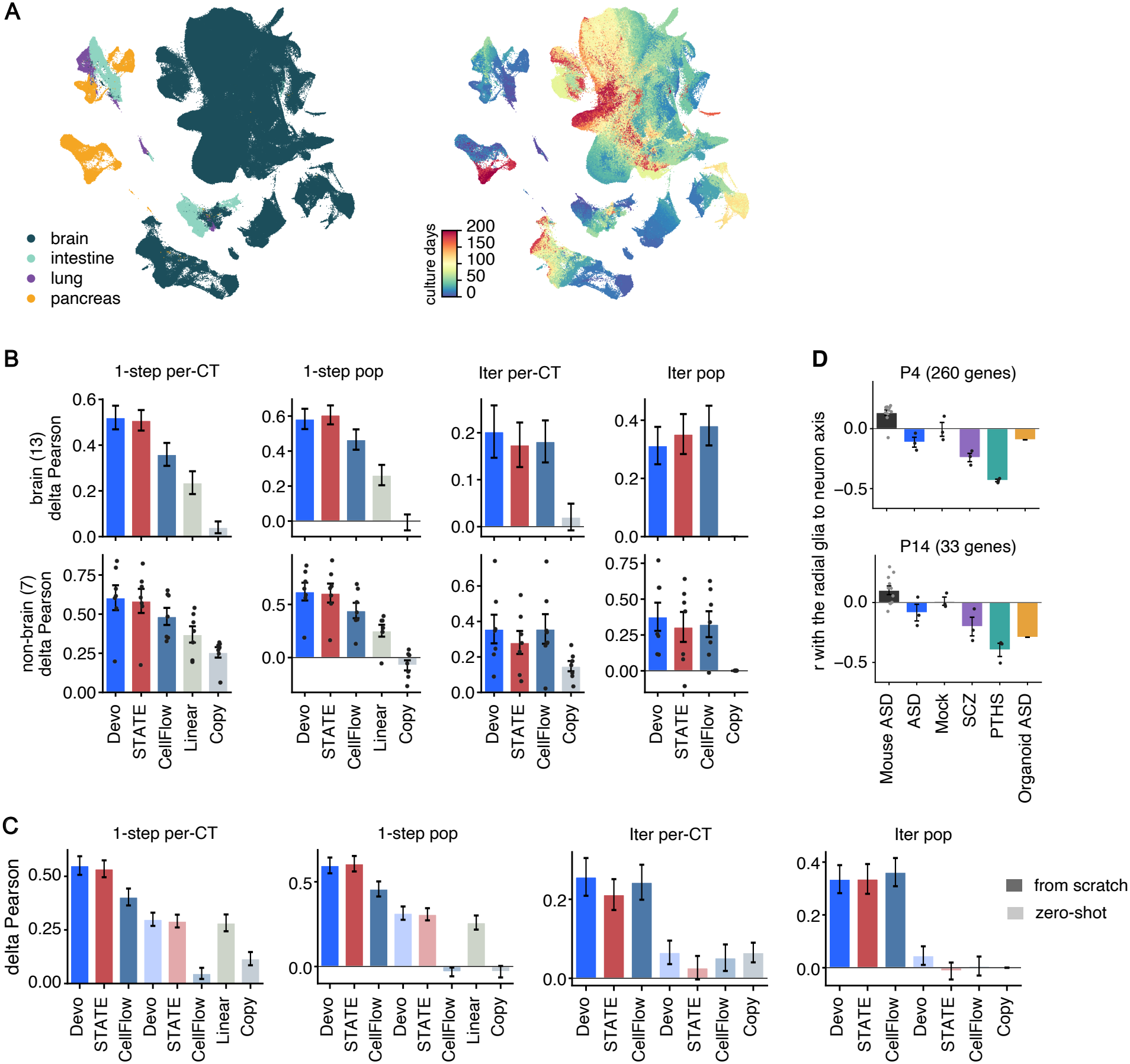
Organoid benchmark by training regime and organ, and the ASD effect at postnatal stages, related to Figure 3. **(A)** UMAP of the organoid atlases (*n* = 100,000 cells drawn at random), colored by organ (left) and by culture day (right; values above 200 days are shown as 200). **(B)** Pearson correlation between the predicted and the measured change in expression for held-out organoid studies, for models trained on organoids from random initialization, shown separately for brain (n = 13 studies) and non-brain (n = 7) organoids. The change is scored within cell types (per-CT) or over all cells (pop), for one-step (1-step) and iterative (Iter) prediction. Dots are studies. **(C)** As in (B) for all 20 held-out studies, for models trained on organoids from random initialization (from scratch) or on embryos only (zero-shot). **(D)** Pearson correlation between each effect and the radial glia-to-neuron axis at P4 and P14, over the genes tested at each stage. Dots are mouse genotypes (Mouse ASD, n = 11) or training seeds (ASD, Mock, SCZ and PTHS tokens, n = 3); Organoid ASD is a single value. SCZ, schizophrenia; PTHS, Pitt–Hopkins syndrome. Bars show the mean and error bars the s.e.m. In (B) and (C), the iterative panels show only the methods that can take their own output as input.

**Figure S10.**
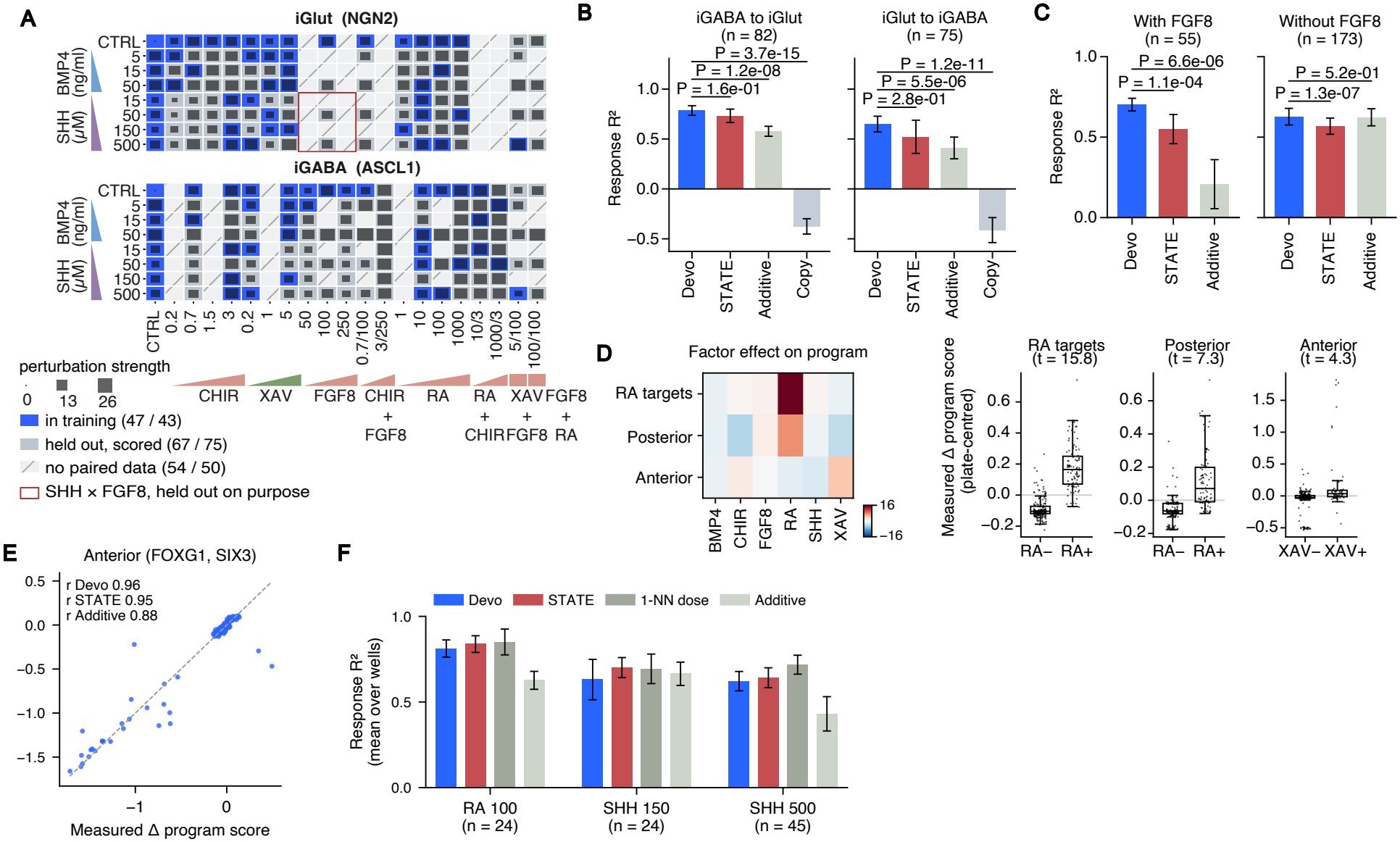
Design of the morphogen screen and further tests of the predicted responses, related to Figure 4. **(A)** Cocktails of the screen in iGlut (top) and iGABA (bottom) neurons. Rows are doses of BMP4 or SHH and columns are doses of the other factors. The area of each inner square shows the distance between the mean expression of the cocktail and that of the control cells of the same plate. Counts in the key are given for iGlut / iGABA. **(B)** Response R^2^ of cocktails that were held out in one induction background and present in training in the other. Copy, the response measured in the other background. **(C)** Response R^2^ of held-out combinations in five-fold cross-validation over factor sets, for combinations with or without FGF8. **(D)** Left, *t* statistic of the presence of each factor in a linear model of the measured change in program score (n = 282 wells). Right, measured change in program score of wells without or with RA (n = 189 and 93) or XAV (n = 215 and 67). Boxes show the median and interquartile range, and whiskers extend to 1.5 times the interquartile range; dots are wells. **(E)** As in Figure 4C, for the anterior program (n = 162 wells). **(F)** Response R^2^ of cocktails that contain a dose level absent from all training cocktails (n = 16 for 1-NN dose at RA 100). In (B), (C) and (F), bars show the mean and error bars the s.e.m. over wells. *P* values are from two-sided paired Wilcoxon signed-rank tests against Devo. Devo values are means over three training seeds.

**Figure S11.**
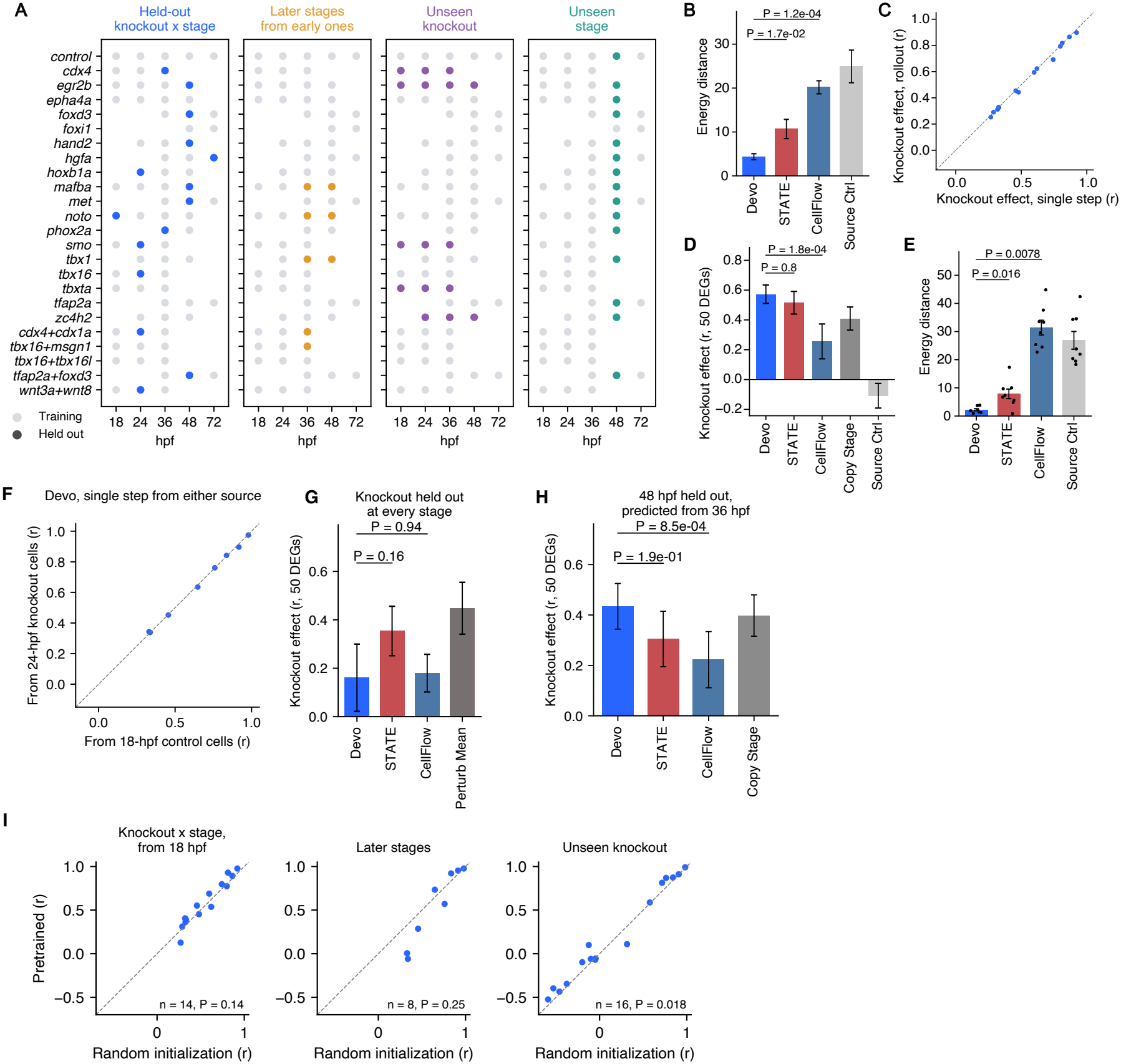
Held-out designs and further evaluations of the zebrafish knockout benchmark, related to Figure 4. **(A)** The four held-out designs. Each dot is one knockout–stage combination of the atlas. **(B and E)** Energy distance between generated and measured cells, for the held-out knockout–stage combinations predicted from 18-hpf control cells (B, *n* = 14) and for the later stages of the five knockouts that were present in training up to 24 hpf (E, *n* = 8). **(C)** Knockout effect of Devo with rollout through the intermediate stages against the single-step prediction, for the combinations in (B). **(D)** Knockout effect for the held-out knockout–stage combinations predicted from control cells of the target stage (*n* = 15). **(F)** Knockout effect of Devo for the combinations in (E), predicted from knockout cells at 24 hpf against the prediction from 18-hpf control cells. **(G)** Knockout effect for five knockouts that were held out at every stage, predicted from control cells of the target stage (*n* = 16 knockout–stage combinations). **(H)** Knockout effect for the conditions held out at 48 hpf, predicted from cells of the same knockout at 36 hpf (*n* = 14 knockout–stage combinations). **(I)** Knockout effect of Devo initialized from the embryo-pretrained model against Devo trained from random initialization, in three designs. The knockout effect is scored as in Figure 4E. Bars show the mean and error bars the s.e.m. over combinations; each dot is one combination. *P* values are from two-sided Wilcoxon signed-rank tests, against Devo in (B), (D), (E), (G) and (H). Results of Devo, STATE and CellFlow are means over three training seeds.

**Figure S12.**
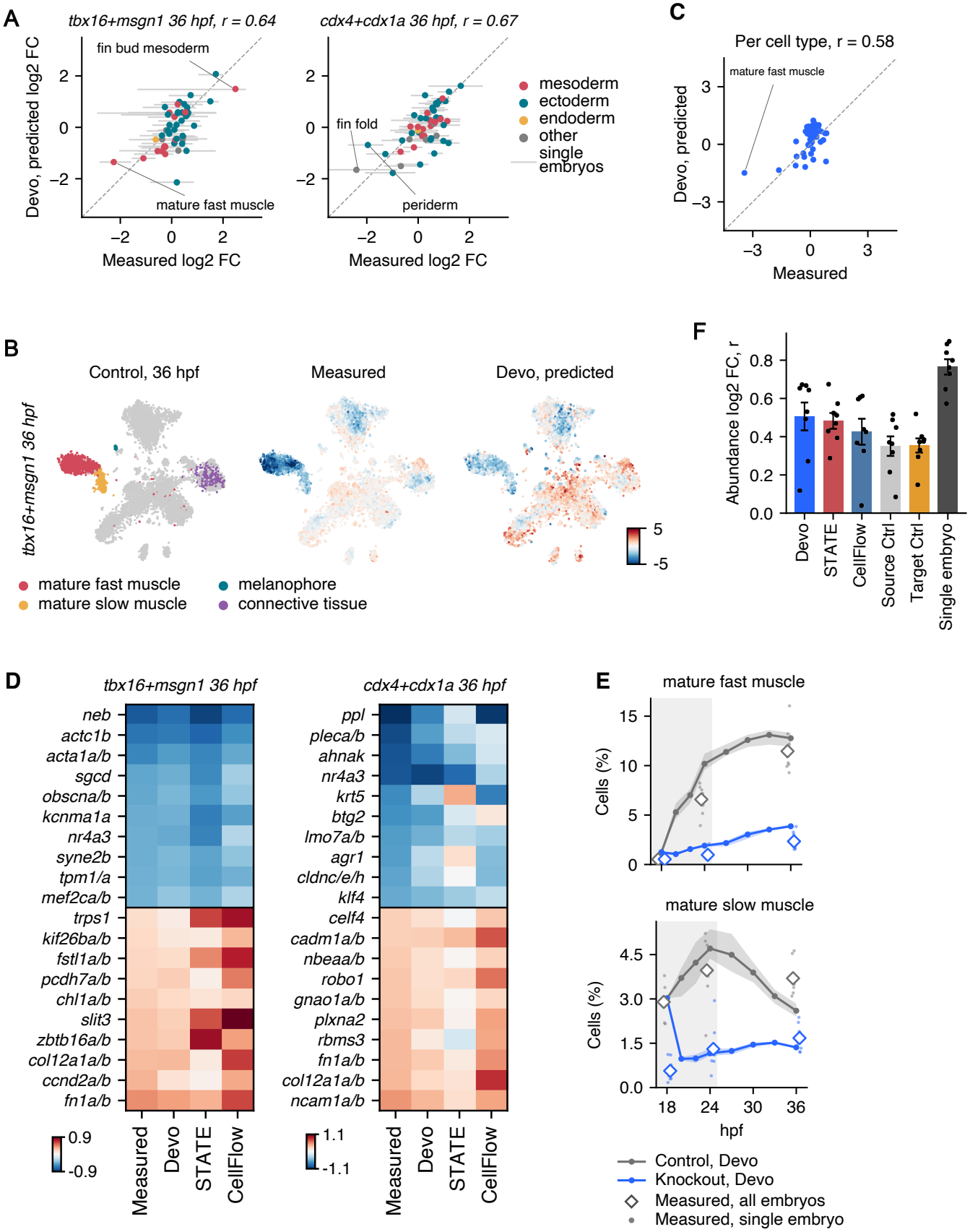
Predicted changes in cell-type abundance and gene expression at later stages, related to Figure 4. **(A)** Devo-predicted against measured log_2_ fold change in cell-type abundance relative to control embryos, for two knockouts at 36 hpf. Each dot is one cell type (*n* = 48 and 49); gray lines show the range over single measured embryos. **(B)** t-SNE of control cells at 36 hpf (*n* = 8,000), colored by the four cell types most depleted in the *tbx16* +*msgn1* knockout (left) and by the depletion score from measured (center) or Devo-predicted (right) knockout cells, as in Figure 4G. **(C)** Mean depletion score of each cell type in (B), predicted against measured (*n* = 48 cell types). **(D)** Change in expression relative to control embryos for the ten most decreased and the ten most increased of the 50 DEGs of each knockout at 36 hpf. **(E)** Fraction of mature fast muscle (top) and mature slow muscle (bottom) cells from 18 to 36 hpf in control and *tbx16* +*msgn1* knockout embryos, predicted by Devo from 18-hpf control cells, as in Figure 4I. Lines show the mean over three training seeds and bands the range (*n* = 8 embryos per condition and stage). Shading marks the stages at which the knockout was present in training. **(F)** Pearson correlation between predicted and measured log_2_ fold changes as in (A), for the eight held-out later-stage combinations. Bars show the mean and error bars the s.e.m.; each dot is one combination. Single embryo, mean correlation between single measured embryos and all embryos. Results of Devo, STATE and CellFlow in (A), (D) and (F) are means over three training seeds.

**Figure S13.**
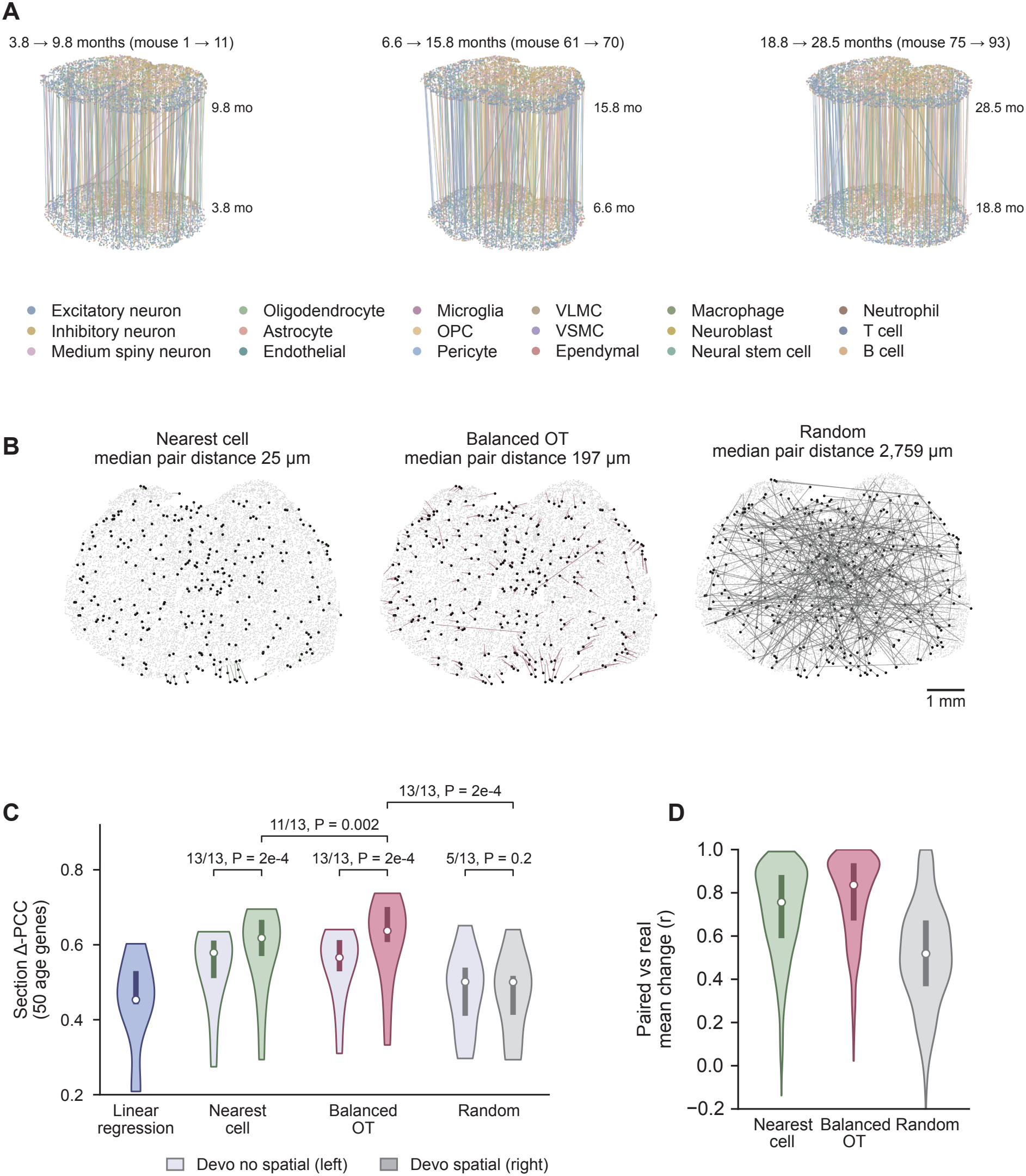
Pairing of cells between consecutive sections of the aging atlas, related to Figure 5. **(A)** Source (bottom) and target (top) sections of three training transitions, with 300 optimal-transport pairs drawn as lines (6,000 cells shown per section). **(B)** Pairs of 300 astrocytes between the sections at 6.6 and 15.8 months under three pairing rules, drawn on the target section. Dots mark the registered position of the source cell. **(C)** Section Δ-PCC over the 50 age genes for Devo trained on the pairs of each rule (*n* = 13 rollouts). The lower brackets give the number of rollouts in which Devo spatial is more accurate than Devo no spatial, and the upper brackets the number in which balanced OT is more accurate than the other rule. **(D)** Pearson correlation over genes between the mean change of the paired cells and the real mean change, for each training transition × cell type × region group (*n* = 794 groups per pairing rule). In (C) and (D), white dots show the median and bars the interquartile range. *P* values are from two-sided Wilcoxon signed-rank tests.

**Figure S14.**
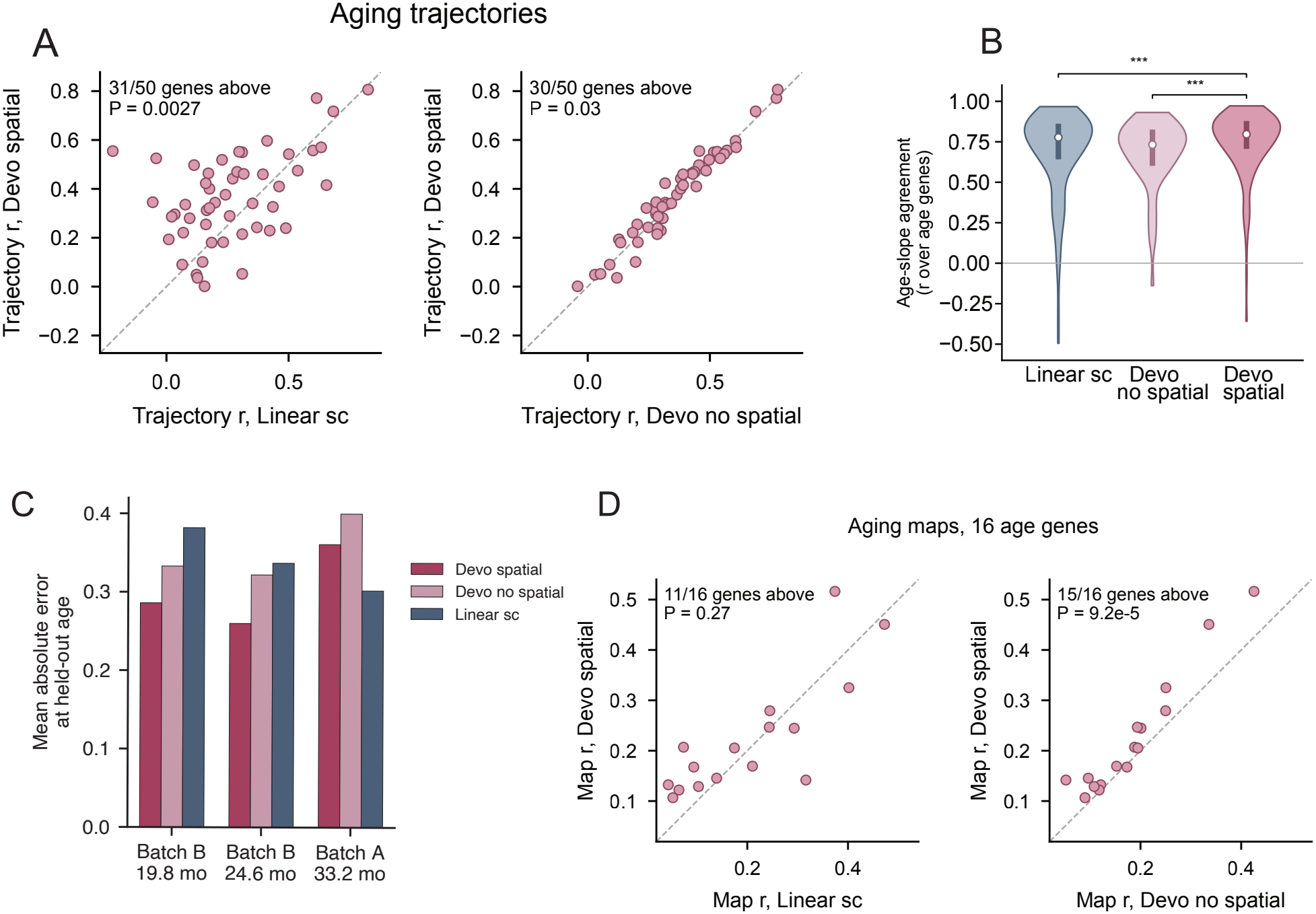
Age trajectories and spatial maps of single genes in predicted aging, related to Figure 5. **(A)** Along-trajectory correlation of each age gene for Devo spatial against Linear sc (left) and Devo no spatial (right) in the two long rollouts. Each dot is one age gene (*n* = 50), averaged over cell type × region groups and over the two rollouts. **(B)** Pearson correlation over the 50 age genes between the predicted and the real slope of expression against age. Each value is one cell type × region group (*n* = 126). White dots show the median and bars the interquartile range; two-sided Wilcoxon signed-rank tests; *** *P* < 0.001. **(C)** Mean absolute error between the predicted and the real group means of the 50 age genes at the three held-out ages of the long rollouts (*n* = 63 cell type × region groups per age). **(D)** Correlation between predicted and real spatial maps, as in Figure 5F, for each mapped age gene (*n* = 16), averaged over the steps of a rollout. In (A) and (D), insets give the number of genes above the diagonal and the *P* value of a two-sided Wilcoxon signed-rank test over genes.

**Figure S15.**
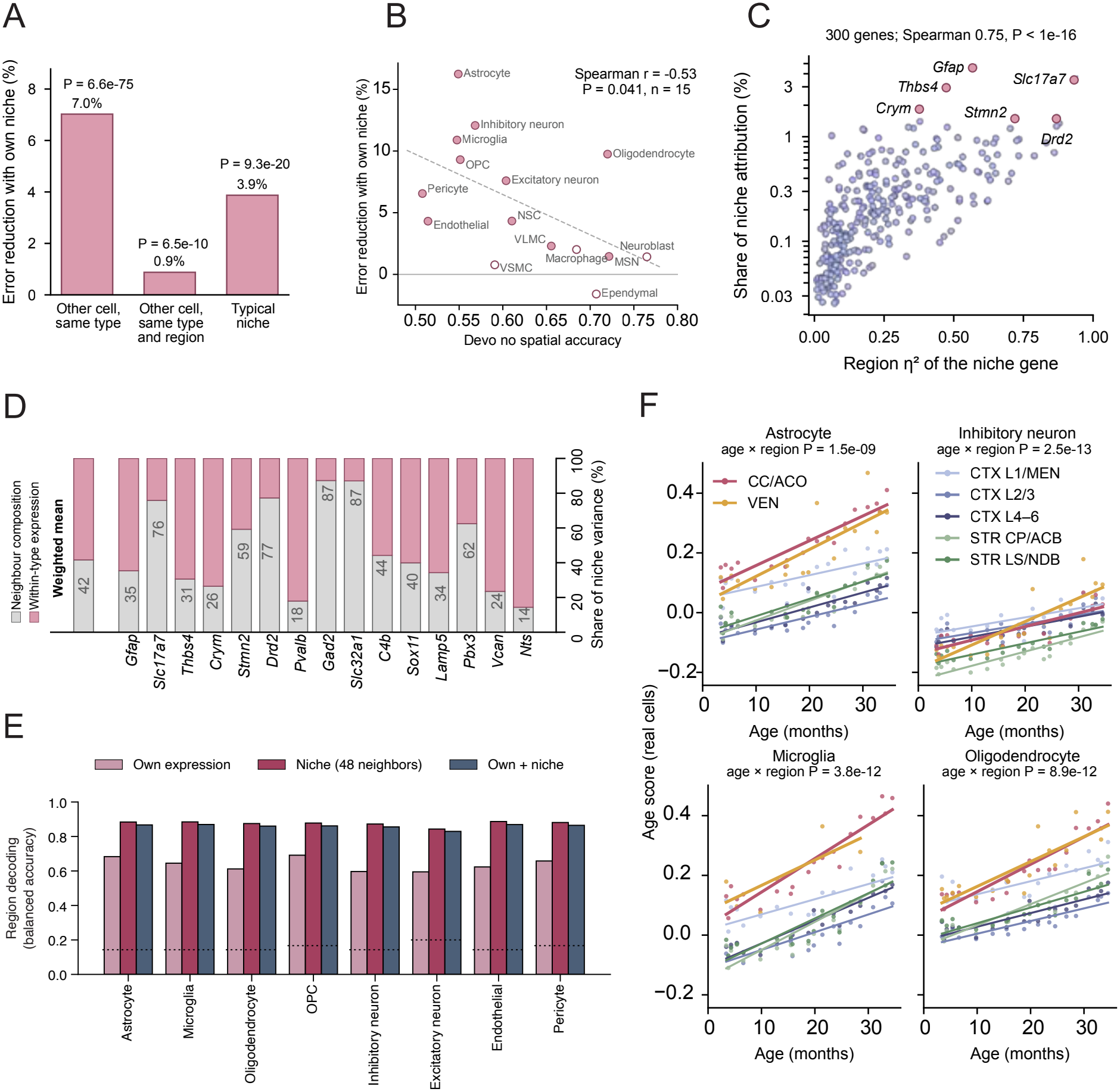
Use of the microenvironment by Devo spatial and regional rates of aging, related to Figure 5. **(A)** Error reduction with the cell’s own microenvironment, as in Figure 5H, over all sampled cells (*n* = 8,318). *P* values are from one-sided Wilcoxon signed-rank tests over cells. Typical niche, the mean microenvironment of the cell type. **(B)** Error reduction of each cell type (own microenvironment against that of another cell of the same type) against the accuracy of Devo no spatial for that cell type, which is the section Δ-PCC over the 50 age genes averaged over the groups of the cell type (*n* = 15 cell types). Open circles, *q* ≥ 0.05 in Figure 5H. **(C)** Share of the total attribution of each gene of the microenvironment against the fraction of the variance of its level in the microenvironment that is explained by brain region (*η*^2^). Each dot is one gene (*n* = 300). **(D)** Share of the variance of the level of each gene in the microenvironment that is due to the cell-type composition of the neighbors and to expression within cell types, for the 15 genes with the largest attribution. Weighted mean, the mean over all 300 genes weighted by the attribution share of each gene. **(E)** Balanced accuracy with which the brain region of a cell is decoded from its own expression, from the mean expression of its 48 nearest neighbors, or from both, for each cell type. Decoding used multinomial logistic regression with five-fold cross-validation grouped by mouse. Dotted lines mark chance, one over the number of regions decoded for the cell type. **(F)** Age score of real cells against age for four cell types. Each dot is one mouse × region (*n* = 20 mice), and lines are LOESS fits. *P* values are from *F*-tests of the age × region interaction.

**Figure S16.**
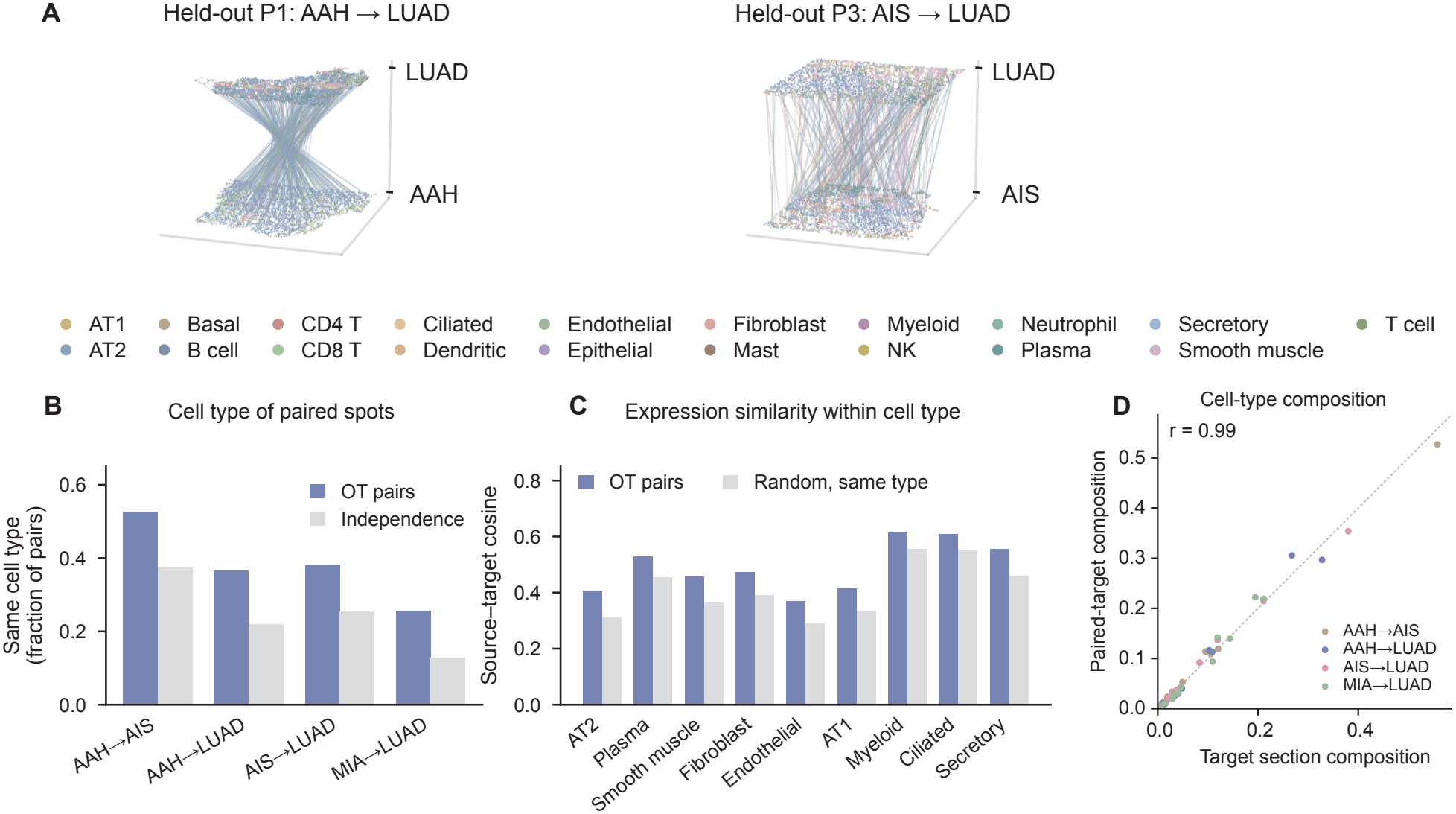
Optimal-transport pairs between precursor and LUAD lesions, related to Figure 6. **(A)** Precursor (bottom) and LUAD (top) sections of the two held-out patients, with sampled pairs drawn as lines colored by the cell type of the source spot. **(B)** Fraction of pairs in which the source and the target spot have the same cell type, against the fraction expected if the two labels were independent (*n* = 15,943, 62,738, 93,107 and 32,000 pairs, from left to right). **(C)** Mean cosine similarity between the expression of paired source and target spots of the same cell type, against random pairs of that cell type (up to 3,000 pairs per cell type). **(D)** Cell-type fractions among the paired target spots against those of the whole target sections. Each dot is one cell type in one transition.

**Figure S17.**
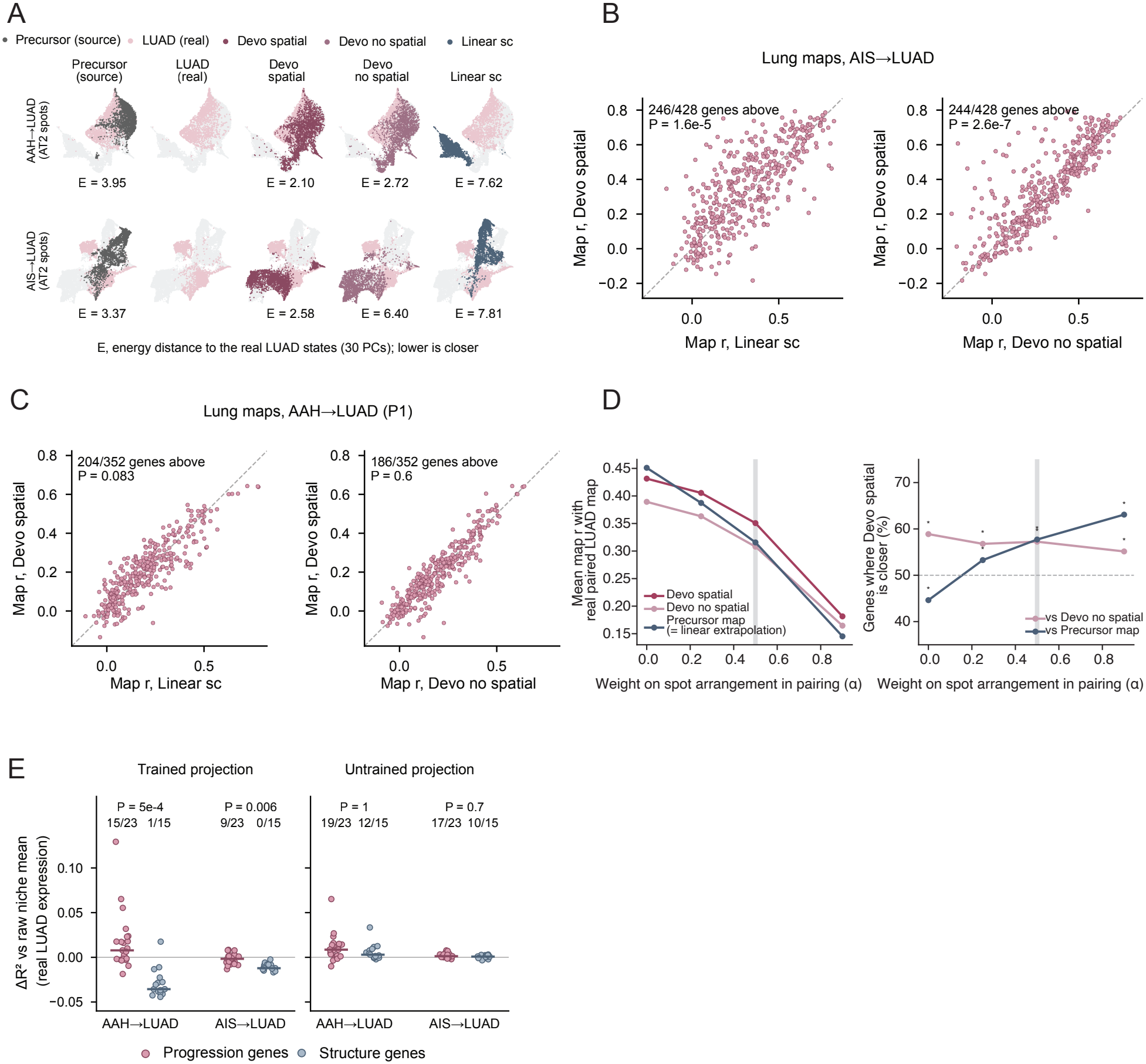
Cell states, spatial patterns and the learned embedding of the microenvironment in predicted LUAD, related to Figure 6. **(A)** States of the AT2 spots of the two held-out patients: precursor, real paired LUAD and the prediction of each method, shown on a UMAP of these states (*n* = 5,860 and 3,146 AT2 spots). **(B and C)** Correlation between predicted and real LUAD maps for each DEG, for Devo spatial against Linear sc (left) and Devo no spatial (right), in the held-out AIS patient (B, *n* = 428 genes) and AAH patient (C, *n* = 352 genes). Insets give the number of genes above the diagonal and the *P* value of a two-sided Wilcoxon signed-rank test over genes. **(D)** Effect of the weight *α* on spot position in the optimal-transport pairing. Left, mean correlation between predicted and real paired LUAD maps over DEGs. Right, share of DEGs for which the map of Devo spatial is closer to the real map. The same predictions were scored against LUAD spots paired again at each *α*, without retraining; the gray band marks the weight used for training (*n* = 428 DEGs, held-out AIS patient). * *P* < 0.05, two-sided Wilcoxon signed-rank test over genes. **(E)** Δ*R*^2^ of the learned embedding against the raw mean of the neighboring spots, computed as in Figure 6F but for the real LUAD expression of the paired spot, for progression genes (*n* = 23) and structural genes (*n* = 15) in each held-out patient, with the trained network (left) and the same network with random weights (right). Lines show the median. Fractions give the genes with Δ*R*^2^ > 0; *P* values are from Fisher’s exact tests between the two gene sets.

